# A Compact Surface Proteomic Code for Neuronal Identity and Retinal Connectivity

**DOI:** 10.64898/2026.12.08.772311

**Authors:** Martina Cavallini, Eleonora Quiroli, Sophie Skarlatou, Tomas Masson, Menglin Li, Jihui Sha, Peter Koppensteiner, Juanzi Gao, Diana Ibrahim, Nathan Chu, Divyansh Gupta, Hannah Sapinoso, Sophia Ibargüen, S. Andrew Shuster, Jiefu Li, Liqun Luo, James Wohlschlegel, Maximilian Joesch, Yi-Rong Peng

## Abstract

Cell-surface proteins (CSPs) specify synaptic partnerships among hundreds of neuronal types^1,2^, yet a systematic mapping of these CSPs across an entire neuronal network remains lacking. Thus, it remains unknown how molecular diversity is partitioned across cell types to ensure the fidelity of synaptic targeting. Using cell type-specific surface proteomics, we profiled the membrane landscape of the retinal inner plexiform layer and identified 1,172 CSPs. Integrating this surface atlas with transcriptomic datasets, we show that CSP features are sufficient to resolve the full taxonomy of interneurons and retinal ganglion cells (RGCs) and uncover compact CSP combinations that define neuronal identity and synaptic laminar organization. Large-scale, unbiased calcium imaging across thousands of RGCs then linked this molecular framework to circuit function and identified IgLON5 as an essential regulator of direction-selective computation. These results establish a scalable framework for connecting surface composition with neuronal identity and synaptic function, providing a foundation for molecular connectomics in the nervous system.

## Introduction

The functional integrity of the central nervous system emerges from the staggering precision of its wiring. Recent advances in large-scale profiling, – including single-cell RNA-sequencing (scRNA-seq), spatial transcriptomics, and high-throughput connectivity mapping – have generated increasingly complete catalogs of neuronal types and their wiring patterns^3–6^. Yet a central challenge remains: understanding how these descriptive atlases are translated into the molecular rules that specify circuit assembly. This “molecular connectomics gap” arises from the lack of a joint modality capable of reconciling the diverse datasets that define cell-type identity, connectivity, or function in isolation. Specifically, the cell surface protein (CSP) repertoires through which neurons recognize partners, organize synapses, and acquire circuit-specific functions remain inaccessible at circuit scale^7–9^. Although several CSP families, including cadherins, immunoglobulin superfamily (IgSF) members, and leucine-rich repeat proteins, have been implicated in synaptic specificity^1,10^, their full repertoire and combinatorial deployment across neuronal populations remains poorly understood. Consequently, the molecular logic that converts cell identity into precise connectivity has remained elusive.

The gap persists in part because the functional surface proteome of a neuron cannot be inferred directly from its transcriptome alone. CSP composition is shaped not only by gene expression but also by trafficking, turnover, post-translational regulation, and local synaptic context^11–14^. Transcriptomic profiling, therefore, fails to reliably capture the molecular landscape governing neuronal recognition and connectivity. Addressing this requires an integrative framework that links surface molecular composition, cell-type identity, circuit architecture, and physiological function within a single system. The vertebrate retina provides an exceptional model for this effort; its highly ordered laminar organization compresses cellular diversity, synaptic specificity, and circuit computation into a compact, accessible structure^15–18^. Within the inner plexiform layer (IPL), diverse bipolar cell (BC), amacrine cell (AC), and retinal ganglion cell (RGC) types arborize in discrete sublaminae, forming selective synaptic partnerships that implement parallel feature detection pathways^19–21^. While scRNA-seq has generated near-complete retinal taxonomies that correspond to anatomical and functional diversity^22–24^, the surface-molecular logic organizing this connectivity remains unresolved. Furthermore, functional analyses of CSPs have traditionally relied on coarse anatomical phenotypes^25,26^, leaving the population-level circuit consequences of molecular perturbations unknown.

Here we establish a multimodal framework that integrates surface proteomics, transcriptomics, and population-scale functional imaging to decode the molecular logic of retinal circuitry. Using *in situ* cell-surface proteome extraction by extracellular labeling (iPEEL)^27,28^, we mapped the membrane landscapes of five retinal cell types with distinct stratification patterns in the mouse IPL. This approach captures the CSPs of targeted cell types and their proximal synaptic partners, generating molecular fingerprints of cell-type specific synaptic neighborhoods across IPL sublaminae. We identified 1,172 CSPs that define the surface architecture of the inner retina. Integrating this surface atlas with scRNA-seq data reveals that CSP features alone are sufficient to resolve more than 120 transcriptomically defined BC, AC, and RGC types and uncovers a combinatorial CSP grammar that uniquely specifies cell-type identity and dictates synaptic laminar organization. Strikingly, only 150 core CSPs were sufficient to achieve high-resolution cell-type classification, suggesting that the diversity of the retinal connectome may be governed by a streamlined and largely nonredundant molecular code. Coupling this molecular framework to large-scale, unbiased calcium imaging further allowed us to define the CSP interaction architecture in the direction-selective (DS) circuit and identify IgLON5 – an IgSF CSP implicated in human autoimmune neurodegeneration^29,30^ – as a regulator of DS computation. Collectively, our work provides a molecular atlas of the CSP codes that organize retinal circuits and establishes a scalable framework for elucidating the molecular connectomics of the nervous system.

## Results

### Surface Labeling of Multiple Retinal Cell Types via iPEEL

The inner plexiform layer (IPL) is a densely stratified synaptic neuropil in which neurites from hundreds of retinal cell types arborize within discrete sublaminae and form specific synaptic connections (Fig. 1a)^31–33^. Defining the molecular logic of this organization requires systematic profiling of the CSPs that mediate these lamina-specific interactions. We utilized iPEEL, a cell-type–specific cell-surface proteomics approach, which enables targeted labeling of surface proteins in live native tissue^27,28^. In this approach, an extracellularly-facing, membrane-bound horseradish peroxidase (HRP) is expressed on the surface of specific retinal neurons by crossing a Cre-dependent iPEEL reporter line with cell-type–specific *Cre* strains (Fig. 1a, b). This strategy labels surface proteins on targeted neuronal types and also likely biotinylates CSPs on adjacent synaptic partners, generating a molecular fingerprint of the local synaptic neighborhood. Biotinylated CSPs are subsequently enriched for quantitative mass spectrometry analysis (Fig. 1c).

**Fig. 1:**
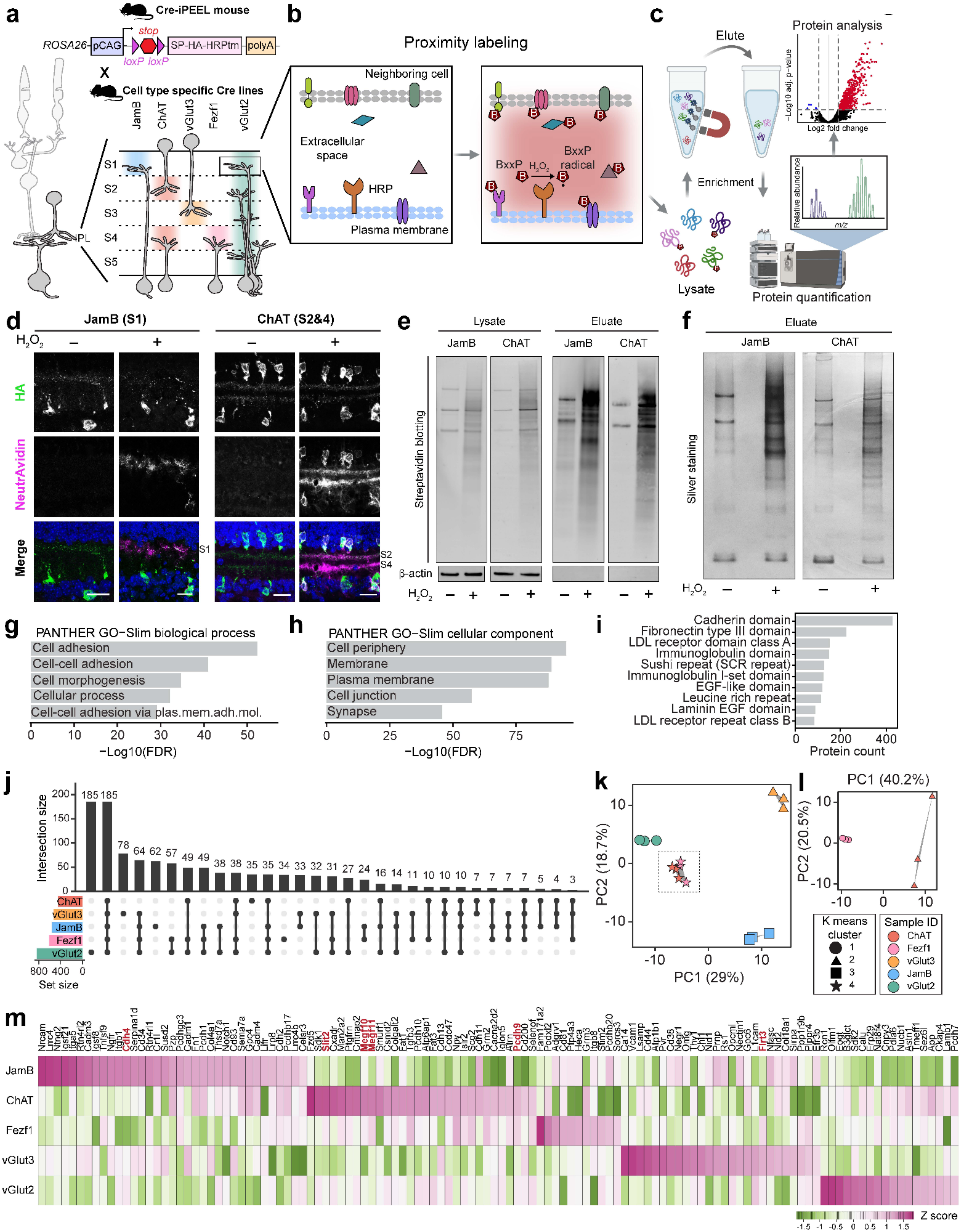
Cell type-specific surface proteomic profiling across the IPL. **a-c,** Schematic of iPEEL. Cre-iPEEL mice were crossed with five Cre lines, each targeting a retinal cell type with distinct dendritic stratification within the IPL. Left, retinal circuitry; right, the five IPL sublaminae (**a**). Membrane-bound HRP catalyzes the biotinylation of proximal surface proteins upon addition of BxxP and H_2_O_2_ (**b**). Biotinylated proteins are enriched and analyzed by quantitative mass spectrometry (**c**). **d,** HA (green) and NeutrAvidin (magenta) staining in JamB-Cre and ChAT-Cre lines crossed with the Cre-iPEEL mice, verifying cell type-specific expression of HA-tagged HRP and robust surface biotinylation, particularly in the dendrites of targeted cells, only after H_2_O_2_ treatment (H_2_O_2_ +). Scale bar, 20 μm. **e,** Streptavidin blots of whole-retina lysates and post-enrichment bead eluates from JamB and ChAT samples. β-actin immunoblotting showed depletion from eluates. **f,** Silver staining of post-enrichment bead eluates. **g, h,** GO enrichment analysis of 1,172 IPL-CSPs for biological process (**g**) and cellular component (**h**). **i,** HMMER domain enrichment analysis of 1,172 IPL-CSPs. **j,** UpSet plot of 1,172 IPL-CSPs across Cre lines. Colored bars (bottom left) indicate the total number of proteins identified for each Cre line. **k,** PCA of 1,172 IPL-CSP showing clustering of samples by Cre line. Dashed box, ChAT and Fezf1 samples, which both sample ON SAC (S4) proteomes, cluster together. **l,** PCA restricted to ChAT and Fezf1 samples, showing clear separation of the two lines. **m,** Heatmap of the top 50 IPL-CSPs for each Cre line (120 unique proteins in total). Proteins marked in red are supported by previous literature.

To ensure that our proteomic signatures specifically represented the IPL, we chose *Cre* lines targeting amacrine cells (ACs) or retinal ganglion cells (RGCs) while excluding bipolar cell (BC) types to avoid confounding signals from the outer plexiform layer (OPL). We carefully selected four *Cre* lines labeling specific cell types whose dendritic arbors collectively tile the IPL: JamB-Cre (S1), ChAT-Cre (S2 and S4), vGlut3-Cre (S3), and Fezf1-Cre (S4)^34–36^. Additionally, we included the vGlut2-Cre line^37,38^, which labels the majority of RGCs with arbors spanning the entire IPL (S1-S5), providing a global CSP profile and a reference to isolate proteins specific to the S5 lamina (Fig. 1a). Notably, the neuronal types selected for this study exhibit expansive dendritic fields^34,39–41^; we estimated that the ratio of dendritic to somatic surface area exceeds 10:1, ensuring that the resulting CSP profiles are predominantly derived from the dendritic processes stratified within the IPL (Extended Data Table 1). These cell types thus act as scaffolds to access and bait CSPs across distinct laminae of the IPL.

We next verified the specificity and efficacy of iPEEL in labeling surface proteins across these five cell types. First, anti-HA staining confirmed the expected expression of HRP in each cell type (Fig. 1d and Extended Data Fig. 1a). Upon inducing biotinylation with hydrogen peroxide (H_2_O_2_), we detected biotinylated proteins (NeutrAvidin-positive) in each targeted cell type (Fig. 1d and Extended Data Fig. 1a: H_2_O_2_ + condition). Notably, NeutrAvidin signals were stronger than HA signals at the dendrites for most labeled cell types, demonstrating robust biotinylation within the IPL sublaminae innervated by these cell types (Fig. 1d and Extended Data Fig. 1a). No significant cell death was observed, confirming that the labeling procedure was conducted under physiological conditions (Extended Data Fig. 2). Second, we enriched biotinylated proteins using streptavidin beads for biochemical characterization (Extended Data Fig. 1b). Streptavidin pull-down was highly efficient, with negligible biotinylated protein remaining in the flow-through (Extended Data Fig. 1c-g). We did not detect the cytosolic protein β-actin in the eluate, verifying labeling was restricted to the membrane fraction (Fig. 1e and Extended Data Fig. 1h-l). Additionally, b <u>B</u>oth streptavidin blotting and silver staining of the eluates showed a broad range of biotinylated proteins detected in the experimental groups (H_2_O_2_ +) compared to the sparse endogenous biotinylation detected in non-labeled controls (H_2_O_2_ -) (Fig. 1e, f and Extended Data Fig. 1c-g, m). These endogenously biotinylated proteins were subsequently filtered out during proteomic analysis. Altogether, these results validate the specificity and efficacy of iPEEL for surface profiling of multiple retinal cell types.

### Mapping the Surface Proteome of the Inner Retinal Circuit

We sought to profile the surface proteome during the peak of synaptogenesis (primarily at P6, see Methods), a developmental window characterized by highly active synaptic recognition ^42,43^. To generate high-quality quantitative mass spectrometry (MS) data, we collected three experimental (H_2_O_2_ +) and two control (H_2_O_2_ -) replicates for each *Cre* line crossed with the Cre-iPEEL mouse, pooling 15 retinas from at least 8 mice per replicate (Extended Data Fig. 1n). To control for background biotinylation, we included two replicates from Cre-iPEEL mice without a *Cre* cross; these common controls showed no HRP expression and therefore no HRP-induced biotinylation after H_2_O_2_ treatment (Extended Data Fig. 1n). Streptavidin-enriched eluates from these 27 samples were analyzed by liquid chromatography-tandem mass spectrometry (LC-MS/MS) (Fig. 1c and Extended Data Fig. 1n). Data-independent acquisition with label-free quantification showed high consistency across samples and among replicates within each *Cre* line (Extended Data Fig. 3a-c)^44,45^. Principal component analysis (PCA) separated controls from experimental groups for each *Cre* line (Extended Data Fig. 3d). We detected significant protein enrichment in each experimental group compared to its respective *Cre*-specific or common controls. Notably, the top 30 enriched proteins for each line were predominantly membrane-associated proteins, confirming the high fidelity of our surface-labeling approach (Extended Data Fig. 4a, b).

To curate a comprehensive atlas of CSPs enriched across the IPL sublaminae, we utilized the “Peeling” algorithm to identify proteins enriched in experimental samples versus controls^46^. As an indication of labeling specificity, the proteins retained by this initial filter were predominantly cell adhesion molecules or membrane proteins in each *Cre* line (Extended Data Fig. 4c). Combining these cell-type–specific datasets and filtering for endogenously biotinylated proteins, false-positive contaminants, and duplicates, we obtained a final set of 1,172 unique CSPs that we refer to as the IPL-CSPs (Extended Data Fig. 4d,e and Supplementary Table 2). Gene ontology (GO) enrichment analysis confirmed that IPL-CSPs are primarily involved in cell adhesion and morphogenesis, with subcellular localization restricted to the cell periphery and plasma membrane (Fig. 1g, h)^47,48^. Protein domain analysis further revealed that the majority of IPL-CSPs belong to the cadherin, fibronectin, IgSF, and leucine rich repeat families, consistent with their established roles in neuronal recognition and circuit assembly (Fig. 1i)^1,7^.

We next investigated the degree of cell-type and laminar specificity within this surface proteome. We found that approximately 30% of the identified CSPs were specifically sourced from a single *Cre* line, while the majority were shared across two or more lines, suggesting a common molecular repertoire utilized across different IPL sublaminae (Fig. 1j). Despite this overlap, PCA restricted to the IPL-CSPs achieved a clear separation of each *Cre* line based on their distinct stratification patterns (Fig. 1k and Extended Data Fig. 4f). Notably, ChAT-Cre and Fezf1-Cre samples, – which share overlapping IPL laminae, – clustered closely together, indicating a high proportion of shared cell-surface proteins relative to other lines (Fig. 1k). Interestingly, a PCA focusing on these two lines revealed a clear separation between ChAT-Cre and Fezf1-Cre (Fig. 1l), demonstrating that their CSP profiles are non-identifical and validating the spatial sensitivity of the surface proteome. By ranking CSP abundance within each *Cre* line, we identified signature proteins specifically enriched within individual *Cre* lines, many of which correspond to genes previously validated in these cell types or sublaminae (Fig. 1m)^26,49–52^. Collectively, the IPL-CSPs provide a spatially resolved surface-proteomic atlas of the IPL sublaminae and nominate candidate molecules for connectivity that await functional testing.

### Resolving Cell-Type Identity Through the IPL Surfaceome

Neuronal identity is fundamentally defined by synaptic connectivity; yet the extent to which neuronal heterogeneity can be elucidated by CSP usage remains unknown. Each retinal cell type not only targets specific IPL sublaminae but also forms selective connections that distinguish it from closely related types with overlapping stratification. For example, while bipolar cell types BC3A and BC3B both stratify within sublamina S2, only BC3A forms synaptic contacts with OFF starburst amacrine cells (SACs)^53^. We therefore hypothesized that, if our IPL-CSP atlas captures the molecular determinants of these connection choices, then each cell type should exhibit a distinct combinatorial CSP code sufficient to resolve its identity. To test this idea, we integrated our surface proteomic atlas with published scRNA-seq datasets (Fig. 2a) ^54–56^ (see Extended Data Table 2 for dataset sources), reasoning that intersecting the full transcriptome with our IPL-CSP list would enrich the subset of proteins most directly utilized by individual cells. We then used these restricted features for cell-type clustering to distinguish among three possible outcomes: (1) The CSP-filtered dataset fails to distinguish cell types, suggesting CSPs have little power in defining identity; (2) The dataset distinguishes only broad groups of cell types with shared laminar stratification, indicating the protein atlas primarily reflects laminar position, or (3) The filtered dataset resolves all cell types, including those with overlapping stratification, confirming that it captures the essential molecular features of synaptic specificity (Extended Data Fig. 5a).

**Fig. 2:**
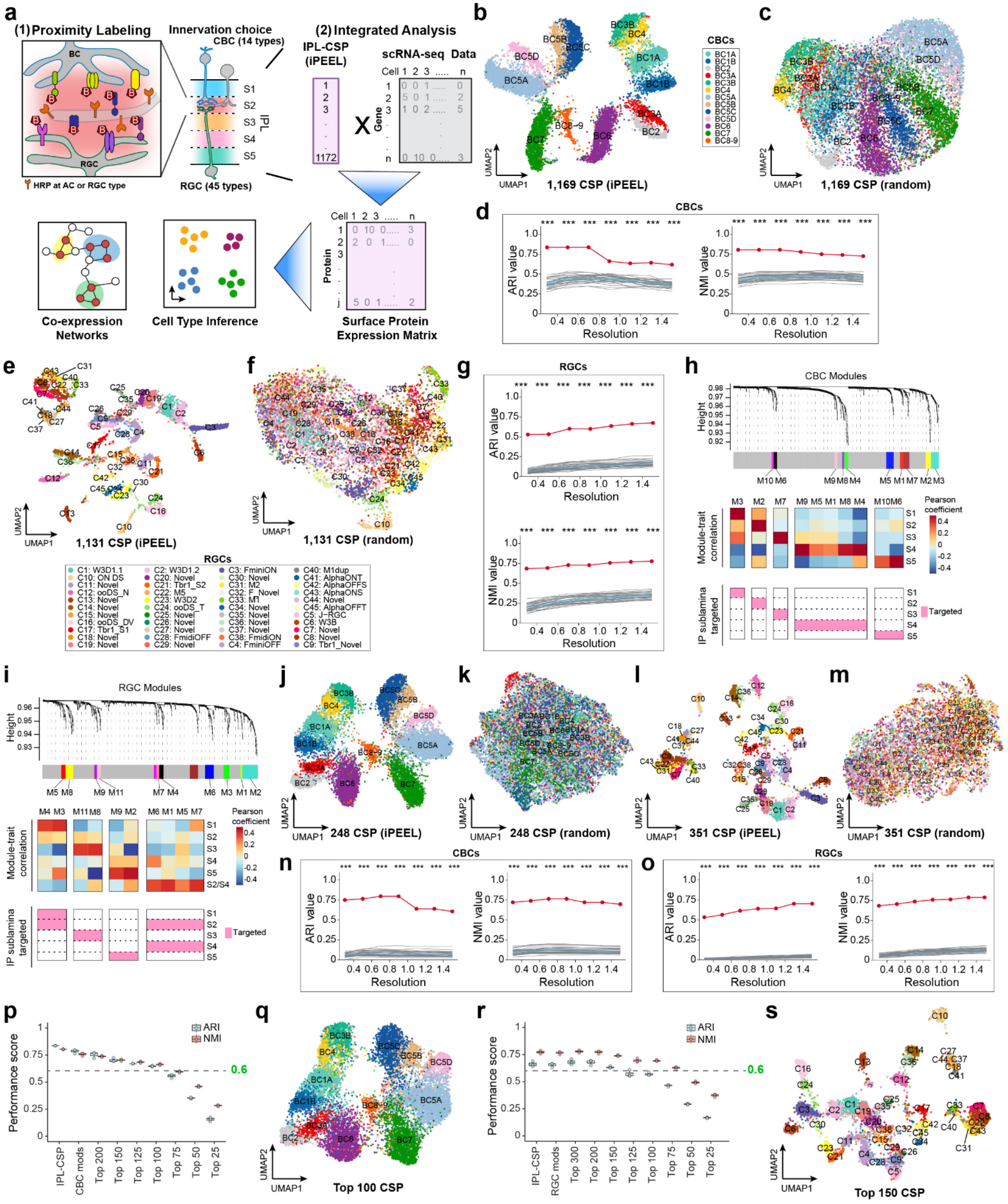
Integrating surface proteomics and transcriptomics to define cell identity and identify connectivity gene modules. **a,** Schematic of the integrated analysis. (1) Retinal cells form precise synaptic connections within each IPL sublaminae (right). Tight co-fasciculation between pre- and postsynaptic processes (left) enables biotinylation of surface proteins from target cells and their adjacent synaptic partners. (2) Workflow for integrating scRNA-seq with the IPL-CSP atlas for cell-type clustering and gene co-expression network analysis. **b, c,** Uniform Manifold Approximation Projection (UMAP) showing complete separation of CBC types using 1,169 IPL-CSPs (**b**), while an equal number of random CSPs fails to do so (**c**). **d,** Clustering performance of CSP gene sets, measured by ARI and NMI (0, no similarity; 1, exact match). The IPL-CSP gene set (red) significantly outperforms 30 random sets (gray); mean 95% confidence interval (CI) highlighted in blue; one-sample t-test with Benjamini-Hochberg correction, *** *P*adj < 0.001. **e, f,** UMAP showing clear separation of RGC types using 1,131 IPL-CSPs (**e**), compared to an equal number of random CSPs (**f**). **g,** Clustering performance using the IPL-CSP gene set significantly outperforms 30 random sets (gray); mean 95% CI (blue); one-sample t-test with Benjamini-Hochberg correction, *** *P*adj < 0.001. **h, i,** Co-expression analysis of IPL-CSP genes identified gene modules associated with specific laminar targeting in the IPL for CBCs (**h**) and RGCs (**i**). Top, dendrogram of enriched modules (colored bars); middle, heatmap showing correlation between module gene expression and IPL sublaminae; bottom, summary of top modules for each IPL sublamina. **j-m,** Cell-type clustering using module gene sets (**j**: CBCs, 248 genes; **l**: RGCs, 351 genes) resolves cell-type identities (**j, l**), while equal numbers of random CSP genes fail to achieve comparable resolution (**k**, CBC; and **m**, RGCs). **n, o,** Clustering performance comparisons for CBCs (**n**) and RGCs (**o**), as in (**d**) and (**g**). One-sample t-test with Benjamini-Hochberg correction, *** *P*adj < 0.001. **p,** Box plot showing clustering performance using reduced IPL-CSP module genes for CBC types. Resolutions 0.3, 0.5, 0.7, 0.9, 1.1, 1.3, 1.5 were tested; the best three scores are plotted. ARI or NMI values fall below 0.6 (dashed line) when fewer than 100 module genes are used. **q,** UMAP of CBCs clustered using the top 100 CBC module genes. **r,** Box plot showing clustering performance using reduced IPL-CSP module genes for RGC types. Resolutions 0.3, 0.5, 0.7, 0.9, 1.1, 1.3, 1.5 were tested; the best three scores are plotted. ARI or NMI values are lower than 0.6 (dashed line) when fewer than 150 module genes are used. **s,** UMAP of RGCs clustered using the top 150 RGC module genes.

We first applied this approach to cone bipolar cells (CBCs), which comprise 14 transcriptomically distinct types with stereotyped stratification within the IPL and selective connectivity with specific RGC partners (Extended Data Fig. 5b)^54,57,58^. We identified transcripts for 1,169 out of the 1,172 IPL-CSPs in the CBC scRNA-seq dataset. Remarkably, this CSP-restricted feature set alone was sufficient to resolve all 14 CBC types into discrete, high-resolution clusters (Fig. 2b). Notably, it also distinguished types that target the same sublaminae, such as BC3A and BC3B. In contrast, a random set of 1,169 CSPs failed to clearly resolve all CBC types (Fig. 2c). Clustering performance, evaluated by Adjusted Rand Index (ARI) and Normalized Mutual Information (NMI), was also significantly reduced across 30 sets of 1,169 randomly sampled CSPs (Fig. 2d). Additionally, cluster purity, defined as the proportion of cells in each cluster assigned to the most abundant true cell type label, was substantially lower for random CSP sets than for IPL-CSPs (Extended Data Fig. 5c). These results indicate that the iPEEL-derived atlas captures a specialized functional repertoire rather than a generic surface protein set. Although this classification performance closely approximated that achieved with the 2,000 highly variable genes (HVGs) commonly used in clustering scRNA-seq data (Extended Data Fig. 5a), overlap between the IPL-CSP set and the standard HVGs was minimal (Extended Data Fig. 5d). Moreover, most HVGs do not encode surface proteins (Extended Data Fig. 5e). Together, these results suggest that, while HVGs are useful for statistical separation of cell types, the IPL-CSPs identified here capture biologically meaningful molecular features that define a cell’s identity; a foundation for identifying the molecules that mediate synaptic partner selection.

We next asked whether the IPL surfaceome could resolve the even greater heterogeneity of RGCs, a cell class comprising around 45 transcriptomically defined types (Extended Data Fig. 5f)^38,55,59^. We identified transcripts for 1,131 of the 1,172 IPL-CSPs in the RGC scRNA-seq dataset. Strikingly, using only these 1,131 CSPs as features, we achieved a near-complete recapitulation of the full transcriptomic taxonomy, which significantly outperformed randomly selected CSP controls (Fig. 2e-g and Extended Data Fig. 5g). As in the CBC analysis, the classification performance of this curated CSP set was comparable to that of the top 2,000 HVGs, despite minimal overlap between the two gene sets (Extended Data Fig. 5h, i). Lastly, we assessed whether this approach could also resolve AC diversity (Extended Data Fig. 5j)^56^. Again, the intersected IPL-CSP list was sufficient to cluster all 63 AC types into discrete clusters (Extended Data Fig. 5k-m).

Altogether, these results indicate that neuronal identity is encoded by specific CSP landscapes, and that our surface proteome atlas captures cell type–specific information beyond laminar depth in the IPL, — a prerequisite for using these proteomes as a source of connectivity candidates. That the atlas resolves cell types by clustering indicates that surface signatures carry sufficient information to serve as a starting point for investigating the molecular basis of connectivity.

### Decoding the Minimal Combinatory CSP Codes for Cell-Type Identity

Although our atlas identifies 1,172 CSPs, it remains unclear whether the entire repertoire is required to encode identity or if a more streamlined molecular logic prevails. While a handful of CSPs have been shown to dictate circuit connectivity in a few neuronal types^10,60^, whether a compact code orchestrates the assembly of a complex, multilayer neuropil from hundreds of neuronal types remains unknown. We hypothesized that circuit assembly is governed by a compact code – a subset of highly salient CSP combinations that provide maximal discriminatory power. Because synaptic recognition proteins often function in coordinated modules, we applied high-dimensional Weighted Gene Co-expression Network Analysis (hdWGCNA) to identify groups of co-regulated IPL-CSPs^61^. This approach captures hierarchical relationships among genes co-expressed across cell types, enabling the identification of interconnected molecular programs. We omitted AC types for this analysis as many of their stratification patterns are unknown^56,62^. We identified 10 distinct IPL-CSP modules in the CBC scRNA-seq dataset and 13 in the RGC dataset (Fig. 2h, i). Remarkably, each of the CBC modules were strongly associated with specific CBC types and were enriched in distinct laminar stratification patterns (Fig. 2h and Extended Data Fig. 6a, b). While RGC type associations were more complex due to their greater heterogeneity, 10 of the 13 RGC modules exhibited significant associations with specific cell types and IPL stratification patterns (Fig. 2i and Extended Data Fig. 6c, d). Together, this network-based approach distilled the IPL-CSP atlas to 248 and 351 CSPs that are critical for cell-type identity and stratification in CBCs and RGCs, respectively (Supplementary Table 3, 4).

We next tested the functional sufficiency of these core CSPs by performing dimensionality reduction and clustering using only these prioritized features. Despite a nearly 80% reduction in variables, this streamlined CSP set recovered the established type classifications for both CBCs and RGCs (Fig. 2j-m) and significantly outperformed random-selection controls (Fig. 2n, o). Of note, when clustering CBCs, the performance of random CSP sets dropped sharply when the feature number was reduced from 1,169 to 248, whereas this reduction did not affect clustering performance using the IPL-CSP sets (Fig. 2b–d, j, k, n). This difference highlights that iPEEL captures surface proteins genuinely present at IPL interfaces, which retain type-distinguishing information even after substantial feature reduction. Notably, these core module CSPs shared even less overlap with standard HVGs than the initial atlas (Extended Data Fig. 6e-h). This divergence reinforces that while HVGs provide statistical power for cell-type classification, the surface proteins identified here are drawn from the molecules physically present at these cells’ IPL interfaces, and so carry information about both cell identity and local membrane environment (Extended Data Fig. 7).

Lastly, we sought to determine how much information about cell identity is retained in a minimal set of surface proteins. To this end, we sorted the module CSPs by order of decreasing variance and sequentially pruned this set down to as few as 25 CSPs and evaluated clustering performance against the cell-type labels in the intact dataset (Fig. 2p-s and Extended Data Fig. 8). Strikingly, we observed profound resilience in clustering quality; using an ARI or NMI threshold of 0.6, indicating moderate to high similarity to the original taxonomy, we found that as few as 100 CSPs were sufficient to resolve CBC types, and 150 CSPs were required for the more heterogeneous RGC types (Fig. 2p-s, and Supplementary Table 5). These results suggest that the retinal surfaceome is remarkably non-redundant and highly efficient. A core repertoire of roughly 100 to 150 cell surface proteins is sufficient to resolve CBC and RGC types in our dataset, suggesting that cell type identity is encoded compactly at the cell surface and offering a tractable candidate set for studying vertebrate retinal connectivity.

### The CSP Interactome for the Direction-Selective Circuit

Neural circuit assembly is a multi-step process – spanning axonal guidance, laminar recognition, and synapse formation – that requires the orchestrated action of diverse surface molecules^63,64^. To achieve a systematic understanding of their collective function, we focused on the direction-selective (DS) circuit (Fig. 3a). The DS circuit serves as a premier model for molecular connectomics because of its cellular components [starburst amacrine cells (SACs), cone bipolar cells (CBCs), and direction-selective ganglion cells (DSGCs)] (Fig. 3a) and physiological outputs are precisely defined^65,66^. While specific molecules, such as type II cadherins, are known to mediate localized recognition within this circuit^60,67^, a holistic view of the integrated molecular programs remains missing.

**Fig. 3:**
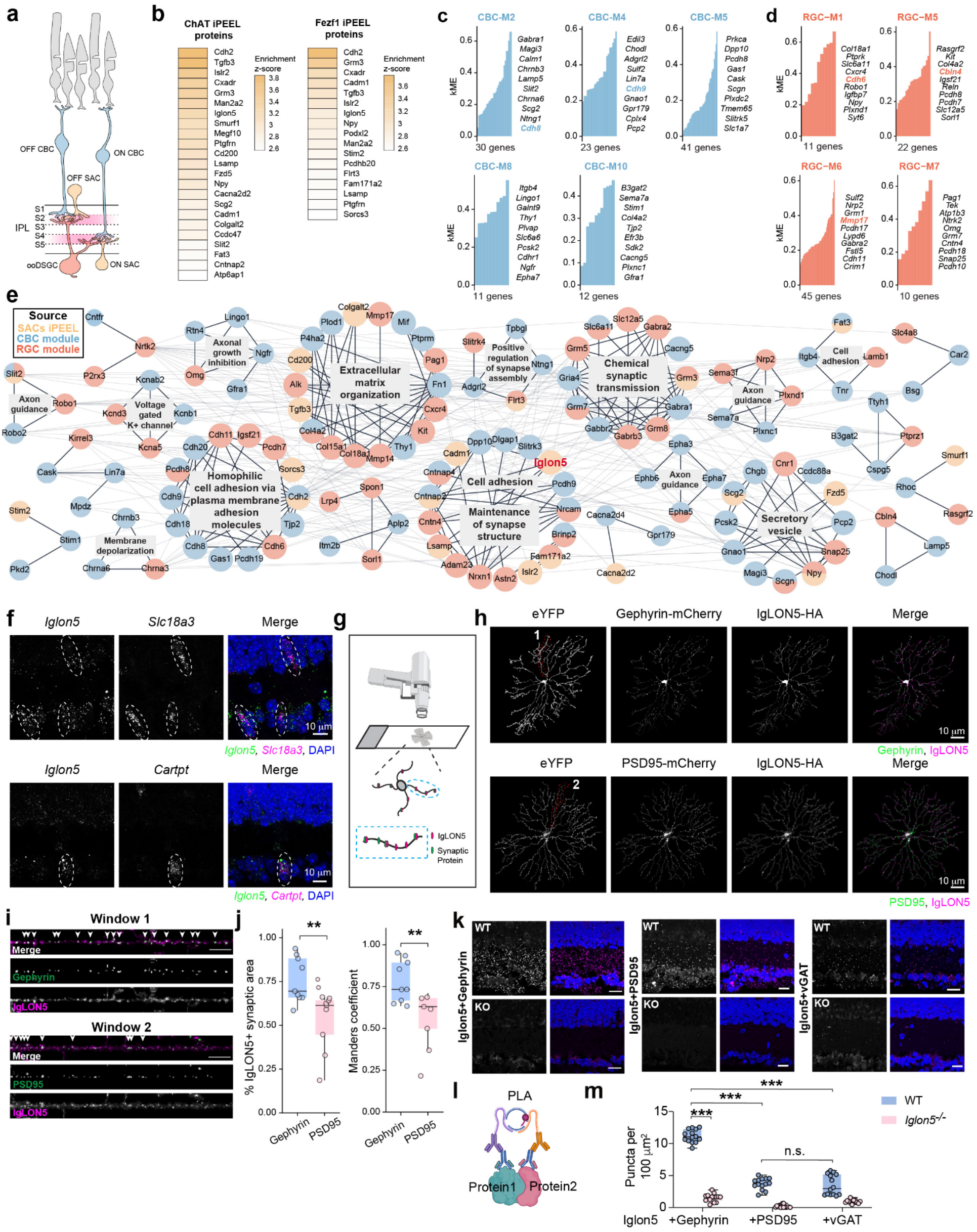
Interactome analysis of CSPs in the DS circuit identifies IgLON5 enrichment at inhibitory synapses. **a,** Schematic of the DS circuit. OFF and ON CBCs, OFF and ON SACs, and ON-OFF DSGCs (ooDSGCs) form synaptic connections in S2 and S4 sublaminae of the IPL. **b,** Heatmaps showing the top enriched surface proteins (z-score > 2.5) in the ChAT (left) and Fezf1 (right) iPEEL samples. **c, d,** kME (eigengene-based connectivity) maps showing CSP sets for CBC (**c**) and RGC **d**, modules selectively enriched in DS circuit cell types. The total number of CSPs in each module is shown at the bottom, and the top 10 CSPs per module are listed, with known CSPs highlighted in bold. **e,** STRINGdb protein interaction map of proteins in (**b to d**) with Markov clustering (MCL, inflation = 2.7). Black lines denote intra-cluster interactions; gray lines denote inter-cluster interactions. Nodes are colored by source; enriched GO or Reactome terms are listed. **f,** RNA *in situ* hybridization confirming expression of *Iglon5* (green) in ON and OFF SACs (*Slc18a3*, magenta, top) and ooDSGCs (*Cartpt*, magenta, bottom). Scale bar, 10 μm. **g,** Schematic of biolistic labeling used to visualize the synaptic localization of IgLON5 in SACs. **h,** Whole-mount view of SACs co-expressing eYFP, IgLON5-HA (magenta), and either Gephyrin-mCherry (green, top) or PSD95-mCherry (green, bottom). Scale bars, 10 μm. **i,** High-magnification images of representative branches from (**h,** red dashed outline). White arrowheads highlighting colocalized puncta of IgLON5 (magenta) with Gephyrin (green, top) or PSD95 (green, bottom). Scale bar, 10 μm. **j,** Quantification of colocalization of IgLON5 with Gephyrin versus PSD95 puncta (n=9 branches across 3 cells). Left, the fraction of Gephyrin puncta area positive for IgLON5 was significantly greater than the fraction of PSD95 puncta area positive for IgLON5; Right, Manders coefficient, defined as the fraction of Gephyrin or PSD fluorescence intensity that colocalized with IgLON5 intensity. Mann-Whitney *U* test; ** *P* <0.01 **k,** Representative images of proximity ligation assay (PLA) between IgLON5 and Gephyrin (left), PSD95 (middle), or vGAT (right) in WT (top) and KO (bottom) retinas. Magenta, PLA puncta; blue, DAPI, Scale bar, 20 μm. **l,** Schematic of PLA used to evaluate protein proximity between IgLON5 and either Gephyrin, PSD95, or vGAT. **m,** Quantification of PLA puncta density, showing significantly more puncta for IgLON5–Gephyrin (left) than for IgLON5–PSD-95 (middle) or IgLON5–vGAT (right) in wild-type retina. Puncta are significantly reduced in *Iglon5*^-/-^ retina, verifying assay specificity. One-way ANOVA with Tukey’s multiple-comparisons test; *** *P* < 0.001; n.s., *P* > 0.05.

We compiled a comprehensive list of 210 unique IPL-CSPs enriched within the DS circuit (Supplementary Table 6) by integrating: (1) top enriched surface proteins from ChAT-Cre and Fezf1-Cre iPEEL samples (proteins with z-score > 2.5 in common control comparisons), capturing the molecular environment of the S2 and S4 laminae (Fig. 3b); and (2) cell-type–specific modules corresponding to SAC-binding partners, including CBC module 2, corresponding to OFF-BC2/3A; CBC modules 4, 5, 8, 10 for ON-BC5A/5D/7 (Fig. 3c); and RGC modules 1, 5, 6, and 7, representing S2/S4-stratifying DSGCs (Fig. 3d). To identify the functional machinery within these IPL-CSPs, we mapped them onto a protein-protein interaction (PPI) network using the STRING database^68^. The resulting interactome revealed extensive connectivity, suggesting that assembly is driven by highly coordinated molecular complexes rather than isolated signals (Fig. 3e). Markov clustering identified several core functional modules with the largest five being Extracellular Matrix Organization, Cell Adhesion/Synaptic Structure Maintenance, Chemical Synaptic Transmission, Homophilic Cell Adhesion, and Secretory Vesicle (Fig. 3e)^69^. Notably, the “Homophilic Cell Adhesion” module was heavily enriched with cadherins primarily sourced from CBC and RGC datasets. This distribution aligns with established roles for cadherins in mediating CBC axonal innervation and RGC dendritic targeting to SACs, while being largely dispensable for SAC stratification itself^60,67^. Interestingly, the existence of an “Extracellular Matrix Organization” module suggests that scaffolding molecules – often overlooked in transcriptomic studies – play a critical role in stabilizing synaptic recognition and facilitating the physical assembly of the DS circuit^70^.

Within the Cell Adhesion/Synaptic Structure Maintenance module, IgLON5 emerged as a particularly compelling candidate: It was detected exclusively in the ChAT-Cre iPEEL dataset (color-coded for SACs iPEEL), marking it as a specifically associated with SAC-innervated sublaminae, and its retinal function remains unknown (Fig. 3e). Notably, although *Iglon5* transcripts were near the limit of detection in existing transcriptomic datasets^56^, the protein was identified as high-abundance in our surface proteomics dataset (Extended Data Fig. 9a, b) and was highly enriched in ChAT iPEEL samples (Fig. 1l). This discrepancy highlights the power of iPEEL to uncover functionally significant proteins that are overlooked by transcriptomic approaches. We confirmed *Iglon5* transcripts expression in both SACs and DSGCs (Fig. 3f and Extended Data Fig. 9c), indicating that the protein might contribute by either or both synaptic partners.

To investigate whether IgLON5 associates with synaptic compartments, we used biolistic labeling to express HA-tagged IgLON5 in individual SACs together with Gephyrin-mCherry or PSD95-mCherry and found preferential colocalization with Gephyrin-positive over PSD95-positive sites (Fig. 3g-j, and Extended Data Fig. 9d-g), indicating a preference for inhibitory over excitatory synaptic compartments. SACs serve here as representative examples, since *Iglon5* is also expressed in DSGCs, the same preference may apply there. We also tested this question on endogenous protein using proximity ligation assays (PLA) on wild-type and *Iglon5* knockout retina. PLA signal was significantly more abundant for IgLON5-Gephyrin than for IgLON5–PSD95 or IgLON5–VGAT, and was reduced to background in knockout retina (Fig. 3k-m and Extended Data Fig. 9h, i). This independently supports a preferential association of IgLON5 with inhibitory postsynaptic compartments, consistent with a recent proteomic study of brain synapses reporting IgLON5 enrichment at inhibitory synapses^71^. Given the central role of inhibition in generating direction selectivity in the DS circuit^72,73^, we next asked whether IgLON5 is required for DS circuit function.

### Large-scale Functional Imaging Reveals a Specific Role for IgLON5 in Regulating Direction-Selective Responses

To determine whether IgLON5 contributes to retinal circuit function, we used an unbiased, large-scale imaging approach to record visual responses from thousands of RGCs within individual retinas (Fig. 4a)^74^. We used the Thy1-jRGECO1a-8.5 line^75^, which expresses the red-shifted calcium indicator jRGECO1a broadly across diverse RGC types (Fig. 4b, top), and crossed this line with *Iglon5* mutants^76^. To account for spatial variation, each preparation was aligned to retinal cardinal orientation using the S-opsin gradient along the dorsal-ventral axis (Fig. 4b, bottom and Extended Data Fig. 10a, b)^77,78^. We first characterized general response properties of RGCs in wild-type and *Iglon5^-/-^* mice using the chirp stimulus to probe contrast and temporal frequency, an approach widely used for functional classification of RGCs^74,79^. Using a Gaussian mixture model (GMM)^79^, we grouped all 4,611 RGCs recorded in wild-type and 7,503 RGCs in *Iglon5^-/-^* retinas into 14 functional clusters, each displaying robust response profiles (Fig. 4c and Extended Data Fig. 10c-f). Notably, all functional clusters were present in both genotypes, and their characteristic response dynamics were also preserved (Fig. 4d and Extended Data Fig. 10c-f). Although subtle changes in cluster representation cannot be excluded, these results indicate that the major functional response classes are preserved in *Iglon5^-/-^* retinas.

**Fig. 4:**
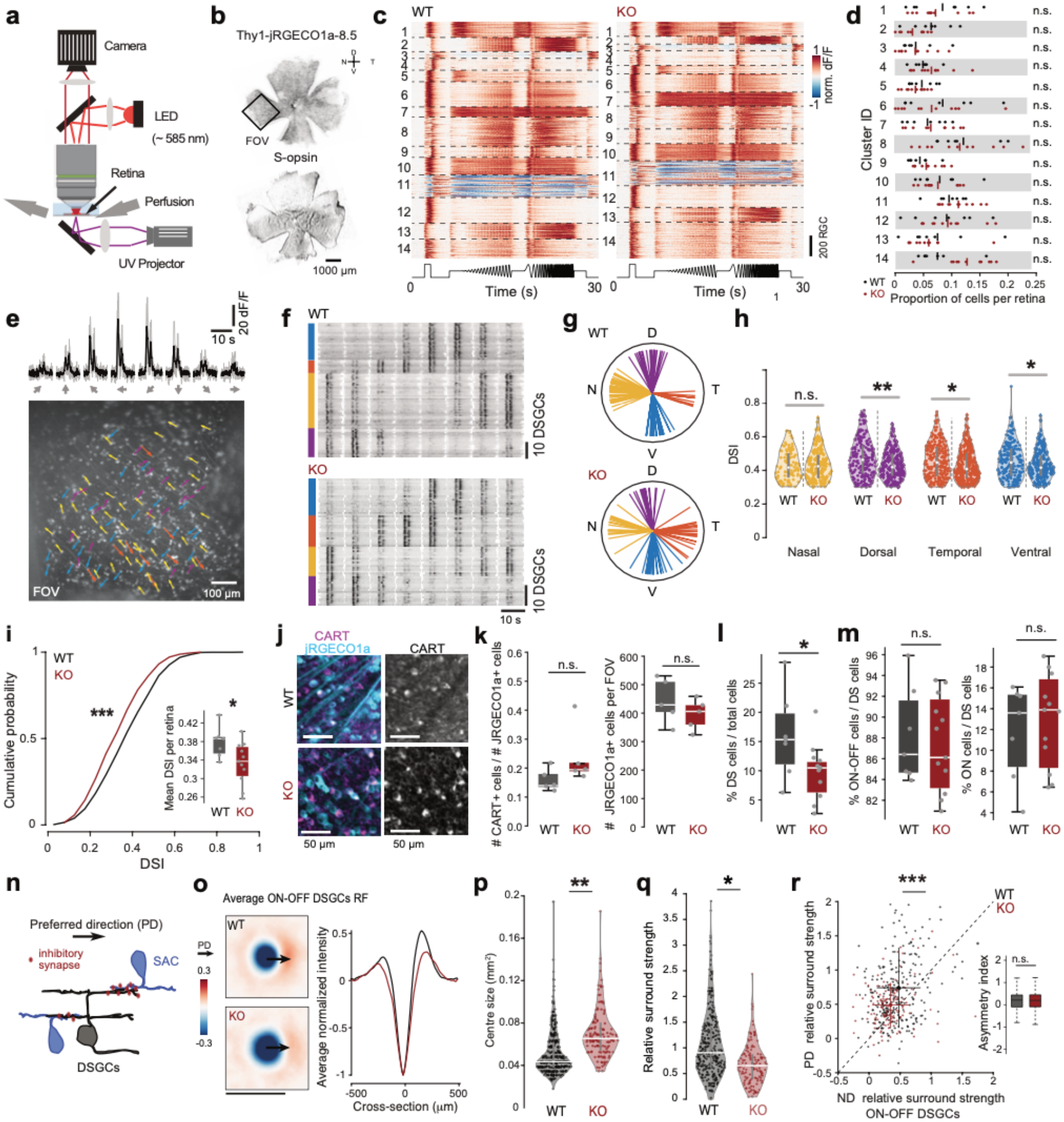
Loss of IgLON5 weakens direction-selective tuning while preserving overall RGC responses. **a,** Schematic of the epifluorescence imaging setup. **b,** Example WT retina expressing jRGECO1a, with the recorded field of view (FOV; black box, top) and corresponding S-opsin staining for orientation (bottom). **c,** Normalized calcium responses to the chirp stimulus from RGCs, clustered by GMM (clustering performed on all cells: WT, 4,611; KO, 7,503; 14 clusters; traces shown are random subsamples: WT, 2,298 cells; KO, 2,298 cells). **d,** Proportion of RGCs assigned to each cluster between WT (black) and KO (red) retina. Vertical lines indicating mean proportions. Mann–Whitney *U* tests, FDR-corrected (Benjamini–Hochberg); n.s., *P* > 0.05. **e,** Example response of an ON-OFF DSGC in a WT retina (top). Example FOV showing ON-OFF DSGCs color-coded by preferred directions in a WT retina (bottom). **f,** Representative responses of DSGCs (DSI > 0.3, *P* < 0.05) sorted by preferred direction in WT (n = 95, top) and KO (n = 69, bottom) retinas. **g,** Polar plots showing preferred directions of ON-OFF DSGCs in WT (top) and KO (bottom) retinas. **h,** DSI Distribution for DSGCs (DSI > 0.3, *P* < 0.05), separated by preferred cardinal direction, in WT and KO retinas. Permutation test; ** *P* < 0.01; * *P* < 0.05, n.s., *P* > 0.05. **i,** Cumulative distribution of DSIs for DSGCs (WT, n = 4,611; KO, n = 7,503; Kolmogorov-Smirnov test, *P* = 1.7 × 10⁻¹¹). Inset, mean DSI in WT and KO retinas (WT vs KO; Mann–Whitney *U* test, *P* = 0.044).*** *P* < 0.001; * *P* < 0.05. **j,** Immunostaining for jRGECO1a (cyan) and CART (magenta) in WT (top) and KO (bottom) retinas. Scale bar, 50 μm. **k,** Quantification of the fraction of CART-positive DSGCs among all jRGECO1a-expressing RGCs (left) and the average number of jRGECO1a-expressing RGCs per FOV (right) in WT and KO retinas (WT, n = 5 retinas; KO, n = 5 retinas; Mann–Whitney *U* test, n.s., *P* > 0.05). **l,** Quantification of the fraction of DSGCs among all RGCs (WT, n = 7 retinas; KO, n = 11 retinas). Mann–Whitney *U* test, *P* = 0.035. * *P* < 0.05. **m,** Quantification of the fraction of ON-OFF DSGCs among all DSGCs (left) and ON DSGCs among all DSGCs (right). Mann–Whitney *U* test, n.s., *P* > 0.05. **n,** Schematic of the DS circuit highlighting asymmetric inhibitory input from SACs onto DSGCs. **o,** Average spatial RFs (left) and normalized x-axis profiles (right), aligned to PD for ON-OFF DSGCs in WT (black) and KO (red) retinas. **p,** Violin plots of RF center size for ON-OFF DSGCs in WT (black) and KO (red) retinas. White line and vertical lines mean ± SD. Linear mixed-effects model (LME), *P* = 0.0099. ** *P* < 0.01. **q,** Violin plots of relative surround-strength normalized to center strength for ON-OFF DSGCs. White line and vertical lines mean ± SD. LME; *P* = 0.035. * *P* < 0.05. **r,** Scatter plot of relative surround strength at the PD versus that at the ND for individual ON-OFF DSGCs in WT (black) and KO (red) retinas. Circles and lines indicate mean ± S.D. Linear mixed-effects model (LME), *P* = 0.0006. Insets, box plots showing the asymmetry index of relative surround strength for WT and KO, defined as (PD − ND)/(PD + ND), where PD and ND denote relative surround strength in the preferred and null directions. Mann–Whitney U test, n.s. *** *P* < 0.001; n.s., *P* > 0.05.

We therefore asked whether IgLON5 loss affects direction selectivity, given its enrichment in the DS circuit and expression in both SACs and DSGCs (Fig. 3f). We used a bright bar moving across the visual field at 500 μm/s to activate both ON-OFF and ON DSGCs^80^. This stimulus elicited robust and reproducible DS responses across retina locations (Fig. 4e and Extended Data Fig. 11a), revealing the expected cardinal direction tuning in both genotypes (Fig. 4f, g and Extended Data Fig. 11a-g). While preferred directional tuning was preserved between genotypes (Fig. 4f, g, and Extended Data Fig. 11b, c, e-g), the strength of direction selectivity, computed as DS index (DSI), was significantly reduced in three of the four cardinal directions and showed an overall decrease in *Iglon5^-/-^* mice (Fig. 4h, i, and Extended Data Fig. 11h-i). This reduction is unlikely to reflect differences in cell sampling or reduced DSGC number, as the fraction of RGCs expressing Cart, a well-established marker of DSGCs^81^, remained unchanged between genotypes (Fig. 4j, k). Instead, a consistent shift of the DSI distribution toward lower values in *Iglon5^-/-^* retinas reduced the fraction of cells classified as DS cells while preserving the relative proportions of ON-OFF and ON DSGC subtypes among DS-cells (Fig. 4l, m). Together, these results indicate that IgLON5 contributes to the strength of direction-selective responses across the retina, while preserving their overall cardinal organization.

### IgLON5 Loss Alters DSGC Response Amplitude and Spatial Integration

To better understand the functional changes underlying reduced direction selectivity, we next examined how IgLON5 loss affects DSGC response amplitudes. Comparing DSGCs with matched DSI values, we observed that *Iglon5^-/-^* cells exhibited a paradoxical increase in response magnitude across all directions, including the preferred axis (Extended Data Fig. 11j-m), along with impaired gain control to global luminance changes (Extended Data Fig. 11n, o). Given that the preferential localization of IgLON5 is in inhibitory synapses (Fig. 3h-m) and direction selectivity arises largely from asymmetric inhibitory inputs (Fig. 4n)^73,82–84^, we hypothesized that the elevated gain could be due to reduced surround inhibition in the absence of IgLON5. We then probed changes in the spatial properties of DSGC inhibitory surround structure using high-resolution receptive field (RF) mapping as a functional readout of the interaction between excitatory and inhibitory inputs^74^. Interestingly, in wild-type DSGCs, high-resolution RF mapping revealed a characteristic asymmetric surround structure with a clear spatial bias along the preferred-null axis and an enrichment of inhibitory strength in the null direction (Fig. 4o, p and Extended Data Fig. 12a, b and 13). This specific spatial organization potentially reflects the asymmetric synaptic contributions from SAC-mediated inhibition (Fig. 4n). Although not previously described in DS circuits, likely due to the difficulty of functionally mapping inhibitory surround organization, this pattern is reminiscent of the asymmetric receptive field architecture observed in other ganglion cell subtypes, such as J-RGCs^34^.

Comparing genotypes revealed that although the fundamental asymmetry of the surround remained intact, *Iglon5^-/-^* DSGCs exhibited a significant alteration of RF spatial structure (Fig. 4o). Specifically, RF centers were significantly enlarged – by 50% on average for both ON and ON-OFF subtypes – accompanied by a reduction in relative surround strength (Fig. 4p-r and Extended Data Fig. 12b-e). Importantly, this functional RF expansion was not a byproduct of morphological changes, as dendritic size and area in Pcdh9-Cre labeled ON DSGCs were identical between wild-type and *Iglon5*^-/-^ mice (Extended Data Fig. 12f-j). RF expansion could also be reproduced by reducing surround inhibition in wild-type retinas (Extended Data Fig. 14). This decoupling of dendritic structure and receptive field size suggests that weakened surround suppression is a contributor for the expanded receptive field. Quantification of the relative surround strength showed a significant reduction in ON-OFF DSGCs in *Iglon5^-/-^* cells compared to wild-type cells (Fig. 4q, r), whereas ON DSGCs exhibited a similar but non-significant trend (Extended Data Fig. 12d, e; *P* = 0.099, 12d). Notably, the overall degree of surround asymmetry, defined as the difference in surround intensity between preferred and null directions, was not significantly altered (Fig. 4r and Extended Data Fig. 12e insets). Together, these findings suggest that IgLON5 loss alters the strength of surround-mediated suppression without an overt disruption of its spatial asymmetry, potentially contributing to weaker direction-selective tuning.

### Preserved SAC Anatomy and Basal Inhibition Following IgLON5 Loss

The deficits in direction selectivity and spatial integration prompted us to examine whether IgLON5 loss alters SAC structure or inhibitory function. SACs in *Iglon5^-/-^* mice retained their stereotyped stratification, morphology, and density, with no overt anatomical or lamination defects (Fig. 5a,b and Extended Data Fig. 15a-f). Presynaptic and postsynaptic densities at SACs also show no difference between wildtype and *Iglon5^-/-^* mice (Extended Data Fig. 15g-r). Despite this preserved anatomy, IgLON5 loss could alter the efficacy of reciprocal inhibition between SACs, thereby influencing the directional selectivity of DSGCs ^85,86^. Because pairwise SAC–SAC connectivity is sparse^87^, we used ChAT-Cre to express ChR2 transgenically throughout the SAC population, enabling broad optogenetic activation of SACs while recording GABAergic currents from individual SACs (Fig. 5c, d). Light-evoked inhibitory currents were robust and bicuculline-sensitive in both genotypes (Fig. 5e, f), with no detectable differences in response amplitude or peak latency (Fig. 5g, h). Short-term synaptic properties were also preserved, with no detectable differences in estimated readily releasable pool (RRP) size, release probability, or replenishment rate (Fig. 5i-k). Together, the preserved SAC morphology, basal SAC–SAC inhibitory transmission, and presynaptic release properties suggest that, despite its association with inhibitory postsynaptic compartments, IgLON5 contributes to direction-selective circuit function through mechanisms other than maintaining basal reciprocal inhibition between SACs.

**Fig. 5:**
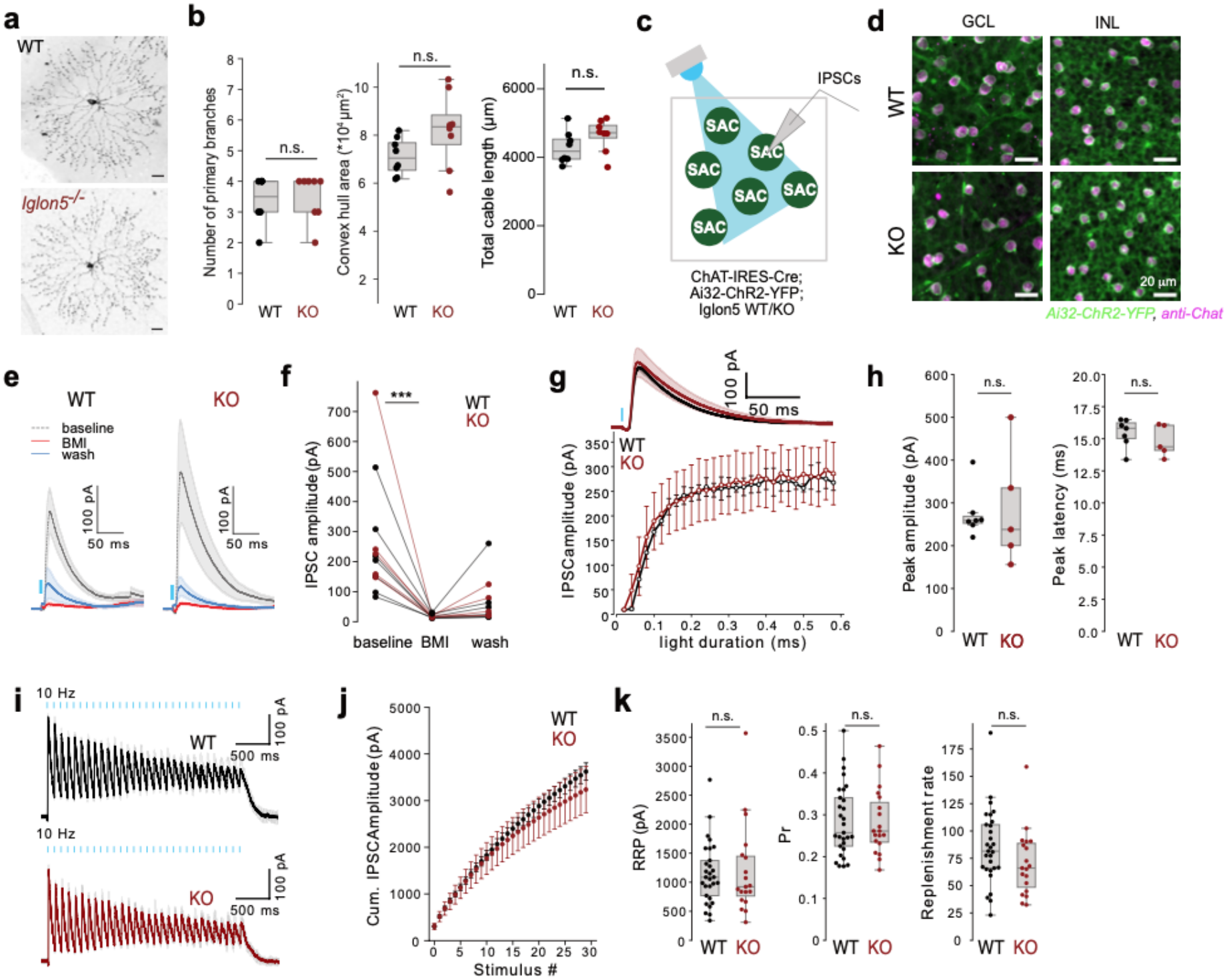
SAC morphology and synaptic physiology are preserved in IgLON5 KO retinas. **a,** Representative images of SACs in WT (top, black) and KO (bottom, red) retinas. Scale bar, 20 μm. **b,** Quantification of morphometric analyses of WT and KO SACs (WT: n = 8 cells; KO: n = 8 cells). Left: number of primary branches. Center: convex hull area. Right: total branch length. Mann–Whitney U test, n.s., *P* > 0.05. **c,** Schematic of whole-cell patch-clamp recordings of inhibitory postsynaptic currents (IPSCs) in SACs, with blue light activation of Channelrhodopsin expressed in all the surrounding SACs and the recorded SAC itself **d**, Representative images showing colocalization of Ai32-ChR2-YFP expression (green) with anti-ChAT immunostaining (magenta) in WT and KO retinas, in the ganglion cell layer (GCL) and inner nuclear layer (INL). Scale bar, 20 μm. **e**, Representative IPSC responses to optogenetic stimulation (blue square) in WT and KO retinas (WT, n = 7 retinas; KO, n = 5 retinas). Traces show mean IPSC responses of one example SAC at baseline (grey), after application of bicuculline methiodide (BMI, 20 μM; red), and after washout (blue). Shaded areas indicate SEM. **f**, Quantification of IPSC amplitudes at baseline, after BMI application, and after washout (WT, n = 7 retinas; KO, n = 5 retinas). Wilcoxon signed-rank test, *P* = 0.00024. **g**, Representative IPSC trace (top) and mean IPSC amplitude in response to increasing optogenetic stimulation durations (bottom) in WT and KO retinas (WT, n = 7 retinas, 30 cells; KO, n = 5 retinas, 19 cells). **h**, Mean IPSC amplitude (left) and peak latency (right) in WT and KO retinas (WT, n = 7 retinas, 30 cells; KO, n = 5 retinas, 19 cells). Mann–Whitney U test, n.s., *P* > 0.05. **i**, Representative mean IPSC traces evoked by 10 Hz optogenetic stimulation in WT and KO retinas. **j**, Cumulative IPSC amplitude during 10 Hz optogenetic stimulation in WT and KO retinas (WT, n = 7 retinas, 30 cells; KO, n = 5 retinas, 19 cells). **k**, Quantification of the readily releasable pool (RRP, left), release probability (Pr, middle), and replenishment rate (right), estimated from cumulative IPSC amplitudes (WT, n = 7 retinas, 30 cells; KO, n = 5 retinas, 19 cells). Mann–Whitney U test, n.s., *P* > 0.05.

### IgLON5 Supports Fast Temporal Processing in SACs

These results constrain where the deficit can lie. Inhibitory synapses onto SACs are present in normal numbers and transmit normally when driven optogenetically. Although we did not directly assess SAC–DSGC transmission, presynaptic site density at SACs is unchanged and the spatial asymmetry of DSGC surround inhibition is preserved, neither of which would be expected if these synapses were lost or structurally altered. The weakened surround inhibition observed in DSGCs under visual stimulation therefore likely reflects altered dynamic recruitment of inhibition rather than an evident disruption of SAC connectivity.

We therefore asked whether IgLON5 loss alters how SACs process visual input. We crossed ChAT-Cre mice onto the *Iglon5*-/- background and virally expressed jRGECO1a in ON-SACs (Fig. 6a), then probed receptive fields using a shifting checker stimulus and contrast and temporal frequency tuning with the full-field chirp stimulus. SAC spatial receptive fields showed no detectable differences between genotypes (Fig. 6b, c). Responses to the full-field chirp, however, revealed a selective alteration in temporal tuning in *Iglon5*^-/-^ SACs (Fig. 6d-g). While contrast tuning (Fig. 6f) and low-frequency responses remained largely preserved, responses at higher temporal frequencies were strongly attenuated (Fig. 6g). This attenuation was not evident in DSGC responses to the full-field chirp stimulus (Extended Data Fig. 11n), indicating that the deficit is specific to the SAC pathway rather than reflecting a general impairment of the inner retina to follow rapid luminance changes.

**Fig. 6:**
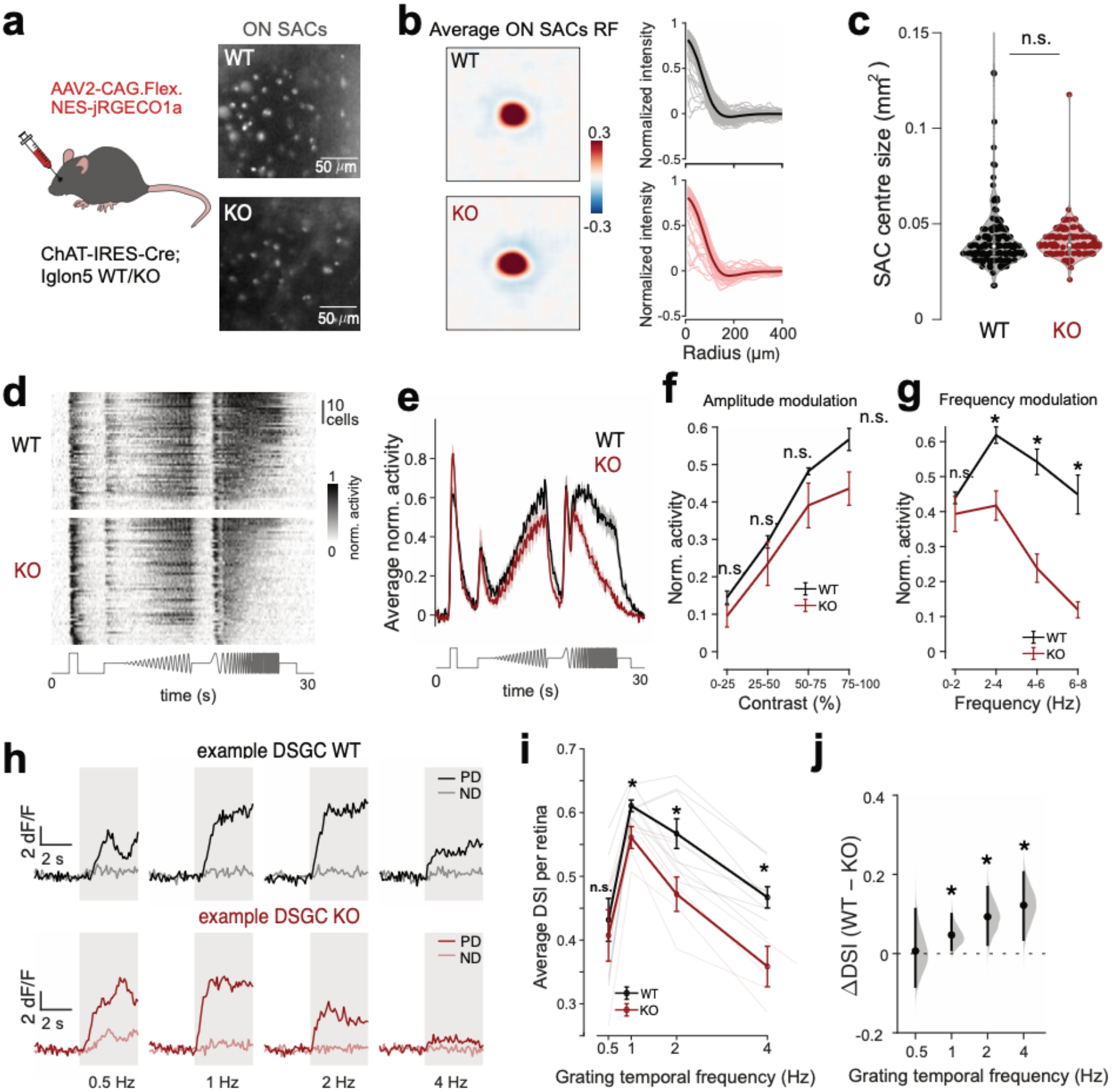
Altered temporal tuning in DSGCs and SACs of IgLON5 KO retinas. **a,** Representative field of view (FOV) from a WT and KO ChAT-IRES-Cre retina expressing the calcium indicator jRGECO1a in ON SACs. **b,** Average spatial receptive fields (RFs, left) and normalized radial profiles (right) of ON SACs in WT and KO retinas (WT, n = 166 cells; KO, n = 132 cells). **c,** Quantification of RF center size for ON SACs in WT and KO retinas (WT, n = 166 cells; KO, n = 132 cells). Linear mixed-effects model (LME), n.s., *P* > 0.05. **d,** Normalized calcium responses to the chirp stimulus from ON SACs passing the quality criterion (QI > 0.4; WT, n = 54 cells; KO, n = 58 cells). **e,** Genotype-averaged calcium responses to the chirp stimulus in WT and KO ON SACs (WT, n = 54 cells; KO, n = 58 cells). **f,** Quantification of mean response amplitude across contrast levels during the contrast-modulation phase of the chirp stimulus in WT and KO ON SACs (WT, n = 54 cells; KO, n = 58 cells). Mann–Whitney *U* tests, n.s., *P* > 0.05. **g,** Quantification of mean response amplitude across temporal frequencies during the frequency-modulation phase of the chirp stimulus in WT and KO ON SACs (WT, n = 54 cells; KO, n = 58 cells). Mann–Whitney *U* tests, FDR-corrected (Benjamini–Hochberg), n.s., *P* > 0.05. * *Padj* = 0.048, *Padj* < 0.05. **h,** Example response of WT and KO DSGCs to moving grating at increasing temporal frequency, while spatial frequency is kept constant at 0.12 cycles/°. Darker lines indicate response in preferred (PD) and null direction (ND). **i,** Mean direction selectivity index (DSI) of DSGCs in WT and KO retinas in response to gratings moving at increasing temporal frequency (WT, n = 1,865; KO, n = 1,410 DSGCs). DSGCs were identified using moving gratings at 250 μm/s (DSI > 0.3, *P* < 0.05). Permutation test, FDR-corrected (Benjamini–Hochberg); n.s., *P* > 0.05; * *P* < 0.05; **j,** Difference in DSI between WT and KO at each speed. Vertical lines are 95% percentile confidence intervals. Shaded half-violins show the distribution of ΔDSI from a hierarchical bootstrap. Statistics computed on permutation test, FDR-corrected (Benjamini–Hochberg); n.s., *P* > 0.05; * *P* < 0.05.

To ask whether this temporal deficit is reflected in circuit output, we measured DSGC responses to drifting gratings across a range of temporal frequencies while maintaining a constant spatial frequency. The strength of direction selectivity was comparable between genotypes at low temporal frequencies but became progressively weaker in *Iglon5*^-/-^ DSGCs as temporal frequency increased (Fig. 6h-j), indicating a preferential impairment of circuit output during faster motion. The deficit increased progressively with temporal frequency and was already detectable at 2 Hz, corresponding to the stimulus velocity (500 μm/s) used in our moving-bar experiments. This is consistent with the reduced DSI observed under those conditions (Fig. 4h-i). Impaired temporal processing in SACs may also contribute to the weakened surround strength observed in DSGCs receptive fields (Fig. 4o-r). Together, these findings suggest that IgLON5 supports fast temporal processing in SACs, and impaired SAC temporal processing as a candidate contributor to the stimulus-dependent DSGC phenotype.

## Discussion

Understanding how molecular programs give rise to precise neural circuit architecture remains a central challenge in neuroscience. Here, we establish a framework combining surface proteomics, transcriptomics, and functional imaging in the vertebrate retina. iPEEL profiling identified 1,172 CSPs across the molecular neighborhoods sampled by five Cre lines spanning the IPL (Fig. 1). Restricting transcriptomic analyses to genes encoding these proteins recovered retinal neuronal taxonomies, including types with overlapping stratification, and identified compact gene sets associated with cell-type identity and laminar organization (Fig. 2). Circuit-focused analysis then nominated IgLON5 for functional investigation (Fig. 3). Loss of IgLON5 altered direction selectivity, spatial integration, and stimulus-dependent response properties without detectable changes in the anatomical features or basal SAC-SAC transmission measured here (Figs. 4–6). Together, these findings provide a surface-proteomic resource and an experimental strategy for identifying molecular contributors to retinal circuit function.

### Cell-Surface Proteins as Informative Features for Distinguishing Cell Types

The laminar organization of the IPL represents one of the most ordered and evolutionarily conserved synaptic architectures in the vertebrate central nervous system^88^. Hundreds of neuronal cell types must achieve precise vertical targeting and horizontal synaptic recognition within a dense synaptic neuropil, making the IPL a powerful model for understanding the construction of three-dimensional neural circuits^1^. Although a few proteins have shown laminar enrichments^89,90^, a systematic mapping of these molecular landscapes across the IPL sublaminae remained elusive. We used iPEEL in a distinctive way to address this question. While previous surface proteomic studies were largely constrained by the multiplexing limits of quantitative analysis^27,28,91,92^, we simultaneously examined five closely related retinal cell types across 27 samples for rigorous quantitative and comparative analyses (Extended Data Fig. 1n). This scale and spatial resolution enabled us to resolve layer-specific protein enrichment (Fig. 1k, l), and more importantly, distinguish closely related neuronal identities based solely on their CSP signatures.

Single-cell transcriptomics has been widely used to define neuronal diversity^3,93^, yet it remains unclear which molecular features are instructive for connectivity rather than simply reflective of transient cellular states captured in snapshot profiles. By intersecting the IPL-CSP atlas (Supplementary Table 2) with scRNA-seq datasets, we resolved CBC, AC, and RGC types, collectively over 120 cell types (Fig. 2 and Extended Data Fig. 5j-m). We consider these results significant for two reasons. First, cell type separation by CSPs is not a property of surface proteins in general. Randomly selected surface protein sets achieve only partial cell-type separation (Fig. 2c, d, f, g and Extended Data Fig. 5i, m) and fail entirely under feature reduction (Fig. 2k, m-o), indicating that the iPEEL-derived set is enriched for the specific molecules that distinguish types rather than benefiting from the informativeness of the surfaceome as a class.

Second, these CSPs are not simply the genes that conventional scRNA-seq analysis pipelines would select. Standard feature selection identifies highly variable genes (HVGs) by statistical variance. Notably, these CSPs barely overlap with HVGs (Extended Data Fig. 5d, h). The striking divergence between HVGs and the functional surfaceome is critical: While HVGs effectively categorize cell types^94,95^, they show negligible overlap with the core module CSPs (Extended Data Fig. 6e-h). This suggests that many genes statistically powerful for defining neuronal types may represent transcriptomic or metabolic signatures rather than molecules that directly mediate neuronal interactions. In contrast, the CSPs we identified – many of which exhibit relatively low transcriptional variance – represent the protein-level features present at the cell surface, the compartment where laminar targeting and partner selection occur.

Of note, the IPL-CSPs are not restricted to integral membrane proteins. Because iPEEL labels whatever lies within the biotinylation radius of the bait membrane^96,97^, the atlas also contains secreted proteins, extracellular matrix components, and peripheral membrane-associated proteins from the space between apposed processes (Supplementary Table 2). We regard this as a feature rather than a contaminant: Targeting and partner selection depend not only on transmembrane adhesion molecules but also on matrix and secreted cues at the interface^98,99^ (Fig. 3e). Their inclusion is one reason the IPL-CSP set differs from, and outperforms, gene sets selected by annotation or by variance. By shifting the definition of a cell type from a statistical cluster toward a functional surface signature, we provide a more biologically grounded framework for understanding how genetic programs are translated into the physical architecture of the nervous system.

### CSP Atlas as a Foundation to Interrogate Neuronal Stratification and Candidate Molecular Interactions

The significance of this approach extends beyond classification and toward a molecular description of the interfaces at which retinal connections are established. For well-characterized types, such as the CBC types, CSP signatures accurately mirrored established axonal targeting patterns (Fig. 2h and Extended Data Fig. 6a, b). More importantly, this framework allows us to predict the stratification of previously uncharacterized cell types; for example, the CSP profiles of novel RGC types 7 and 8 indicate they are S5-targeting cells (Fig. 2i and Extended Data Fig. 6c, d). Similarly, for the vast majority of uncharacterized AC types, correlating their CSP landscapes with identified laminar module CSPs could enable generating testable hypotheses regarding their laminar targeting and potential circuit functions. This shifts the paradigm of cell-type classification from a purely transcriptomic exercise to a structural and functional one, suggesting that circuit assembly may therefore be understood as a process of molecular recognition operating within a high-dimensional space where matching surface codes enable precise partner selection and synaptic placement.

Our analysis suggests that a compact repertoire of CSPs is sufficient to program the complex architecture of retinal connections. While simultaneous manipulation of multiple genes remains technically challenging in mammals, we bypassed this hurdle by adopting cell-type taxonomy as a functional readout for molecular specificity. The rationale is straightforward: If a cell type cannot be uniquely distinguished by its surface proteins, it cannot execute the non-random connections required for precise circuit assembly. Therefore, the minimal number of CSPs required to resolve cellular identity defines the molecular bandwidth necessary to wire that circuit. Strikingly, we found that a repertoire of only 100 to 150 core CSPs is sufficient to resolve cell-type identity with high fidelity (Fig. 2p-o and Extended Data Fig. 8). This bandwidth suggests that the mammalian surfaceome is highly efficient rather than redundant, utilizing a high-dimensional molecular space to prevent cross-wiring among closely related cell types. This finding provides a potential scaling law for other regions of the central nervous system: If a computationally diverse tissue like the retina can be programmed by such a streamlined set of molecules, other complex structures, such as the cortex, likely follow a similar principle of molecular efficiency. Our multimodal framework (surface proteomics-transcriptomics integration) thus offers a repeatable pipeline to test these limits across different species and brain regions.

### IgLON5’s Role in Mediating Direction-Selective Computation

The identification of IgLON5 as a regulator of DS responses exemplifies the necessity of linking proteomics with functional population recording. This study reveals two insights that underscore the limitations of traditional transcriptomic and anatomical studies. First, although *Iglon5* mRNA expression level is barely detected in SACs, our iPEEL data identified IgLON5 protein as a high-abundance CSP within the SAC interaction network (Fig. 1m, 3e and Extended Data Fig. 9a, b). This discrepancy highlights the necessity of direct proteomic measurements for identifying essential synaptic organizers. Second, despite preserved gross anatomy and basal SAC-SAC inhibitory transmission in *Iglon5^-/-^* mice (Fig. 5), large-scale population recordings revealed reduced direction selectivity, enlarged receptive-field centers, and decreased surround strength (Fig. 4 and Extended Data Figs. 10–13), consistent with weakened surround inhibition (Extended Data Figs. 14). Interestingly, DSGCs also exhibited altered temporal tuning, with attenuated responses to drifting gratings at higher temporal frequencies (Fig. 6h-j), pointing to a more complex interplay of mechanisms within the DS circuit.

Direct imaging of SACs provided a link between these temporal and spatial alterations, revealing attenuated responses to rapidly changing visual input (Fig. 6d-g). These changes did not reflect a general disruption of retinal response dynamics: the broader RGC population retained its functional cluster organization and characteristic response profiles, and DSGC temporal responses to the chirp stimulus were preserved (Extended Data Fig. 11n). Nevertheless, attenuated SAC responses at higher temporal frequencies therefore provide a plausible mechanistic basis for the stimulus-dependent DSGC phenotype. Reduced recruitment of SACs during rapid visual stimulation weakens their stimulus-evoked responses, and thus GABAergic output onto DSGCs, thereby reducing the separation between preferred- and null-direction responses. Altered cholinergic signaling could also contribute to changes in DSGC response gain, consistent with nondirectional cholinergic facilitation^100^. Although the spatial organization of SAC receptive fields was preserved (Fig. 6b, c), weaker stimulus-dependent recruitment of SACs could reduce their inhibitory influence on DSGCs without altering where that inhibition originates, weakening the relative surround and increasing the effective receptive-field center size (Fig. 4o– r). This interpretation is consistent with the effects of pharmacologically reducing GABAergic inhibition (Extended Data Fig. 14). Thus, altered DS tuning may reflect changes in effective inhibition arising from impaired recruitment of inhibitory neurons, even when their synapses remain functional.

### Potential Mechanisms of IgLON5 Action

Loss of IgLON5 attenuated SAC responses to rapid visual modulation and reduced DSGC direction selectivity at higher grating temporal frequencies. This shared frequency dependence indicates that weaker SAC recruitment during rapid stimulation would reduce visually evoked GABAergic and cholinergic SAC influence on DSGCs, even with basal SAC–SAC inhibitory transmission preserved. One possibility is that IgLON5, a GPI-anchored adhesion molecule, helps organize postsynaptic receptors in SAC dendritic domains where inhibitory signals interact with bipolar-cell inputs of different temporal kinetics^101^. IgLON5’s preferential association with gephyrin-positive compartments motivates this hypothesis, and receptor clustering by related IgLON proteins in *C. elegans* provides a precedent^102^. IgLON5 expressed in DSGCs could also help organize postsynaptic receptors at sites of SAC input. If receptor positioning shapes how DSGCs integrate inhibitory signals, its disruption could further affect motion vision during fast motion, compounding the effect of reduced SAC recruitment. We emphasize that this remains speculative: Our data constrain what IgLON5 does not do more tightly than what it does. Distinguishing this account from alternatives, such as altered SAC intrinsic filtering, or a contribution at bipolar inputs onto SAC dendrites, would require, in future work, conditional deletion combined with recordings that isolate the affected input.

Despite these open questions, our findings show that loss of IgLON5 alters the temporal and spatial operating range of the retinal DS circuit without detectable changes in SAC morphology, gross circuit organization, or the properties of basal SAC–SAC inhibitory transmission examined here. This illustrates how anatomical analysis alone can miss the functional consequences of losing a cell-surface protein. A similar gap between anatomy and function is evident in many neurological disorders, in which severe functional deficits can occur without obvious anatomical abnormalities^103,104^, suggesting that disruption of the surface-molecular logic may be an important path from genetic variation to circuit-level dysfunction. In the case of IgLON5, the role of retinal motion signals in gaze stabilization offers a possible link to the nystagmus and other oculomotor abnormalities reported in patients with anti-IgLON5 disease^105^. Although its complex autoimmune and neurodegenerative pathology differs fundamentally from targeted genetic deletion, our findings raise the possibility that altered retinal motion processing could contribute to some aspects of the clinical phenotype. More broadly, the IPL-CSP atlas provides a resource for generating testable hypotheses about how cell-surface proteins shape circuit organization and function. Combining the atlas with targeted perturbations and population recordings makes it possible to test how individual proteins influence both circuit architecture and the neural dynamics underlying computation.

## Methods

### Mice

All experiments were conducted in accordance with the National Institutes of Health Guide for the Care and Use of Laboratory Animals and were approved by the Chancellor’s Animal Research Committee at the University of California, Los Angeles (UCLA). Mouse protocols were also reviewed by the institutional preclinical core facility at the Institute of Science and Technology Austria (ISTA). All breeding and experimental procedures were performed under a license approved by the Austrian Federal Ministry of Science and Research, in accordance with Austrian and European Union animal welfare regulations (BMF-66.018/0017-WF/V/3b/2017).

Mice at postnatal day 6 (P6) and postnatal day 13 (P13) were used for all proximity labeling, biochemical validation, and proteomics experiments. Mice at P6 were used for *in situ* hybridization experiments, and mice at P14 were used for biolistic experiments. Adult mice were used for population calcium imaging. Both male and female mice were included, and all animals were maintained on a C57BL/6 background. The Cre-iPEEL mice were provided by the Liqun Luo laboratory, as previously described^27^. JamB-Cre (JAM-B-CreER, stock no. 029417)^34^, ChAT-Cre (ChAT-IRES-Cre, stock no. 006410), VGlut3-Cre (strain no. 018147)^36^, Fezf1-Cre (Fezf1-2A-dCre-D, strain no. 025110), and VGLUT2-Cre (strain no. 016963) mice were obtained from The Jackson Laboratory. Each Cre line was crossed with the Cre-iPEEL line to generate mice expressing membrane-bound HRP in the corresponding cell types of interest. Proximity labeling of JamB-, ChAT-, Fezf1-, and vGlut2-iPEEL retinas was performed at P6, when the IPL is undergoing active structural and synaptic development. Because robust Cre-driven HRP expression at S3 lamina in the vGlut3-iPEEL line does not emerge until P13, labeling for this strain was conducted at P13, while IPL development remains ongoing. To induce Cre expression in JamB-CreER mice, tamoxifen (50 mg/ml) was administered intraperitoneally to pups in two injections (2 μl and 4 μl) on two consecutive days between P0 and P3. For Fezf1-2A-dCre-D mice, trimethoprim (TPM) at a concentration of 0.25-0.30 mg/g body weight was administered intraperitoneally to pregnant dams at embryonic day 16 (E16).

*Iglon5* targeted knockout mice [C57BL/6NCrl-*Iglon5em1(IMPC)Mbp*/Mmucd] were obtained from the Mutant Mouse Resource and Research Center (MMRRC ID: 50638)^76^ and maintained as a heterozygous line. Thy1-jRGECO1a-GP8.5 mice were obtained from the Jackson Laboratory (Strain no. 032010). Pcdh9-Cre mice [Tg(*Pcdh9-cre*)NP276GsatMmucd] were obtained from the Mutant Mouse Resource and Research Center (MMRRC ID: 030851). *Iglon5^-/-^* mice were crossed with Thy1-jRGECO1a-GP8.5 mice for calcium imaging, and with ChAT-Cre or Pcdh9-Cre mice to assess SAC and ON DSGC morphology, respectively. For SAC calcium imaging experiments, *Iglon5^+/+^* and *Iglon5^-/-^* mice were crossed with ChAT-IRES-Cre mice. For patch-clamp experiments, *Iglon5^+/+^* and *Iglon5^-/-^* mice were crossed with mice heterozygous for ChAT-IRES-Cre and Ai32-ChR2-YFP (Ai32-ChR2-YFP, strain no. 024109).

### *Ex vivo* retinal proximity labeling

Mice were euthanized and eyes were rapidly dissected into carbogenated 10% HEPES in HBSS (10% HH; 5% CO_2_/95% O_2_). Retinas were isolated, flattened by making four radial cuts, and mounted on Mixed Cellulose Esters (MCE) Millipore membranes (0.45 µm pore size) with the retinal ganglion cell (RGC) side facing up. Within each litter, retinas were divided into control and experimental groups matched for genotype; control samples were processed identically except that H_2_O_2_ was omitted.

Retinas mounted on the membranes were incubated in carbogenated 10% HH containing 1 mM BxxP (APExBio) in 6-well plates on a shaker for 1 h at room temperature. Labeling was initiated in experimental samples by addition of 0.3% H_2_O_2_ at a 1:100 dilution (final concentration 0.003%) and allowed to proceed for 5 min with shaking. The reaction was quenched by transferring membranes to freshly prepared quencher solution containing 10 mM sodium ascorbate, 10 mM sodium azide, and 5 mM Trolox in carbogenated 10% HH, with washes of 2 min per time, five times. Retinas were then gently lifted from the membranes, transferred to Protein LoBind tubes (Eppendorf), drained thoroughly to remove excess liquid, snap-frozen in liquid nitrogen, and stored at −80°C until further processing.

For each Cre line, five biological replicates with 15 retinas were collected, including two control and three experimental samples. In addition, two replicates each of common controls (HRP⁺; Cre⁻ treated with H_2_O_2_) were collected and used during downstream analysis to remove nonspecifically labeled proteins; these controls were compared with experimental samples from all Cre lines. For each experiment, one retina per condition was reserved for histological validation of labeling efficiency and tissue integrity. These retinas were fixed in 4% paraformaldehyde in 1× PBS for 1 h at 4 °C, cryoprotected overnight in 30% sucrose in 1× PBS, embedded the following day in O.C.T. compound (TissueTek), and stored at -80 °C until use.

### Tissue Lysis and Streptavidin Enrichment

Previously labeled iPEEL retinas stored at −80 °C were thawed on ice and pooled at 15 retinas per biological replicate in 300 μl High-SDS RIPA buffer supplemented with protease inhibitors (50 mM Tris-HCl, pH 8.0; 150 mM NaCl; 1% SDS; 0.5% sodium deoxycholate; 1% Triton X-100; 1x protease inhibitor cocktail). Tissue was mechanically homogenized on ice using an electric pestle for two rounds of 90 s (approximately 3 min total), followed by probe sonication at 4 °C for three cycles of 30 s ON and 30 s OFF at 30W. To denature protein complexes, samples were boiled for 5 min at 95°C and then cooled on ice. Lysates were diluted 1:5 in SDS-free RIPA buffer to a final SDS concentration of 0.2%, rotated for 2 h at 4°C, and clarified by ultracentrifugation at 100,000 g for 30 min at 4 °C to remove cellular debris and lipid contaminants. The supernatant was collected for streptavidin enrichment, and 45 μl aliquots were reserved as input lysate for western blot analysis. Biotinylated proteins were captured overnight at 4 °C on a rotator using Pierce streptavidin magnetic beads (Thermo Fisher; 180 μl per replicate, corresponding to ∼15 μl beads per retina). Beads were separated from post-binding flowthroughs and washed twice for 4 min with 0.2% SDS RIPA buffer, once each with 1 M KCl, 0.1 M Na_2_CO₃, and 2 M urea/10 mM Tris-HCl (pH 8.0) for 1-2 min each, and then twice again for 4 min with 0.2% SDS RIPA buffer. Beads were then resuspended in 1 ml 0.2% SDS RIPA buffer, and a volume equivalent to 150 μl beads was submitted for proteomic analysis. Biotinylated proteins bound to the remaining 30 μl of beads were eluted by resuspending the beads in 30 μl elution buffer [2x NuPAGE LDS Sample Buffer (Thermo Scientific) supplemented with 20 mM dithiothreitol (DTT) and 2 mM biotin] and heating them at 95 °C for 10 min. 45 ul Post-binding flowthroughs were collected for western blot analysis, and the remaining flowthroughs were subjected to a second round of streptavidin enrichment using fresh beads to confirm near-complete collection of biotinylated proteins during the first enrichment step. All collected samples were stored at −80°C until further use.

### Biochemical validation

Lysate, flowthrough, and bead-elution samples were mixed with elution buffer [2X NuPAGE LDS Sample Buffer (Thermo Scientific) supplemented with 20 mM dithiothreitol (DTT) and biotin] and heated at 95 °C for 10 min. For western blot, equal volumes of each sample (4 μl), together with 4 μl Duo Pre-Stained Protein Ladder (LI-COR), were loaded onto 4–12% Bis-Tris gels (Thermo Scientific) and resolved by electrophoresis for 40 min at 200 V. Proteins were transferred to PVDF membranes (Thermo Scientific) using a semi-dry transfer system for 45 min at 15 V. Membranes were blocked in Intercept Blocking Buffer (LI-COR) for 90 min at room temperature and incubated overnight at 4 °C with anti-β-actin antibody (1:5,000; Thermo Fisher). After washing in TBST (Tris-buffered saline containing 0.1% Tween 20), membranes were incubated for 2 h at room temperature with IRDye 680RD anti-mouse IgM secondary antibody (1:10,000; LI-COR) and IRDye 800CW streptavidin (1:2,000; LI-COR) diluted in blocking buffer supplemented with SDS and Tween 20. Following three 10-min washes in TBST, membranes were imaged using an Odyssey infrared imaging system (LI-COR) in the 700- and 800-nm channels. For silver staining, equal volumes of each sample (13 μl), together with 2 μl Duo Pre-Stained Protein Ladder (LI-COR), were loaded onto Bis-Tris gels and subjected to electrophoresis. In-gel protein detection was performed using the Pierce^TM^ Silver Stain Kit (Thermo Fisher) according to the manufacturer’s protocol.

### MS sample preparation

Proteins bound to streptavidin beads were reduced with 5 mM TCEP and alkylated with 10 mM iodoacetamide by sequential 20-minute incubations at room temperature in the dark, with shaking at 1200 rpm on an Eppendorf Thermomixer. Proteins were then digested overnight at 37 °C with 0.1 µg Lys-C (FUJIFILM Wako) and 0.8 µg Trypsin (Thermo Scientific). Digestion was quenched by adding formic acid to a final concentration of 5% (v/v). Peptides were desalted using C18 tips (Thermo Scientific), eluted, and resuspended in 15 µL of 5% formic acid prior to LC-MS/MS analysis.

### Liquid chromatography–mass spectrometry (LC–MS/MS)

Peptide samples were analyzed using a Vanquish Neo ultra-high-performance liquid chromatography (UHPLC) system (Thermo Fisher Scientific) coupled online to a timsTOF HT mass spectrometer (Bruker Daltonics). Peptides were separated on a Bruker PepSep C18 column (150 µm inner diameter × 15 cm length, 1.5 µm particle size) using a multi-step reversed-phase gradient.

Mobile phase A consisted of water containing 0.1% formic acid (v/v), and mobile phase B consisted of 80% acetonitrile with 0.1% formic acid (v/v). Peptides were initially loaded and separated at a flow rate of 600 nL/min with a gradient of 5-10% B over 0-2 min. The flow rate was then reduced to 300 nL/min, and the gradient was increased from 10-10.5% B over 2.0-2.25 min, followed by 10.5-16% B from 2.25-8 min, 16-30% B from 8-23 min, 30-45% B from 23-26 min, and 45-60% B from 26-27 min. The column was subsequently washed by ramping to 95% B over 0.6 min and held at 95% B until 30 min at a flow rate of 500 nL/min before re-equilibration.

Mass spectrometric data were acquired on a timsTOF HT mass spectrometer operated in diaPASEF mode. DIA-PASEF acquisition covered a precursor mass range of m/z 300-1200, combined with trapped ion mobility separation. The ion mobility range was set from 1/K₀ = 0.60 to 1.60 V·s·cm⁻², with a TIMS ramp time of 100 ms and an accumulation time of 50 ms. DIA isolation windows were distributed across the m/z and ion-mobility dimensions to ensure comprehensive and uniform precursor sampling throughout the chromatographic gradient.

### MS data processing and statistical analysis

DIA data were processed using DIA-NN (version 1.9) in library-free direct DIA mode. In silico spectra for peptide identification were generated from the Mus musculus reference proteome (UniProt, Proteome ID UP000000589). Enzyme specificity was set to trypsin, with cysteine carbamidomethylating specified as a fixed modification. Double-pass mode DIA-NN neural network-based scoring and default quantification settings were used. Protein identification and quantification were performed at a false discovery rate of 1% at the peptide and protein level. Quantification of peptides was based on fragment ion peak areas as reported by DIA-NN, and protein intensities were derived from aggregated peptide signals. Statistical analysis was performed using FragPipe Analyst.

### Quantitative proteomic data analysis

The data processing pipeline yielded 7,837 quantifiable proteins. These proteins and their label-free quantification (LFQ) intensities were used for initial quality control analyses (LFQ distributions, correlation, and principal component analysis, generated using the R packages stats, factoextra, and clusterSim) across replicates (Supplementary Table 7). Log2 fold-change (log2FC) values were calculated for 7,837 detected proteins by comparing each experimental replicate with each replicate of the common *Cre^-/-^* controls and the corresponding Cre-specific no-H_2_O_2_ controls (3 experimental replicates, 2 *Cre^-/-^* control replicates, and 2 no-H_2_O_2_ control replicates, yielding 12 total comparisons per Cre line; Supplementary Table 8).

To reduce background from non-specific streptavidin bead binding and endogenously biotinylated proteins, we employed a two-step statistical and curated filtering approach. First, for each Cre line, the 12 pairwise comparisons (3 experimental replicates x 4 control replicates) were subjected to rank cutoff analysis using the peeling algorithm (peeling.janelia.org)^46^ with a tolerance of 5. Proteins passing in at least 7 of 12 comparisons were retained, yielding 2,866 enriched proteins across all five Cre lines. This permissive statistical threshold was chosen to maximize sensitivity and recover low-abundance surface proteins.

Second, to restore specificity, proteins were filtered based on membrane localization annotation. Proteins not annotated as SL-0112 (cell membrane), SL-0243 (cell surface), KW-0732 (membrane proteins), SL-9906 (membrane protein complexes), SL-9907 (peripheral membrane proteins), SL-0039 (secreted proteins), KW-1003 (cell adhesion), or KW-0964 (extracellular matrix proteins) were excluded as likely false positives, resulting in a final cell surface proteome of 1,172 proteins (Extended Data Fig. 4c)^106^. An UpSet plot was generated (R package: UpSetR) to visualize the overlap and contribution of each Cre-line proteome to this final set of 1,172 IPL-CSP.

A heatmap was generated to visualize the expression patterns of the most representative cell surface proteins. First, known photoreceptor contaminants (Prom1, Gngt1, Glul) were removed from the 1,172 IPL-CSP. Log2FC values relative to common controls were then normalized via a column-wise z-score. The union of the top 50 upregulated proteins from each Cre line was selected; this final protein list was then normalized row-wise to visualize relative expression patterns across the Cre lines. The final heatmap was created using the R package pheatmap^107^ with rows ordered by the Cre line in which each protein showed its maximum z-score.

For protein domain annotation, our curated atlas of 1,172 IPL-CSPs was parsed from the mouse reference proteome (UP000000589) available at UniProtKB and collated into a multi-FASTA file. Then, InterProScan (version 5.76-107, default settings) was used to scan and annotate all protein domain instances recognizable through sequence similarity in our dataset. Pfam database hits were kept for further analysis.

### Fluorescence In Situ Hybridization (FISH) validations

FISH was performed as previously described^108^. Briefly, postnatal day 6 mice were euthanized, and eyes were enucleated. Posterior eyecups containing the retina were dissected and fixed with 4% paraformaldehyde (PFA) for 1 h at 4 °C. Eyecups were washed in PBS, cryoprotected overnight in 30% sucrose solution at 4 °C, embedded in Tissue Freezing Medium (Electron Microscopy Sciences), cryosectioned at 20 µm, and stored at -80 °C until use. Fluorescence in situ probes against *Slc18a3*, *Cartpt*, and *Iglon5* were generated by Molecular Instruments for HCR^TM^ RNA-FISH (v3.0) using the coding sequence regions of NM_021712.3 (*Slc18a3*), NM_013732.7 (*Cartpt*), and NM_001164518.2 (*Iglon5*). Retinal sections were fixed in 4% PFA for 15 min at 4 °C, dehydrated sequentially in 50% EtOH, 70% EtOH, 100% EtOH, and fresh 100% EtOH for five min each at room temperature (RT), and washed two times in 1x PBS. Sections were preincubated with the probe hybridization buffer (Molecular Instruments) for 10 min at 37 °C, then hybridized overnight at 37 °C with the probe solution consisting of 0.4 pmol probe set in the hybridization buffer. Excess probes were removed by 15 min washes at 37°C in 25%, 50%, 75%, and 100% 5x saline-sodium citrate with 0.1% Tween 20 (SSCT) in the probe wash buffer, followed by a 5-min wash in 5 x SSCT at RT. For amplification, sections were incubated in the amplification buffer (Molecular Instruments) for 30 min at RT and then overnight in the amplification buffer containing 6 pmol each of snap-cooled h1 and h2 hairpins (Molecular Instruments). After incubation, slides were washed in 5x SSCT twice for 30 min and once for five min to remove excess hairpins. Sections were counterstained with DAPI (1:1000) in 5x SSCT for 20 min and coverslipped with ProLong Gold Antifade Mountant (Invitrogen).

### Biolistic labeling

The biolistic procedure was adapted from published protocols^109,110^. Specifically, to analyze the localization of Iglon5 with synaptic proteins, 1.0 µm gold particles were coated with pCAG-DIO-mYFP, pCAG-DIO-Iglon5-3xHA (custom-made by GeneCopoeia), and either FU-DIO-PSD95-mCherry-W or pCAG-DIO-mCherry-Gephyrin (generated in house). FU-dio-PSD95-mCherry-W was a gift from Elly Nedivi (Addgene plasmid # 73919; http://n2t.net/addgene:73919)^111^. For biolistic labeling, retinas from P14 ChAT-Cre or P14 *Iglon5^-/-^*;ChAT-Cre mice were dissected in Ames’ medium equilibrated with 95% O_2_/5% CO_2_ for at least 30 min at RT and flat-mounted onto 0.45 µm MCE Membrane Filter paper (Millipore) with ganglion cell side facing up. DNA-coated particles were delivered to the retina flat mounts using a Helios GeneGun at 40 psi (Bio-Rad Laboratories). Retinas were cultured in RGC growth medium overnight^6^, fixed in 4% PFA for 1 hr at room temperature, washed twice for 5 min in 1x PBS, and subjected to whole-mount immunostaining with anti-GFP (Abcam 1:500), anti-dsRed (Rockland 1:1000), and anti-HA tag (Novus 1:500), as described below.

### Immunohistochemistry

Tissue was fixed as described above. Immunostaining was performed as previously described^112^. To validate proximity-labeling efficiency, retinal sections were stained with rabbit anti-HA tag (1:500, Cell Signaling) as the primary antibody, and NeutrAvidin DyLight 650 (1:200, Thermo Fisher) was applied together with donkey anti-rabbit Alexa Fluor 488 secondary antibody (1:1,000, Invitrogen) to assess HA expression and surface biotinylation. For analysis of cell death after proximity labeling, rabbit anti-Cleaved Caspase-3 (1:400, Cell Signaling) and goat anti-HA tag (1:500, Novus Biologicals) were used as primary antibodies, followed by donkey anti-rabbit Alexa Fluor 488 and donkey anti-goat Alexa Fluor 568 secondary antibodies (1:1,000, Invitrogen). For biolistic labeling, retinal flat mounts were stained with chicken anti-GFP (1:500, Abcam), rabbit anti-dsRed (1:1,000, Rockland), and goat anti-HA tag (1:500, Novus Biologicals) as primary antibodies, followed by donkey anti-chicken Alexa Fluor 488, donkey anti-rabbit Alexa Fluor 568, and donkey anti-goat Alexa Fluor 647 secondary antibodies (1:1,000, Invitrogen).

Retinas used for calcium imaging recordings were fixed in 4% PFA for 30 min and stained with either S-opsin (1:500, Rockland) and RFP-594 antibodies (1:1000, Biotium) or S-opsin and CART (1:500, Phoenix Pharmaceuticals) antibodies in PBS containing 5% donkey serum and 0.3% Triton X-100. After primary antibody incubation, retinas were washed four times in PBS and incubated overnight at 4°C in PBS containing 0.3% Triton X-100, donkey anti-goat Alexa Fluor 488 (1:1000, Abcam), and donkey anti-rabbit Alexa Fluor 647 (1:1000, Thermo Fisher).

Retinas used for morphological characterization of *Iglon5*^-/-^ mice were prepared as whole mounts or cross-sections. For whole-mount preparations, two fixation protocols were used: 1) animals were perfused with PBS followed by 4% PFA, and eyes were post-fixed in 4% PFA for 1 hr at room temperature before retinal dissection, or 2) eyes were drop-fixed in 4% PFA for 1 hr on ice, retinas were dissected, and tissue was post-fixed for an additional 30 min at room temperature. Whole-mount retinas were then immunostained as described above for the calcium imaging retinas. For cross-sections, eyes were drop-fixed in 4% PFA for 1 h on ice. Following removal of the lens and cornea, samples were post-fixed for 30 min at room temperature, cryoprotected overnight in 30% sucrose, and embedded in OCT (Fisher Scientific, 23-730-571). Sections (20 µm) were cut using a Histocom Cryostat HM 560 Cryo-Star and incubated overnight at 4 °C in PBS containing 5% donkey serum and 0.3% Triton X-100 in a humidified chamber, followed by incubation with secondary antibodies for 2 hr at room temperature.

All retinal sections and flat mounts were counterstained with DAPI (1:1,000, Invitrogen) before mounting in either ProLong Gold Antifade Mountant or Mowiol. The following primary antibodies were used: goat anti-ChAT (1:250, Chemicon, AB144P), rabbit anti-Calbindin (1:500, Abcam, ab229915), rabbit anti-CART (1:500, Phoenix Pharmaceuticals, H-003–62), guinea pig anti-RBPMS (1:500, Sigma, ABN1376), and rabbit anti-PKCα (1:500, Sigma-Aldrich, P4334). Secondary antibodies included donkey anti-goat Alexa Fluor 647 (1:1000, Invitrogen, A-21447), donkey anti-goat Alexa Fluor 594 (1:1000, Invitrogen, A-32758), donkey anti-goat Alexa Fluor 488 (1:1000, Abcam, ab150129), donkey anti-rabbit Alexa Fluor 488 (1:1000, Invitrogen, A-21206), donkey anti-rabbit Alexa Fluor 647 (1:1000, Invitrogen, A-31573), donkey anti-rabbit Alexa Fluor 594 (1:1000, Invitrogen, A-21207), and goat anti-guinea pig Alexa Fluor 647 (1:1000, Invitrogen, A-21450). Retinas were washed four times in PBS before mounting.

### Proximity ligation assay (PLA)

Fixed and frozen tissue was processed as described above. Cryosections (16 μm) were prepared using a cryostat (Fisher) at −20°C and mounted onto glass slides. PLAs were performed using the Duolink In Situ Red Starter Kit Mouse/Rabbit (Sigma-Aldrich, DUO92101) according to the manufacturer’s instructions with minor modifications. Sections were baked for 30 min at 60°C and washed in 0.1 M PBS for at least 15 min. After washing, sections were incubated in 1× citrate buffer (pH 6.0) for 10 min at 90°C for antigen retrieval. Sections were then washed three times in PBS containing 0.2% Triton X-100 (PBS-T) and blocked with Duolink Blocking Solution for 1 h at 37°C.Sections were incubated overnight at 4°C with rabbit anti-IgLON5 (1:50, antibodies-online, ABIN2176811) paired with one of the following mouse primary antibodies: anti-gephyrin (1:200, Synaptic Systems, 147111), anti-PSD95 (1:200, Cell Signaling Technology, 36233), or anti-VGAT (1:100, Synaptic Systems, 131011).Sections were then incubated with anti-rabbit PLUS and anti-mouse MINUS PLA probes for 1 h at 37°C, followed by two washes in 1× wash buffer A. Sections were incubated with ligation solution containing ligase for 30 min at 37°C, washed twice in 1× wash buffer A, and incubated with amplification solution containing DNA polymerase for 2 h at 37°C. Sections were then washed twice in 1× wash buffer B, followed by a final wash in 0.01× wash buffer B, and mounted with Duolink mounting medium containing DAPI. Images were acquired as described above for IHC, using identical Z-stack settings across all sections, with a step size of 0.5 μm and 10 optical sections per stack. Images were processed using ImageJ. PLA puncta within the inner plexiform layer (IPL) were quantified and normalized to the IPL area (puncta per 100 μm²).

### Image acquisition, processing, and analysis

Images were acquired using an Olympus FluoView FV1000 confocal microscope, a Leica Stellaris 8 confocal microscope equipped with 405, 488, 568, and 647 nm lasers and 40× or 63× oil-immersion objectives, or a Nikon CSU-W1 spinning disk confocal microscope with 10x-40x objectives (CFI Plan Apo λ 10x air, CFI Apo LWD λ S 20x WI, CFI Plan Apo λ 40x WI). Images were collected at a resolution of 1024 × 1024 pixels, with a step size of 0.5 μm and a pinhole setting of 80 μm (Olympus) or 1 Airy unit (Leica). Maximum-intensity projections were generated in ImageJ (NIH). Brightness and contrast were adjusted in Adobe Photoshop CC for all images.

Retinas injected with the Brainbow viruses AAV9-EF1α-BbTagBY and AAV9-EF1α-BbChT for morphological analysis of starburst amacrine cells (SAC) and ON direction-selective ganglion cells (ON-DSGC) were processed in FIJI (National Institutes of Health) using the Simple Neurite Tracer (SNT) plugin^113^. Neurite branches were reconstructed using the semi-automatic tracing workflow implemented in SNT. The resulting reconstructions were used to compute morphological metrics within SNT, including convex hull area and Sholl analysis. To detect varicosities in SAC dendrites, z-stack images were first averaged along the axial dimension. Varicosities were then detected using a custom Python script based on the OpenCV library, which identified contour regions and quantified their size and distribution. Morphological measurements were compared between genotypes using the Wilcoxon rank-sum test (Mann–Whitney). For multiple comparisons, p-values were adjusted using the Bonferroni correction where appropriate.

### AAV-synaptophysin injected SACs puncta and varicosity quantification

For AAV-Synaptophysin intraocular injections^114^, P1 mouse pups were anesthetized by hypothermia. The eye was then gently exposed under a dissecting microscope through an incision made at the site of future eyelid separation. A 10 uL NanoFil microinjection syringe with a beveled 33-gauge needle (World Precision Instruments) was then used to inject approximately 0.5 uL of viral solution into the vitreous at the temporal region below the cornea. Viral solution was prepared as 8 uL pAAV hSyn FLEx mGFP-2A-Synaptophysin-mRuby (Addgene plasmid #71760) at a titer of ≥ 7×10¹² vg/mL with 0.5 uL fluorescein dye. Following viral injection, viral expression was allowed to proceed for 2 weeks prior to retina collection and analysis.

Dendrites were traced in Fiji (NIH) using the SNT plugin on the GFP maximum-intensity projection channel. Within the traced cell, regions above a per-cell threshold were split by watershed and filtered by area, and the path length and radial distance from the soma were calculated using the tracing. The number and area of varicosities (GFP channel) and the number of synaptophysin puncta (RFP channel) were calculated using a custom Python script. Near zone is defined as the inner third of the dendritic radius vs far zone is defined as the rest two thirds of the dendritic radius.

Cable length in each zone was the cable attributed to nodes in that zone. We calculated the radial distributions using 5 µm bins from the soma outward, and densities were calculated using the number of synaptophysin puncta or varicosities divided by cable length in the same bin. Genotypes were compared with a two-sided Wilcoxon rank-sum (Mann–Whitney) test, without correction for multiple comparisons.

Biolistically labeled SACs for IgLON5 colocalization and synapse quantification were also analyzed using FIJI. SACs were traced with the SNT plugin^113^ to generate binary cell fill masks and to measure total cable length. For colocalization analyses, linear images of three individual branches per cell were rendered using the Straighten function in SNT and colocalization indicators were measured using the BIOP implementation of the JACoP plugin^115^. For synapse quantification analyses, whole cell images were thresholded, and gephyrin puncta were quantified using Analyze Particles and normalized to total cable length. Comparisons between genotypes were performed using the Wilcoxon rank-sum test (Mann-Whitney).

Quantification of CART and Thy1-jRGECO1a co-expression was performed by manual cell counting in FIJI using the Cell Counter plugin. Four fields of view (FOVs; 300 × 300 µm each) were analyzed per retina from samples stained for CART and Thy1-jRGECO1a after performing calcium imaging recording.

For mosaic analysis of SACs cells, two images per retina (500 × 500 µm each) were processed using Cellpose^116^ to automatically detect cell contours, followed by manual refinement to ensure accurate segmentation. Cell density and soma diameter were quantified using a custom-written Python script. Voronoi tessellation was used to assess the spatial regularity of the SACs cell mosaic, and Voronoi Domain Regularity Index (VDRI) was defined as ratio of the mean Voronoi domain area to its standard deviation:

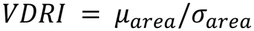

Morphological measurements were compared between genotypes using the Wilcoxon rank-sum test (Mann–Whitney).

### Clustering analysis by integrating scRNA-seq with the IPL-CSP proteomics

All bioinformatics analyses were performed with the Seurat R package (version 5.0.1)^117^. The mouse bipolar cell (BC) single cell RNA-sequencing (scRNA-seq) dataset was obtained from^54^. Data pre-processing and quality control filtering were not changed from the original source. Cell type annotations were also retained from the original source and were used to remove rod bipolar cells for all downstream analyses. The remaining cone bipolar cells (CBCs) were processed using the standard Seurat pipeline. The mouse retinal ganglion cell (RGC) scRNA-seq dataset was obtained from^55^. Cells from orig.ident = p5RGC10x, p5RGC14, p5RGC15, and p5RGC16, corresponding to cells profiled on the 10x Genomics platform or to replicates with relatively low gene and transcript counts, were filtered out for all downstream analyses. Cell type annotation was performed by label transfer (Seurat) using an adult RGC dataset^38^ as the reference. FindTransferAnchors() and TransferData() were run using dims = 1:90. After label transfer, all original cell types except type “39_Novel” were mapped in the query P5 dataset. Highly variable genes (HVGs) from the CBC and RGC datasets were derived using the Seurat FindVariableFeatures function with default parameters (variance-stabilizing transformation method, with the top 2,000 high variance genes used for clustering). The Surface Protein Expression Matrix for each dataset was obtained using the subset function (Seurat) with the features argument set to include only the 1,172 IPL-CSP derived from the iPEEL quantitative proteomics analysis. The reduced datasets were normalized using the NormalizeData function, and highly variable genes (from the FindVariableFeatures function) were scaled using ScaleData. Principal component analysis (PCA) and Harmony batch correction^118^ were run, and clusters were generated and visualized using the RunUMAP, FindNeighbors, and FindClusters functions.

Clustering performance using the 1,172 IPL-CSP gene set was compared to clustering performance using a random set of equal size of other cell surface, extracellular, and secreted proteins present in the complete scRNA-seq datasets. Random gene sets were obtained by first selecting all the genes in the original dataset that are annotated as either: SL-0112 (cell membrane), SL-0243 (cell surface), KW-0732 (membrane proteins), SL-9906 (membrane protein complexes), SL-9907 (peripheral membrane proteins), SL-0039 (secreted proteins), KW-1003 (cell adhesion), or KW-0964 (extracellular matrix proteins) in the Uniprot database. The 1,172 IPL-CSP genes were removed from this list, and the base R function “sample” was used to obtain 30 different sets of random surface proteins. The same dimensionality reduction and clustering procedure was performed for each random gene set at resolutions = 0.3, 0.5, 0.7, 0.9, 1.1, 1.3, and 1.5. Clustering purity was evaluated by comparing predicted cluster assignments to reference cell type labels. Mean cluster purity was calculated as the average of individual cluster purities, defined as the proportion of the most abundant cell type within each cluster. The IPL-CSP gene set clustering performance was compared to clustering performance using the 30 random gene sets across each resolution. Adjusted Rand index (ARI) and normalized mutual information (NMI) values were then calculated using the aricode R package^119^. The same analyses were also performed for dimensionality reduction, clustering, and clustering performance evaluation using the further reduced module gene datasets; gene set sizes were 248 for CBCs and 351 for RGCs.

### Co-expression module analysis

Co-expression modules were obtained using the hdWGCNA R package^61^. The reduced datasets were prepared for WGCNA using SetupforWGCNA, with gene_select set to “variable” and the fraction of cells that a gene needs to be expressed in to be included set to 0.02. Metacells were generated for CBCs using MetacellsByGroups with k = 20, max_shared = 15, and min_cells = 25. The RGC metacells were generated with k = 10, max_shared = 20, and min_cells = 15. The coexpression networks were generated using ConstructNetwork with deepSplit = 4 and minModuleSize = 10, and eigengene-based connectivity (kME) was calculated using ModuleConnectivity. Module-trait correlation heatmaps were generated using the ModuleTraitCorrelation function and pheatmap library^120^ for visualization.

### STRING-db network visualization

Candidate proteins within the direction selective circuit were gathered from iPEEL data and co-expression modules. For the iPEEL data, log2FC values between experimental ChATCre and experimental Fezf1Cre versus the Common Controls were converted to z-scores, and proteins with z-score > 2.5 were retained. For the co-expression modules, modules containing known direction selective markers (Cdh8 and Cdh9 for CBCs, Cdh6, Mmp17, Cbln4, and Robo1 for RGCs) and that were correlated with S2/S4 traits were retained. Together, these resulted in 210 unique candidate proteins. Protein-protein interaction networks were constructed using the STRING database^68^ and visualized using Cytoscape (v3.10.4)^121^. Weighted STRING scores above 0.4 were used for Markov clustering with inflation value = 2.7, and functional enrichment annotation terms were identified for select clusters.

### Intraocular viral injection

For intraocular viral-mediated gene transfer, 6 to 11 week old mice were anesthetized with ketamine/xylazine through intraperitoneal injection. A 30-gauge needle was used to make a hole in the mouse eye, below the cornea in the temporal region. Approximately 1 μl of vitreous was withdrawn from the eye, and 1 μl of the appropriate viral solution was injected into the intraocular area using a Hamilton syringe with a 33-gauge blunt-ended needle. For the SACs morphology reconstruction experiments, the following two viruses were simultaneously injected at a titer of ∼1 × 10^13^ genome copies per ml: AAV9-EF1a-BbTagBY (Addgene plasmid #45185) and AAV9-EF1a-BbChT (Addgene plasmid #45186). For SAC calcium imaging experiments, ChAT-IRES-Cre mice were injected with AAV2-CAG.Flex.NES-jRGECO1a.WPRE.SV40 (Addgene plasmid #100852) at a titer of ∼1 × 10^13^ genome copies per ml. Following injection, viral expression was allowed to proceed for 3 weeks before experimental use.

### In-vitro electrophysiology

Whole-cell patch clamp recordings were made from YFP labeled ON SACs in ChAT-IRES-Cre;Ai32;Iglon5 WT and KO mice. Briefly, eyes were enucleated and retina was dissected in room temperature oxygenated Ames medium (Sigma) in light conditions. Dark adaptation was not required because photoreceptor-driven retinal signaling was pharmacologically blocked during recordings, and SACs were activated directly via ChR2. After dissection, retinas were incubated in Ames medium at room temperature. After 15 – 30 min, one retina was transferred to the recording chamber and superfused with Ames medium containing 20 µM CNQX, 5 µM L-AP4 and 10 µM UBP 310 at a rate of 3 ml/min. Glass pipettes (5 – 7 MΩ) were filled with a solution containing (in mM): 110 CsMetSO3, 30 CsCl, 10 HEPES, 0.5 EGTA, 2 MgATP, 0.3 NaGTP, 2

MgCl2, 5 QX-314, 14.6 Sucrose (pH 7.3 adjusted with CsOH) and 0.2% biocytin (w/v). Fluorescent neurons were recorded in voltage clamp mode on an LNScope microscope (Luigs & Neumann) using a Multiclamp 700B amplifier connected to a 1550B digitizer (Molecular Devices). Electrical signals were acquired at 20 – 50 kHz and filtered at 4 kHz.

To measure light-evoked inhibitory postsynaptic currents (IPSCs), blue light was emitted from a pE-300 LED light source (CoolLED, Andover, UK) through the objective at 10 – 20 mW/cm2. To measure presynaptic excitability, light duration was progressively increased from 0.02 – 0.6 ms (0.02 ms increment). Peak IPSC amplitude was defined as the maximum of the baseline-corrected current in a 100 ms search window starting at stimulus onset, and peak latency as the time from stimulus onset to that peak.

GABAergic release properties were studied by applying 10 Hz light stimulation 3s (1 ms pulse durations, 20 s inter-sweep interval) which depleted IPSC amplitudes to a steady-state. To calculate readily-releasable pool (RRP) size and release probability (Pr) using cumulative IPSC amplitudes, linear regression analysis was performed for the last five points (stimuli 26 – 30). The intersection of the line with the x-axis was considered the RRP size and replenishment rate was determined as the slope of the line. Pr was calculated by dividing IPSC1 amplitude by the RRP size. In the last recording of each retina, 20 µM bicuculline methiodide was applied to confirm GABAA receptors as the mediator of the light-evoked IPSCs. Access resistance was monitored throughout all recordings and recordings with access resistances exceeding 20MΩ were excluded.

### Ex-vivo Calcium Imaging

Calcium imaging retina experiments were performed as previously described^74^. Briefly, mice were dark-adapted for at least 1 hour before performing calcium imaging experiments. Mice retinas were then extracted under far-red light in oxygenated Ames medium (Sigma) with constant oxygenation (95% O2, 5% CO2) and stored separately for left and right eyes. Four incisions were made to flat mount the retinas on an 18 mm glass coverslip (VWR 631-0153) with photoreceptors facing down. Retinas were held down with a filter paper (Merck, GSWP01300) with a 2.5 x 2.5 mm imaging window. Retinas were then placed in a 32 °C heated perfusion chamber with perfusion speed between 5-6 mL/min in a custom-built fluorescent microscope as controlled by custom-built LabVIEW software (National Instruments). Retinas were recovered for 15-30 min, and 1 to 3 fields of view (FOV) were acquired for each retina.

### Visual stimuli

As previously described^74^, visual stimuli were presented and designed with a modified Texas Instruments DLPLCR4500EVM DPL projector and focused on the photoreceptor layer (frame rate of 60 Hz, magnification of 2.5 μm per pixel, total area of 3.2 mm × 2 mm). Instead of the blue projector light, a high-power UV LED (ProLight 1 W UV LED, peak 405 nm) was used to activate S-opsin cones. All stimuli were designed using Matlab and Psychtoolbox (version 3). Direction-selective responses were obtained by randomly presenting a moving bar stimulus oriented in 8 directions (every 45 °) where each was repeated 4 times. Each bar consisted of a bright rectangular shape (1 × 4.500 mm) moving at 500 μm/s with a bar retention time of 2 s to account for slow calcium responses. A ‘chirp’ stimulus was used to cluster ganglion cells by functional type as in^79^. The ‘chirp’ stimulus consisted of a 1-s bright step increasing in amplitude (0 to 127 over 8 s) and increasing in frequency (0 to 8 Hz over 8 s); this stimulus was repeated for six trials. A shifting spatiotemporal white noise checkerboard stimulus (UV and green) presented using a binary pseudorandom sequence was used to acquire receptive field (RF) measurements. White noise stimuli were presented for 15 min with a 6 Hz refresh rate. The presented checker size was 100 × 100 μm and the grid was shifted after every frame by random multiples of 10 μm in both x axis and y axis. To assess the speed dependency of direction selectivity, a square-wave grating (spatial frequency 0.12 cycles/°) was presented moving in 12 directions (30° steps) at four speeds: 125, 250, 500 and 1000 µm/s (4.2, 8.3, 16.7 and 33.3°/s). Each trial consisted of 5 s of stationary gratings followed by 4 s of motion. Each direction–speed combination was repeated 4 times. Gratings had 100% contrast and were presented full-field.

### Pharmacological manipulation of inhibition

To assess the contribution of GABA_A_ receptor-mediated inhibition to receptive field properties in wild-type mice, ex vivo calcium imaging responses to moving bars and spatiotemporal white noise were recorded before and after bath application of gabazine (SR95531, Tocris, 15 µM) for 15–20 min in oxygenated Ames’ medium. Retinas were superfused at approximately 7 mL/min, and one field of view per retina was recorded, allowing comparison of the same cells before and after treatment.

### Preprocessing of calcium imaging data

Regions of interest (ROIs) were detected automatically from raw calcium movies using Suite2p with default parameters^122^. Using a custom-written MATLAB script, fluorescence signals (F) were detrended by computing ΔF/F, with the baseline fluorescence (F₀) defined as the 8th percentile of values within a 20 s sliding window centered on each time point.

### Detection of direction-selective cells

Direction-selective cells were automatically detected using a MATLAB script that sets a threshold for the direction selectivity index (DSI). To compute the DSI, responses were normalized by taking the mean across trials and the maximum across time for each direction. For the grating stimulus, only the moving period (4 s) was considered, excluding the stationary period. For the grating experiment, DSI and preferred direction were computed separately for each speed and neurons were subsequently selected using the 250 µm/s speed as a reference (all comparison use neurons direction selective for thus selected speed). A vector sum across stimulus directions was computed for each neuron to determine its preferred direction as follows

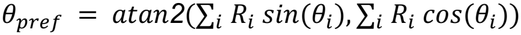

where *R_i_* is the response amplitude in each i direction and *θ_i_* the stimulus direction. The opposite (null) direction was defined as 180 ° away.

The exact DSI value was then calculated as:

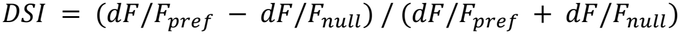

Where dF/F_pref_ and dF/F_null_ are the responses of the cell in the preferred direction and in the null direction respectively, as defined by the vector sum. Statistical significance of the computed DSI was assessed via permutation tests (n = 1000) in which stimulus directions were shuffled across trials to generate a null distribution. Only cells that resulted in a p-value < 0.05 and a DSI > 0.3 were considered as direction-selective cells.

For the classification of ON-OFF and ON DSGCs, a custom MATLAB script was developed to provide a graphical user interface (GUI) that sequentially displayed all identified cells. For each cell above the DSI > 0.3 criterion, the interface showed the 8-directional ΔF/F₀ trace, and the trial-averaged ΔF/F₀ responses to moving bar stimuli. Cells were categorized as ON–OFF when both stimulus onset and offset elicited clear ΔF/F₀ peaks, whereas cells were categorized as ON when a response peak was observed only at stimulus onset.

### Retina alignment

To align direction-selective responses and recorded data, maximal projection images of the recorded FOV were manually stitched to the whole-retina image using both the retina vasculature and axon projections. Retinas were rotated and oriented in accordance with the S-Opsin staining. Coordinates of cells from each retina were translated using a custom-made Matlab script so that the optic nerve defines the origin of the coordinate system (0,0), and the axes correspond to anatomical directions. Left-eye retinas were flipped along the nasal–temporal axis so that nasal and temporal directions are consistent across retinas. All preferred-direction arrows were rotated by the same transformation, so that directions and RF positions are expressed in this common optic-nerve–centered, anatomically oriented coordinate system. Cells were then clustered by preferred direction using the k-means algorithm (k=4), and the resulting clusters were assigned to cardinal directions (nasal, dorsal, temporal, ventral). Wildtype and *Iglon5*^-/-^ cells were classified independently using the same cardinal directions. To test whether DSI differed between genotypes within each cardinal class, we compared the average DSI difference across conditions (wildtype - *Iglon5*^-/-^) using repeated matched subsampling to the smaller group size (without replacement; mean across 1000 draws) and assessed significance with permutation tests (10,000 iterations) which shuffled genotypes labels within each class.

### Clustering RGCs into functional types

To obtain clusters of functional cell types, we used average responses to repeated chirp (full-field flash) stimuli. Functional clusters were defined using the Gaussian mixture models (GMM) procedure^79^. Briefly, traces were baseline-subtracted and normalized to unit maximum. Noisy responses were excluded using a quality index (QI), defined as the variance across time of the trial-averaged response divided by the mean across time of the trial-wise variance, computed over trials 2–6:

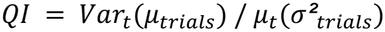

traces with QI < 0.45 were excluded.

The retained traces were reduced in dimension by PCA (up to 20 components; the number of components retained was required to explain >95% of the variance). GMMs with diagonal covariance were fitted for increasing numbers of clusters, and the number of clusters was chosen from the elbow of the Bayesian information criterion (BIC) curve. For the *Iglon5*^-/-^ comparison, we identified 14 clusters. Wild-type and knockout datasets were concatenated and clustered together; cells were then assigned back to wild-type or knockout for downstream analysis using their identity tag.

### Receptive field estimation and parameterization

RFs were estimated using calcium-triggered averaging^74^. For each neuron, the spatiotemporal RF at latency *τ* was computed from the deconvolved calcium responses and the UV white noise stimulus as the calcium-triggered average, including a correction term to account for residual stimulus correlations and slow fluorescence bleaching. RFs were normalized to the range [-1, 1] by subtracting the mean RF value at negative latencies (*τ* < 0) and dividing by the maximum absolute RF amplitude. The RF center was defined as the pixel with the maximum variance across time. Each RF was then cropped to a 1 mm × 1 mm region centered on this pixel. Signal-to-noise ratio (SNR) was defined as the peak-to-noise ratio, where noise was estimated from RF regions located more than 0.5 mm from the RF center. Only RFs with peak SNR greater than 15 dB were included in subsequent analyses. RF latency was defined as the time point at which the spatial variance of the RF was maximal.

From all RFs, DSGCs were identified based on their DSI and statistical significance (DSI > 0.3, P < 0.05) in response to the moving bar stimulus. The same SNR threshold (15 dB) was applied to DSGCs before further analysis of RF structure. To visualize population RF structure, spatial RFs from individual DSGCs were aligned according to their preferred direction (PD). Each RF was rotated so that the preferred direction was aligned to a common axis. RFs with opposite polarity were inverted so that all centers had the same polarity. The aligned RFs were then averaged across cells to obtain the mean spatial RF.

For each DSGC, a one-dimensional RF profile along the preferred-direction axis was computed by averaging the spatial RF along the axis orthogonal to the preferred direction. Relative surround intensities in the preferred-direction (PD) and null-direction (ND) halves were defined as the 95th percentile of the RF profile in each respective half. These values were used to compute a surround asymmetry index:

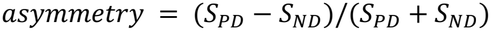

Where *S_PD_* and *S_ND_* are the relative surround intensities in the preferred and null directions, respectively.

To quantify RF center size and relative surround strength, spatial RFs were parameterized using a difference-of-Gaussians model consisting of two two-dimensional Gaussian components (G1 + G2). The model was fitted to the spatial RF obtained by taking the median RF over a short temporal window around the latency of maximum variance. Center and surround regions were defined from the fitted Gaussian components. Center size was computed as the number of pixels belonging to the center region and converted to area (mm²). Relative surround strength was calculated as the ratio between the summed absolute RF values in the surround and those in the center (surround/center ratio).

### Quantification and statistical analysis

Group data are reported as mean ± SD unless stated otherwise. Statistical analyses were performed in MATLAB (calcium imaging) and Python (morphology).

For calcium imaging, multiple cells were recorded per retina and/or field of view (FOV), therefore, genotype effects were tested using linear mixed-effects models in MATLAB (*fitlme,* maximum-likelihood) with genotype (and other predictors as indicated) as fixed effects and a random intercept for the recording unit (retina or FOV) to account for within-preparation clustering. DSI was modeled as *DSI* ∼ *Genotype* + (*1*|*Retina_ID_*). Gain–DSI coupling was tested as *Gain* ∼ *DSI* ∗ *Genotype* + (*1*|*Retina_ID_*). RF center size and surround/center ratio were modeled as *Outcome* ∼ *Genotype* + (*1*|*FOV_ID_*). PD and ND surround intensities were modeled as *Surround Intensity* ∼ *Genotype* ∗ *Direction* + (*1*|*FOV_ID_*) + (*1*|*Cell_ID_*), where Cell_ID_ accounts for paired PD/ND measurements within the same cell. DSI distributions were additionally compared using a two-sample Kolmogorov–Smirnov test.

## Acknowledgments

We thank T. Xu and R. Cai for helping to initiate the iPEEL labeling; N. Tian for sharing the Jam-B-CreER mouse line; and J.R. Sanes for comments on the manuscript. This research was supported by the Scientific Service Units of ISTA through resources provided by the Lab Support Facility, the Imaging and Optics Facility, the Machine Shop Unit, and the Preclinical Facility, especially Freyja Langer.

## Author contributions

Conceptualization: M.C., E.Q., M.J., and Y.R.P.; Investigation: M.C., E.Q., S.S., T.M., M.L., J.S., P.K., J.G., D.I., N.C., H.S., S.I., J.W., M.J., and Y.R.P.; Methodology: M.C., E.Q., P.K., D.G., J.S., M.L., J.G., S.A.S., J.L., L.L., J.W., M.J., and Y.R.P.; Visualization: M.C., E.Q., T.M., M.J., and Y.R.P.; Writing & editing: M.C., E.Q., J.S., T.M., M.J., and Y.R.P.

## Data, code, and materials availability

All raw proteomics and MS datasets have been deposited to MassIVE. Processed MS data are available as Supplementary Table 7 and 8. The following published scRNA-seq data are used in this study: GSE81905 (CBCs), GSE185671 (RGCs), and GSE149715 (ACs). All scripts for clustering cell types by integrating proteomic and transcriptomic data are available at https://github.com/PengYRLab/IPLproteomics. Scripts for retina calcium imaging analysis and patch clamp data analysis are available at https://github.com/joesch-lab/iglon5-retina-analysis. All analysis objects have been deposited on Zenodo (10.5281/zenodo.24910447). Materials are available upon request to.

## Extended Data Figures

**Extended Data Fig. 1:**
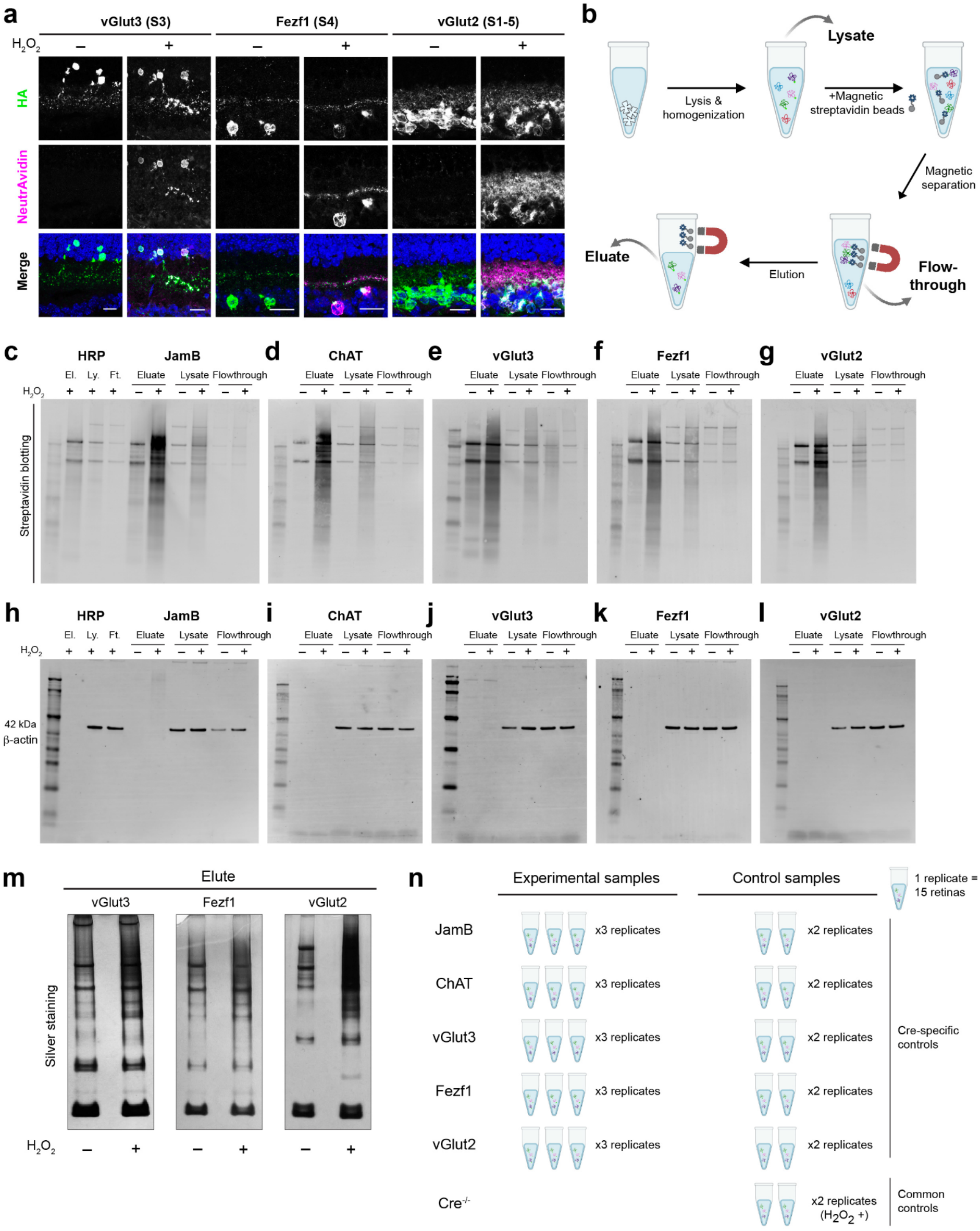
Immunohistological and biochemical validations. **a,** HA (green) and NeutrAvidin (magenta) staining in vGlut3-Cre, Fezf1-Cre, and vGlut2-Cre lines crossed into the Cre-iPEEL mice, verifying cell type-specific expression of HA-tagged HRP and robust surface biotinylation of targeted cells only after H_2_O_2_ treatment (H_2_O_2_ +). Although the Vglut3-Cre line shows stronger HA than NeutrAvidin signal, NeutrAvidin labeling remains confined to the expected cell type and sublamina. Scale bar, 20 μm. **b,** Schematic of the protein extraction and bead enrichment procedure. **c-g,** Streptavidin blots of post-enrichment bead eluates (El.), whole-retina lysates (Ly.), and post-enrichment flowthrough (Ft.) from all samples. JamB-Cre and ChAT-Cre results are also shown in Fig. 1e. **h-l,** β-actin immunoblots of post-enrichment bead eluates, whole-retina lysates, and post-enrichment flowthrough from all samples. JamB-Cre and ChAT-Cre results are also shown in Fig. 1e. **m,** Silver staining of post-enrichment bead eluates from vGlut3-, Fezf1, and vGlut2 samples. **n,** Schematic overview of all experimental and control samples.

**Extended Data Fig. 2:**
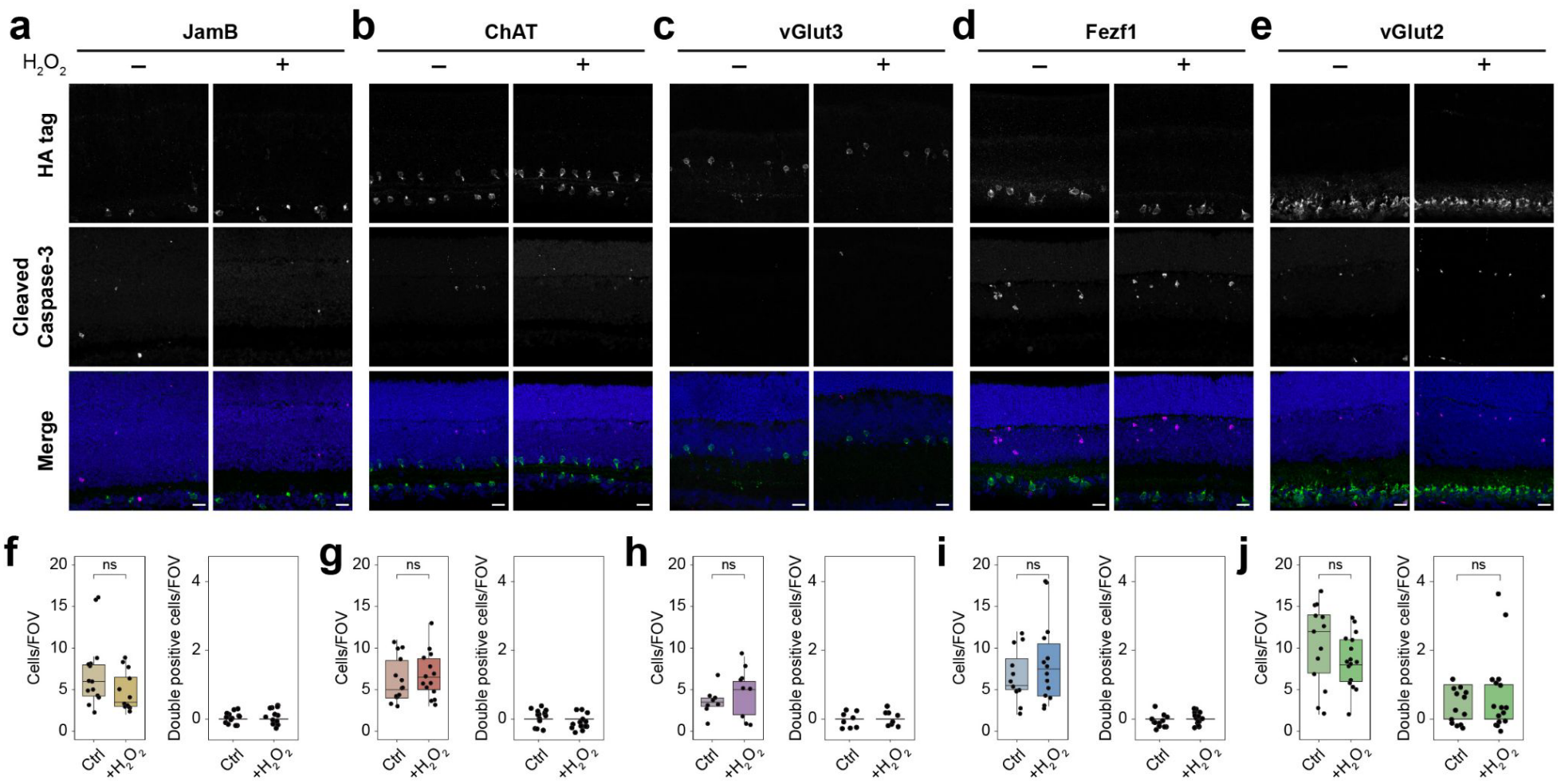
iPEEL labeling does not induce cell death. **a-e,** Representative images of activated Caspase-3 (magenta) and HA (green) immunostaining in control (H_2_O_2_ –) and experimental (H_2_O_2_ +) retinas from JamB-Cre (**a**), ChAT-Cre (**b**), vGlut3-Cre (**c**), Fezf1-Cre (**d**), and vGlut2-Cre (**e**) retinas. Scale bars, 20 μm. **f-j,** Quantification of activated Caspase-3-positive cells and caspase-3, HA double-positive cells in JamB-Cre (**f**), ChAT-Cre (**g**), vGlut3-Cre (**h**), Fezf1-Cre (**i**), and vGlut2-Cre (**j**). n = 5-10 FOV; unpaired t-test; n.s., *P* > 0.05.

**Extended Data Fig. 3:**
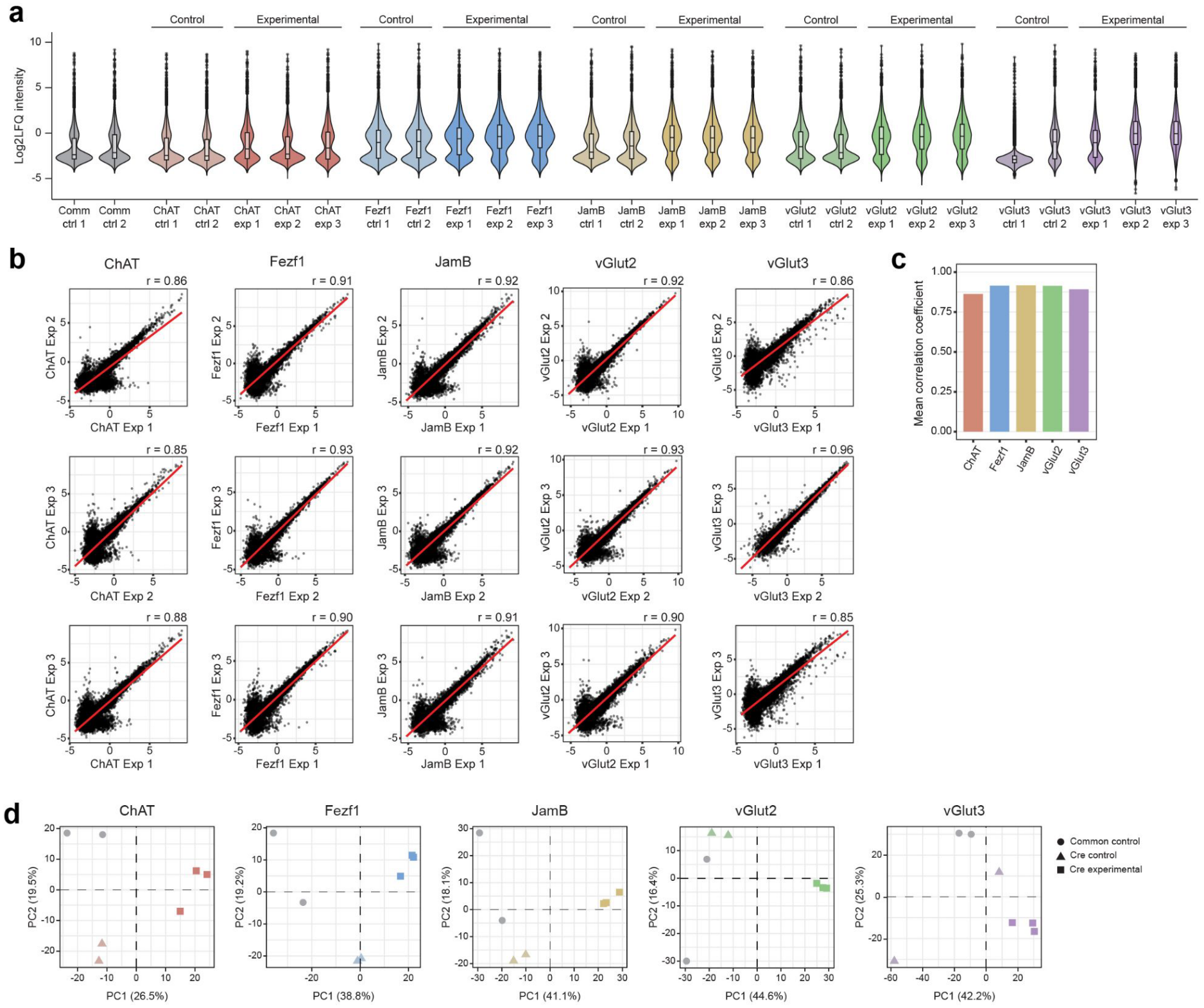
Quality control of MS data. **a,** Distribution of label free quantification (LFQ) intensities across all experimental and control replicates for each Cre line. **b,** Pairwise comparisons of LFQ intensities between experimental replicates. Red lines indicate linear regression fits. **c,** Mean Pearson’s correlation coefficients for protein LFQ intensities between experimental replicates for each Cre line. **d,** PCA of all detected proteins (7,837 proteins) separating experimental replicates from both common and Cre-specific controls for each Cre line.

**Extended Data Fig. 4:**
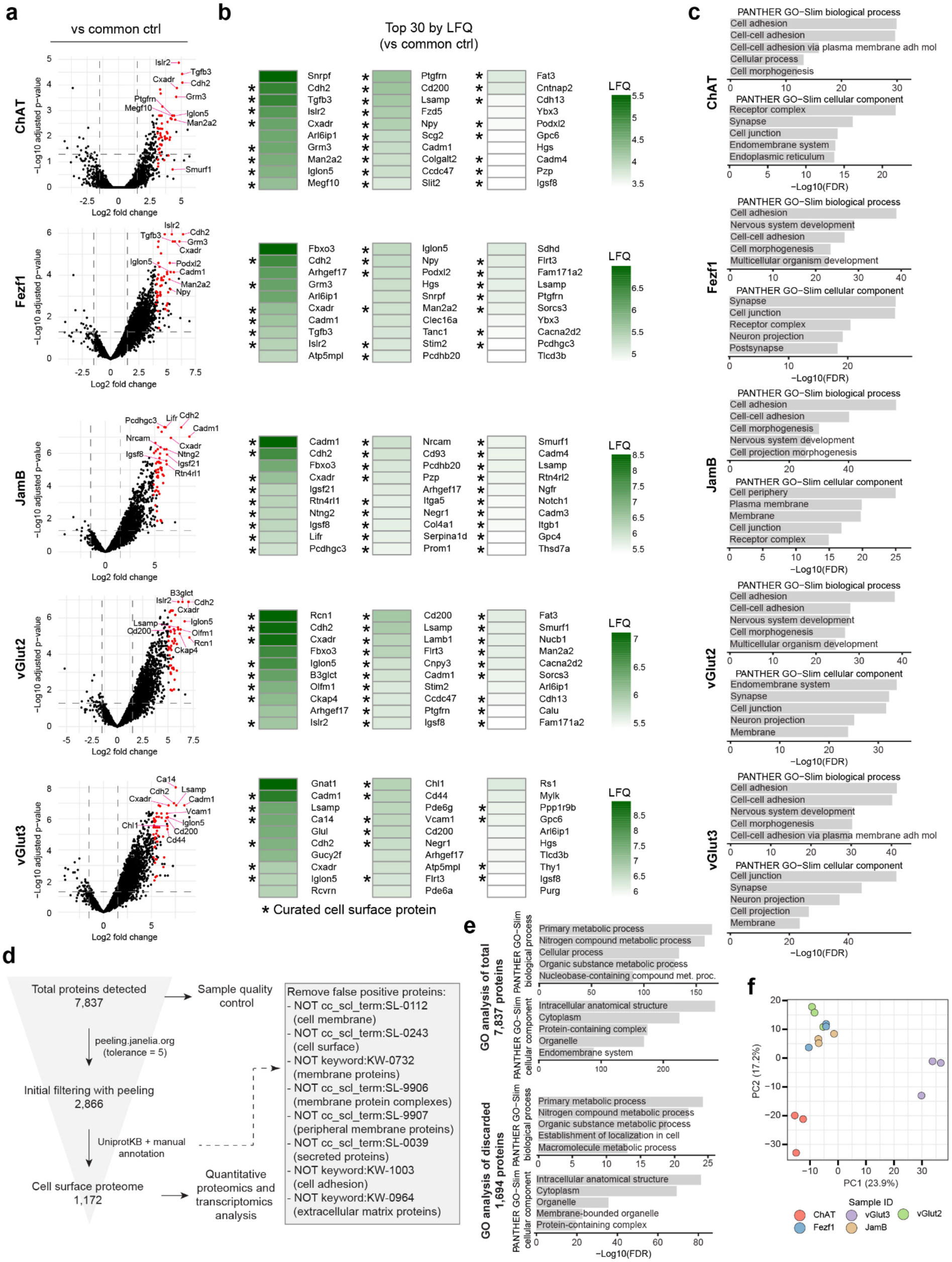
Filtering and processing proteomics data to define the IPL-CSP set. **a,** Volcano plots showing proteins enriched in the experimental samples relative to common (Cre^-/-^) controls. The top 50 IPL-CSPs (by log2FC) are shown in red, and the top 10 enriched membrane proteins are labeled. **b,** Heatmaps showing LFQ intensities of the top 30 proteins enriched in each experimental Cre sample compared to common controls. Asterisks mark cell surface proteins. **c,** GO analysis of the protein sets selected by PEELing, showing enrichment of membrane and cell-surface terms in each Cre line. **d,** Schematic of the workflow used to define the IPL-CSP atlas. A total of 7,837 detected proteins were first filtered using the peeling algorithm. Residual false positives were then removed by UniProt and manual annotation, yielding 1,172 final IPL-CSPs for downstream analysis. **e,** GO analysis of the total 7,837 proteins (top) and the 1,694 proteins removed from the manual annotation step (bottom) for biological process and cellular component, showing enrichment of intracellular contaminants before filtering and among the removed false-positive proteins. **f,** PCA of experimental replicates using all 7,837 proteins. Incomplete segregation of Cre lines highlights the need for filtering to define cell-type-specific CSPs.

**Extended Data Fig. 5:**
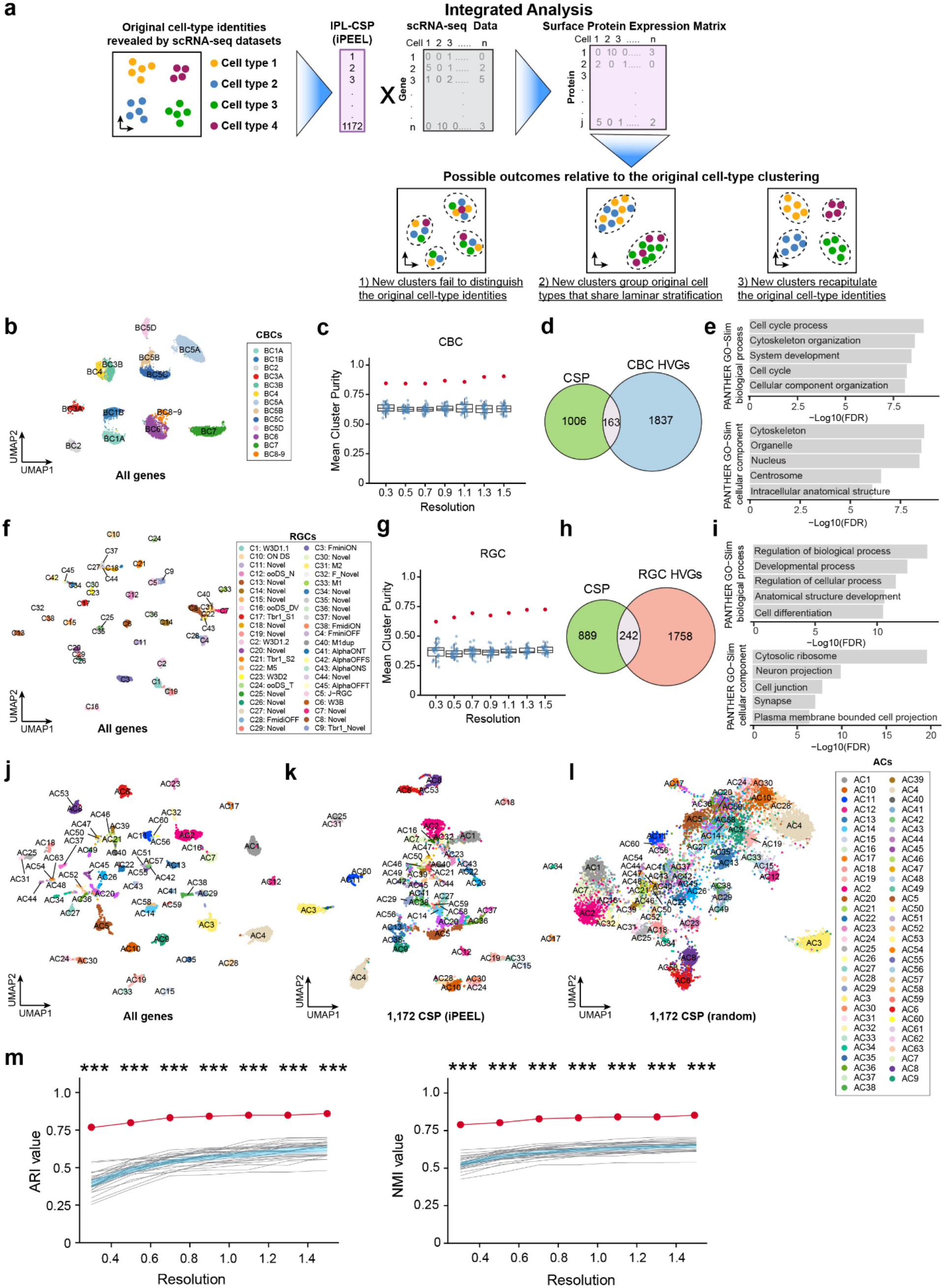
Cell-type clustering using IPL-CSPs. **a,** Schematic overview of the integrated analysis workflow comparing IPL-CSP clustering results to original cell-type identities from published scRNA-seq datasets, with three possible outcomes: failure to distinguish cell types, grouping of functionally related cell types, or recapitulation of original cell-type identities. **b,** UMAP of CBCs clustered using the full gene set from the published dataset^54^. **c,** Mean cluster purity (fraction of cells in a cluster sharing the majority cell-type label of their cluster) across clustering resolutions for CBC datasets using the IPL-CSP gene set (red) or 30 random sets (gray; the same random sets as Fig. 2d). **d,** Venn diagram showing minimal overlap between IPL-CSPs and the top 2,000 HVGs from the CBC scRNA-seq dataset. **e,** GO analysis of the 1,837 HVGs not shared with the IPL-CSP set. **f,** UMAP of RGCs clustered using the full gene set from the published dataset^55^. **g,** Mean cluster purity for RGC datasets using the IPL-CSP gene set (red) or 30 random sets (gray; the same random sets as Fig. 2g). **h,** Venn diagram showing minimal overlap between IPL-CSPs and the top 2,000 HVGs from the RGC scRNA-seq dataset. **i,** GO analysis of the 1,758 HVGs not shared with the IPL-CSP set. **j,** UMAP of ACs clustered using the full gene set from the published dataset^123^. **k, l,** AC type clustering was retained when using the IPL-CSP (**k**) but was lost when using a random CSP set (**l**). **m,** ARI and NMI evaluation of AC clustering performance using the IPL-CSP gene set (red line) or 30 random sets (gray lines; blue, mean 95% CI). One-sample *t* test with Benjamini-Hochberg correction; *** *P* < 0.001.

**Extended Data Fig. 6:**
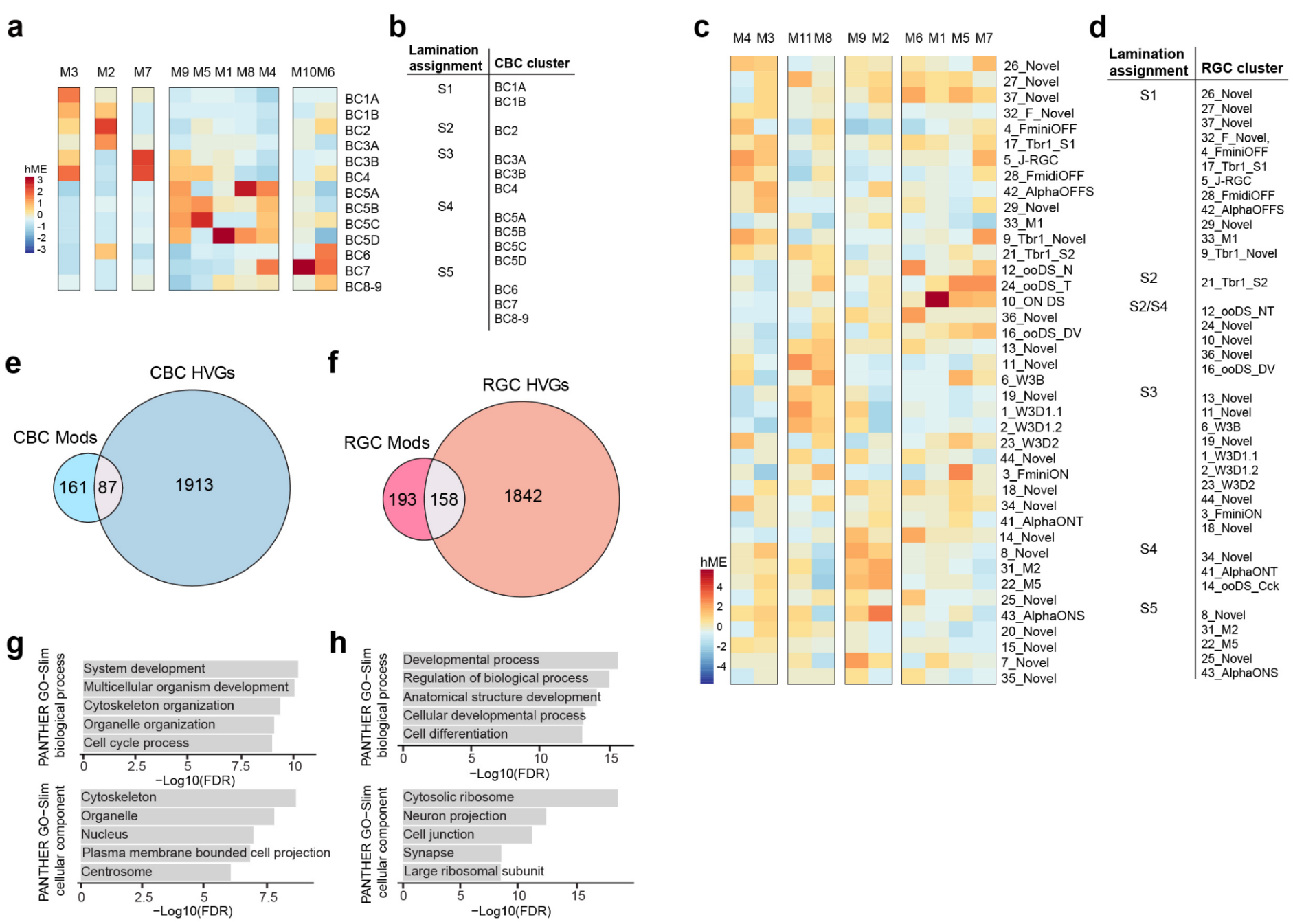
Identification of co-expression gene modules. **a,** Heatmap of harmonized module eigengene (hME) values showing cell type-specific enrichment of each CBC module. **b,** Table of the lamination assignments for each CBC type, used for module-trait correlation analysis in Fig. 2h. **c,** Heatmap of hME values showing cell type-specific expression patterns for each RGC module. **d,** Table of the lamination assignments for each RGC type, used for module-trait correlation analysis in Fig. 2i. **e, f,** Venn diagrams showing minimal overlap between CBC module genes and the top 2,000 HVGs from the CBC scRNA-seq dataset (**e**) or between RGC module genes and the top 2,000 HVGs from the RGC scRNA-seq dataset (**f**). **g, h,** GO analysis of 1,913 CBC HVGs not shared with module genes (**g**) and 1,842 non-overlapping RGC HVGs (**h**).

**Extended Data Fig. 7:**
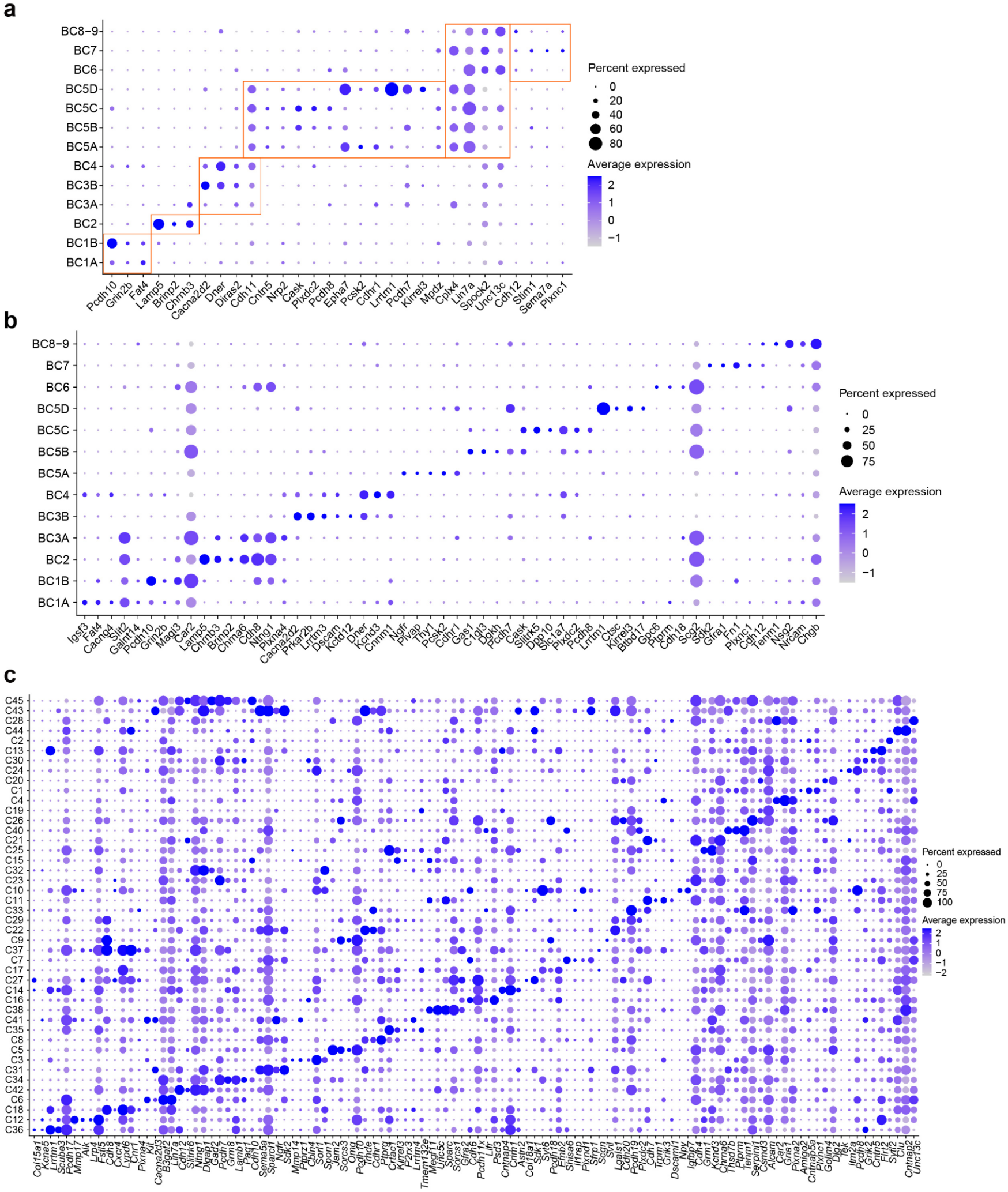
Cell-type-specific expression of module CSPs. **a,** Dot plot showing expression of selected CBC module genes shared among CBC types with similar axonal targeting (orange boxes). **b,** Dot plot showing expression of top five differential expression (DE) CBC module genes across CBC types. **c,** Dot plot showing expression of top five DE RGC module genes across RGC types.

**Extended Data Fig. 8:**
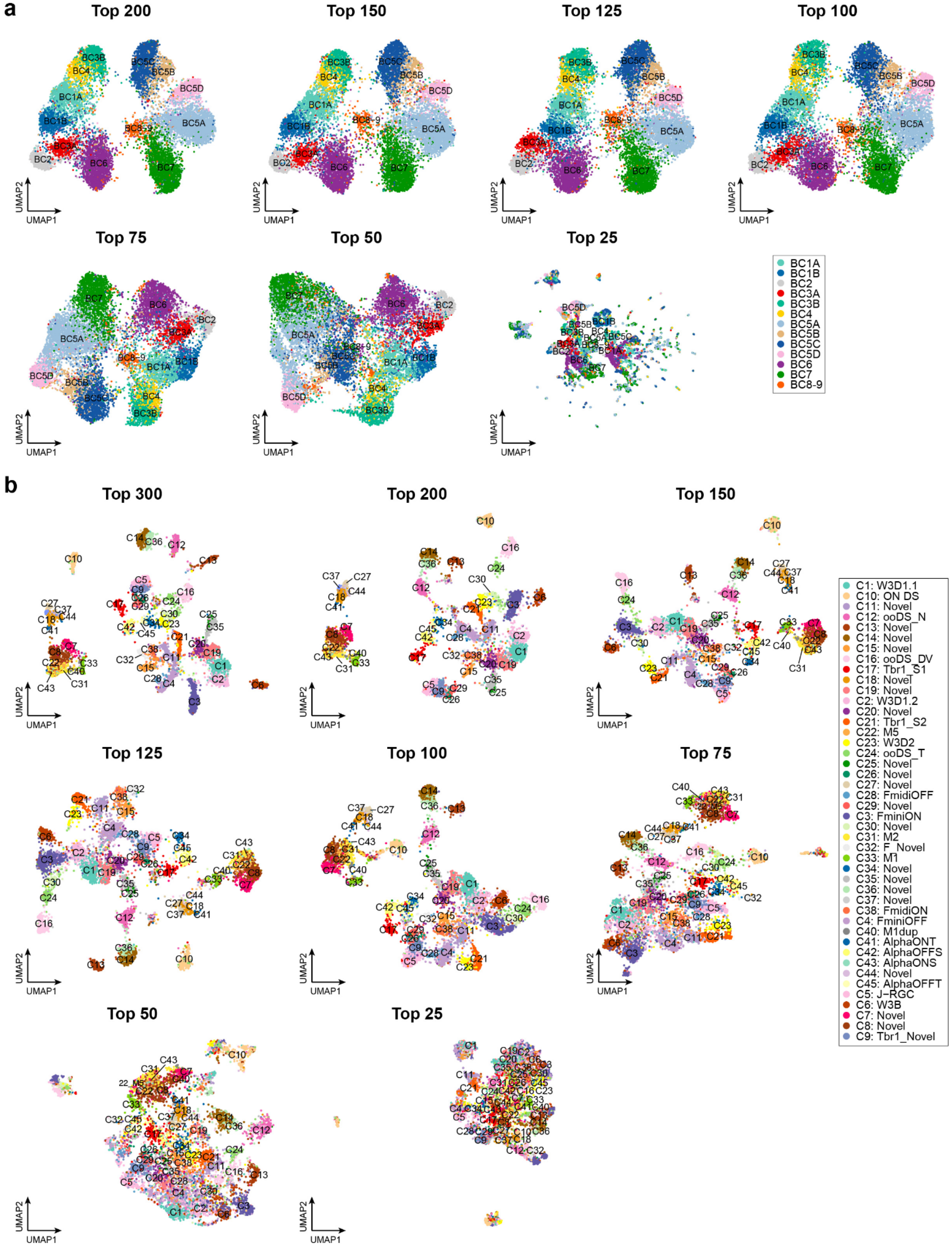
Cell-type clustering with reduced module gene sets. **a,** UMAPs of CBCs clustered using the top 200, 150, 125, 100, 75, 50, or 25 CBC module genes ranked by variance (related to Fig. 2p). UMAP of top 100 CSPs was shown in Fig. 2q. **b,** UMAPs of RGCs clustered using the top 300, 200, 150, 125, 100, 75, 50, or 25 RGC module genes ranked by variance (related to Fig. 2r). UMAP of top 150 CSPs was shown in Fig. 2s.

**Extended Data Fig. 9:**
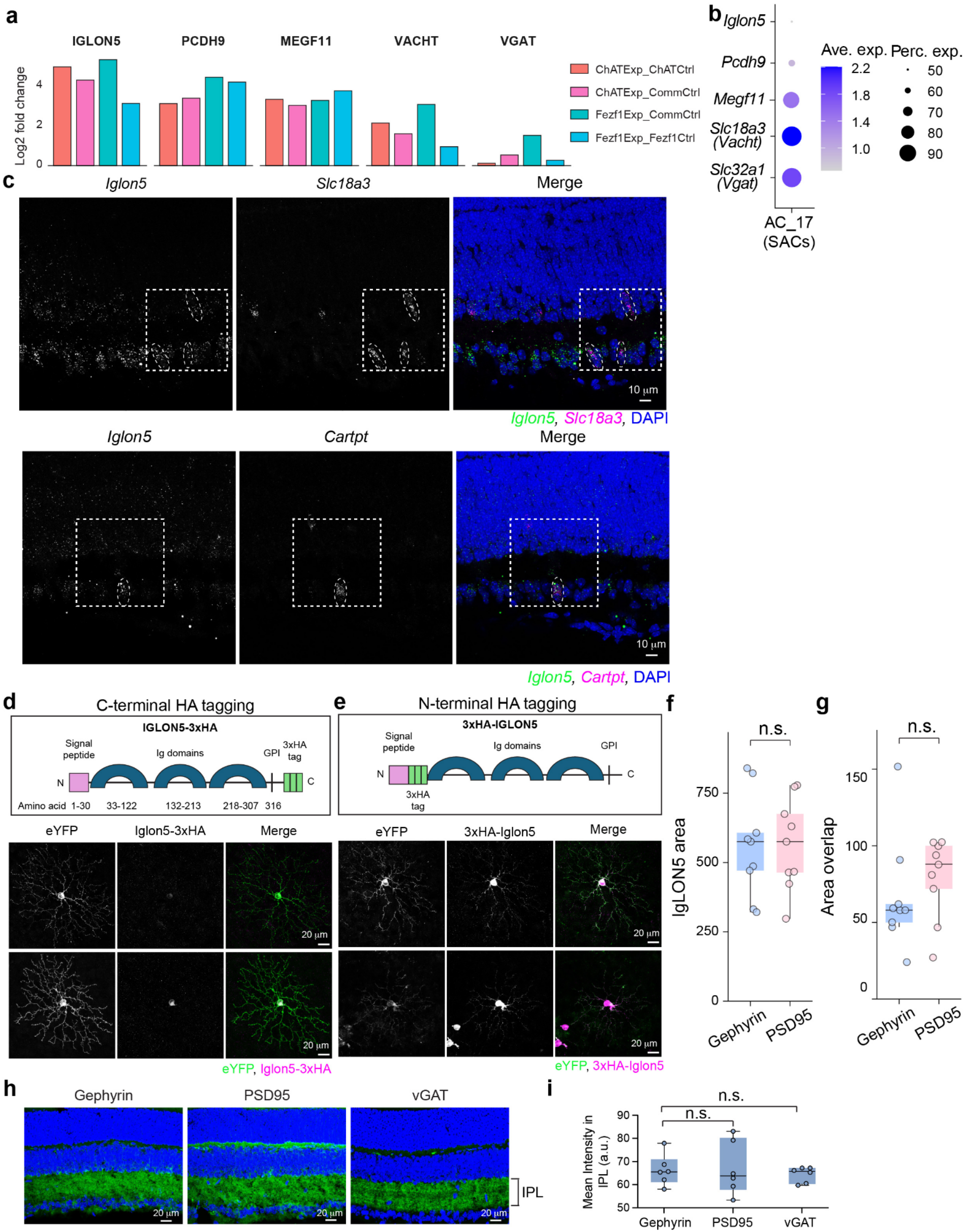
IgLON5 protein and transcript expression, tagging strategy, and colocalization with synaptic proteins. **a,** Bar plot showing log2(fold change) from the indicated comparisons (colors) for IgLON5, PCDH9, MEGF11, VACHT, and VGAT in the iPEEL datasets. **b,** Dot plot showing expression of *Iglon5*, *Pcdh9*, *Megf11*, *Slc18a3* (*Vacht*), and *Slc32a1* (*Vgat*) transcripts in SACs from the AC scRNA-seq dataset^56^. **c,** RNA *in situ* hybridization confirming expression of *Iglon5* (green) in ON and OFF SACs (*Slc18a3*, magenta, top) and ooDSGCs (*Cartpt*, magenta, bottom). The regions outlined with dashed boxes are shown in **Fig. 3f**. Scale bar, 10 μm. **d, e,** Comparison of IgLON5 tagging with a 3x-HA tag at the C-terminus (**d**) or N-terminus (**e**). Placement of the 3x-HA tag at the C terminus, after the GPI anchor site (c, top), abolished the HA tag signal at the cell surface of biolistically labeled SACs (c, bottom). By contrast, placement of the 3x-HA tag between the signal peptide and the first Ig domain (d, top) preserved visualization of IgLON5 surface expression at biolistically labeled SACs (d, bottom). **f, g,** Quantification of IgLON5 colocalization with Gephyrin or PSD95 in Fig. 3 h to i. Total IgLON5 puncta area did not differ significantly between Gephyrin and PSD95 conditions (**e**). The total area of puncta colocalized between IgLON5 and Gephyrin was similar to that colocalized between IgLON5 and PSD95 (**f**). Mann-Whitney *U* test; n.s., *P* > 0.05. **h,** Representative images of anti-Gephyrin, anti-PSD95, and anti-vGAT staining in WT retinas. IPL, inner plexiform layer. Scale bar, 20 μm. **i,** Quantification of mean fluorescence intensity for Gephyrin, PSD-95, and vGAT immunostaining in the IPL. Intensities were comparable across the three markers, indicating that the greater IgLON5–Gephyrin PLA signal in Fig. 3k-m is not attributable to higher Gephyrin abundance in the IPL. One-way ANOVA with Tukey’s multiple-comparisons test; n.s., *P* > 0.05. a.u., arbitrary units.

**Extended Data Fig. 10:**
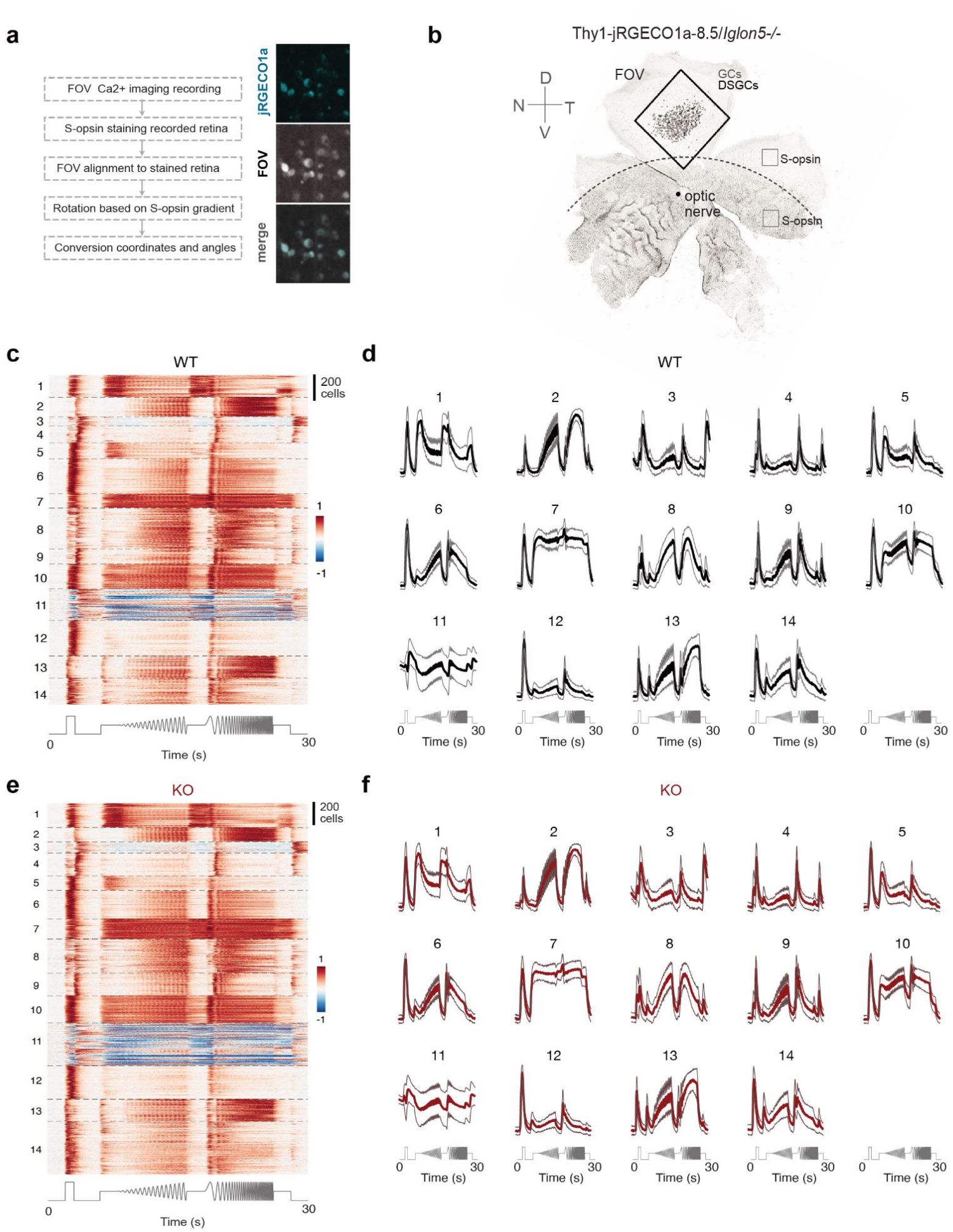
Retina alignment and chirp responses. **a,** Schematic of the pipeline used to align DSGC preferred directions (PDs) to the global retinal nasal-temporal (N-T) and dorsal-ventral (D-V) axes. **b,** Example *Iglon5-/-* (KO) retina oriented according to the dorsoventral S-opsin gradient (immunostaining), with an example aligned FOV (large black box). Within the FOV, RGCs are shown in gray and DSGCs in black. Small gray boxes highlight the absence of S-opsin staining in the dorsal retina compared to the ventral retina. **c, e,** Heat maps of Ca^2+^ responses to the chirp stimulus (bottom), sorted by cluster ids, as determined by GMM, in WT (**c;** N = 2,298 cells from 7 retinas) and KO (**e;** N = 3,443 cells from 11 retinas) retinas. **d, f,** Representative Ca^2+^ responses to the chirp stimulus from individual functional types in WT (**d**) and KO (**f**) retinas. Black, mean; gray, SD.

**Extended Data Fig. 11:**
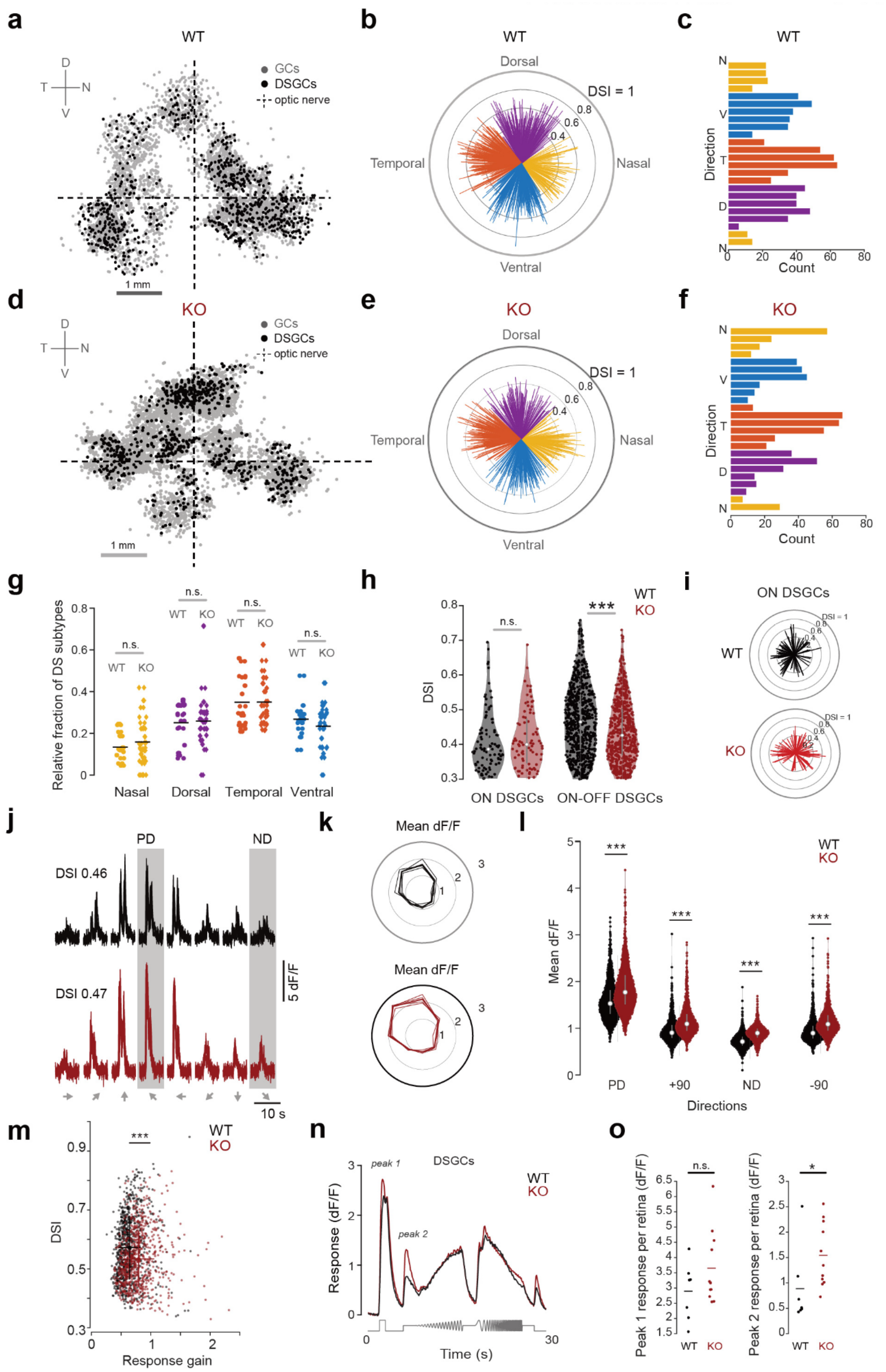
Global alignment and response properties of DSGCs in WT and *Iglon5^-/-^* retinas. **a, d,** Spatial distributions of imaged RGCs (gray) and DSGCs (black) mapped onto N-T and D-V retinal coordinates in WT (**a**) and KO (**d**) retinas. **b, e,** Polar plots of DS preference among imaged DSGCs, with one line per cell, in WT (**b;** N = 794 from 7 retinas) and KO (**e;** N = 714 from 11 retinas) retinas. The four cardinal directions are color-coded; line length indicates DSI. **c, f,** Histograms of DSGC counts by PD (color-coded) in WT (**c**) and KO (**f**) retinas. **g,** Fraction of DSGCs in each PD subtype, normalized to the total number of DSGCs per FOV, showing similar sampling between genotypes. Mann–Whitney *U* test; n.s., *P* > 0.05. **h,** DSI distributions for ON and ON-OFF DSGCs in WT and KO retinas. Mann–Whitney *U* test; \*\*\**P* < 0.001 for ON-OFF DSGCs; n.s., *P* > 0.05 for ON DSGCs. **i,** Polar plots of PDs for ON DSGCs in WT and KO retinas. Line length indicates DSI. **j,** Example ΔF/F responses to moving-bar stimuli from WT (DSI = 0.46) and *Iglon5*^-/-^ (DSI = 0.47) example ON-OFF DSGCs. **k,** Polar plots of mean responses across stimulus directions for the cells in (**j**). **l,** Violin plots of the mean ΔF/F responses of DSGCs across motion directions [preferred direction (PD), ±90°, null direction (ND)] from WT (n = 794, black) and KO (n = 740, red) retinas Each point represents the time-averaged ΔF/F response of a single cell for the indicated direction. White dots and vertical lines indicate mean values ± SD. Mann–Whitney *U* test, Bonferroni correction; *** *P* < 0.001. **m,** Scatter plot of DSI versus mean response for individual cells in WT(black) and KO (red) retinas. Large circles and lines indicate mean ± SD. Linear mixed-effects model; *** *P* < 0.001. **n,** Average ΔF/F responses of DSGCs to the chirp stimulus (WT: N = 794; KO: N = 740). **o,** Quantification of peak response amplitudes to luminance steps in WT (black) and KO (red) retinas. Horizontal bars indicate mean. Mann–Whitney *U* test: peak 1, *P* = 0.425; peak 2, *P* = 0.0268; * *P* < 0.05.

**Extended Data Fig. 12:**
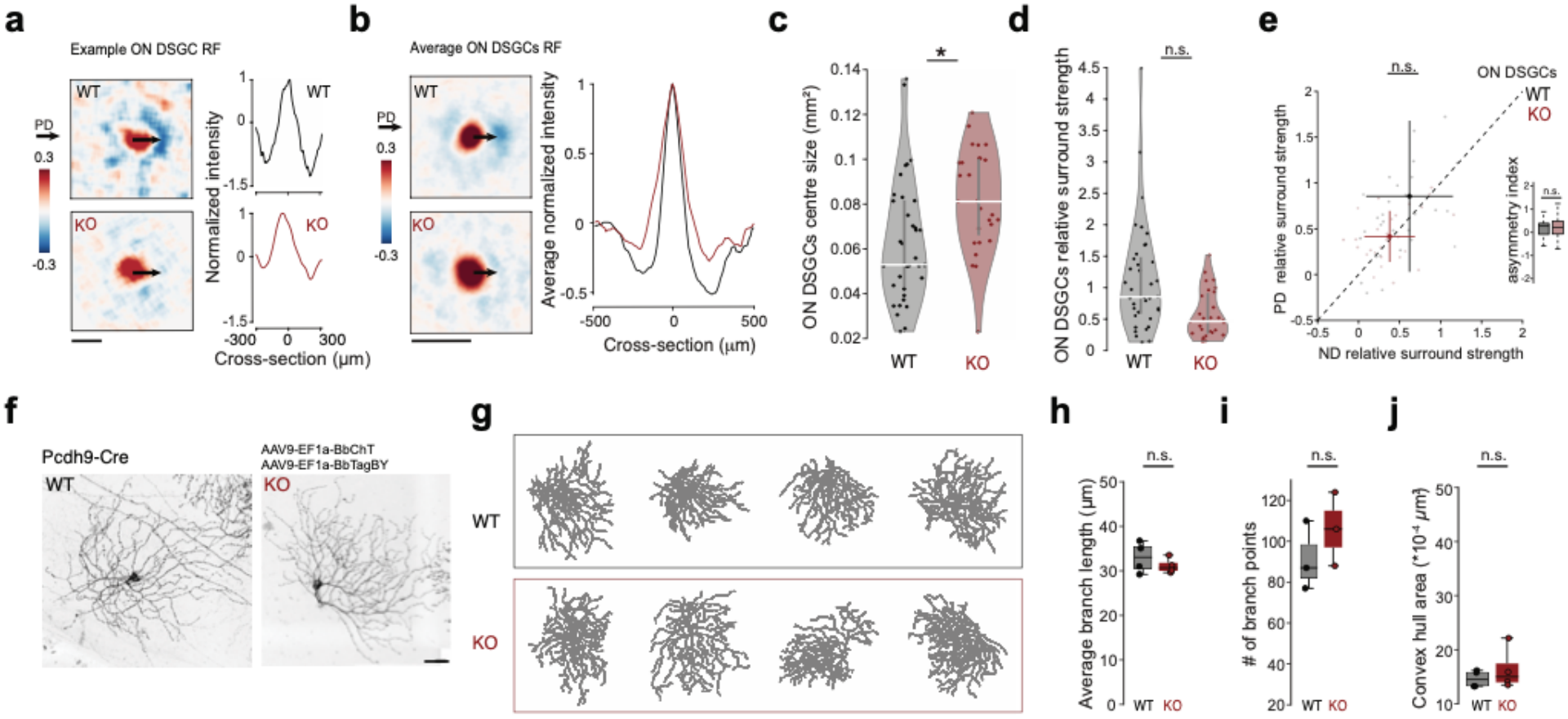
Receptive field properties and dendritic morphology of ON DSGCs in WT and *Iglon5^-/-^* retinas. **a,** Left, example spatial RFs, aligned to preferred direction (PD; arrow), for ON DSGCs in WT (top) and KO (bottom) retinas. Right, corresponding RF spatial profiles along the x axis. **b,** Average spatial RFs (left) and normalized x-axis profiles (right), aligned to PD for and ON DSGCs in WT (black) and KO (red) retinas. **c,** Violin plots of RF center size for ON DSGCs in WT (black) and KO (red) retinas. White line and vertical lines mean ± SD. Linear mixed-effects model (LME), *P* = 0.0234; * *P* < 0.05. **d,** Violin plots of relative surround-strength normalized to center strength for ON DSGCs. White line and vertical lines mean ± SD. LME; *P* =0.099; n.s., *P* > 0.05. **e,** Scatter plot of relative surround strength at the PD versus that at the ND for individual ON DSGCs in WT (black) and KO (red) retinas. Large circles and lines indicate mean ± S.D. Linear mixed-effects model (LME), n.s., *P* > 0.05. Insets, box plots showing the asymmetry index of relative surround strength for WT and KO, defined as (PD − ND)/(PD + ND), where PD and ND denote relative surround strength in the preferred and null directions. Mann–Whitney *U* test, n.s, *P* > 0.05. **f,** Example morphology of ON DSGCs sparsely labeled in Pcdh9-Cre (WT) and Pcdh9-Cre*; Iglon5^-/-^* (KO) retinas. Scale bar, 20 μm **g,** Representative reconstructions of individual ON DSGCs in WT (N = 4 cells from 3 retinas) and KO (N = 4 cells from 3 retinas) retinas. **h-j,** Quantification of average branch length (**h**), number of branch points (**i**), and convex hull area (**j**) of reconstructed ON DSGCs in WT and KO retinas. Mann–Whitney U test; n.s., *P* > 0.05.

**Extended Data Fig. 13:**
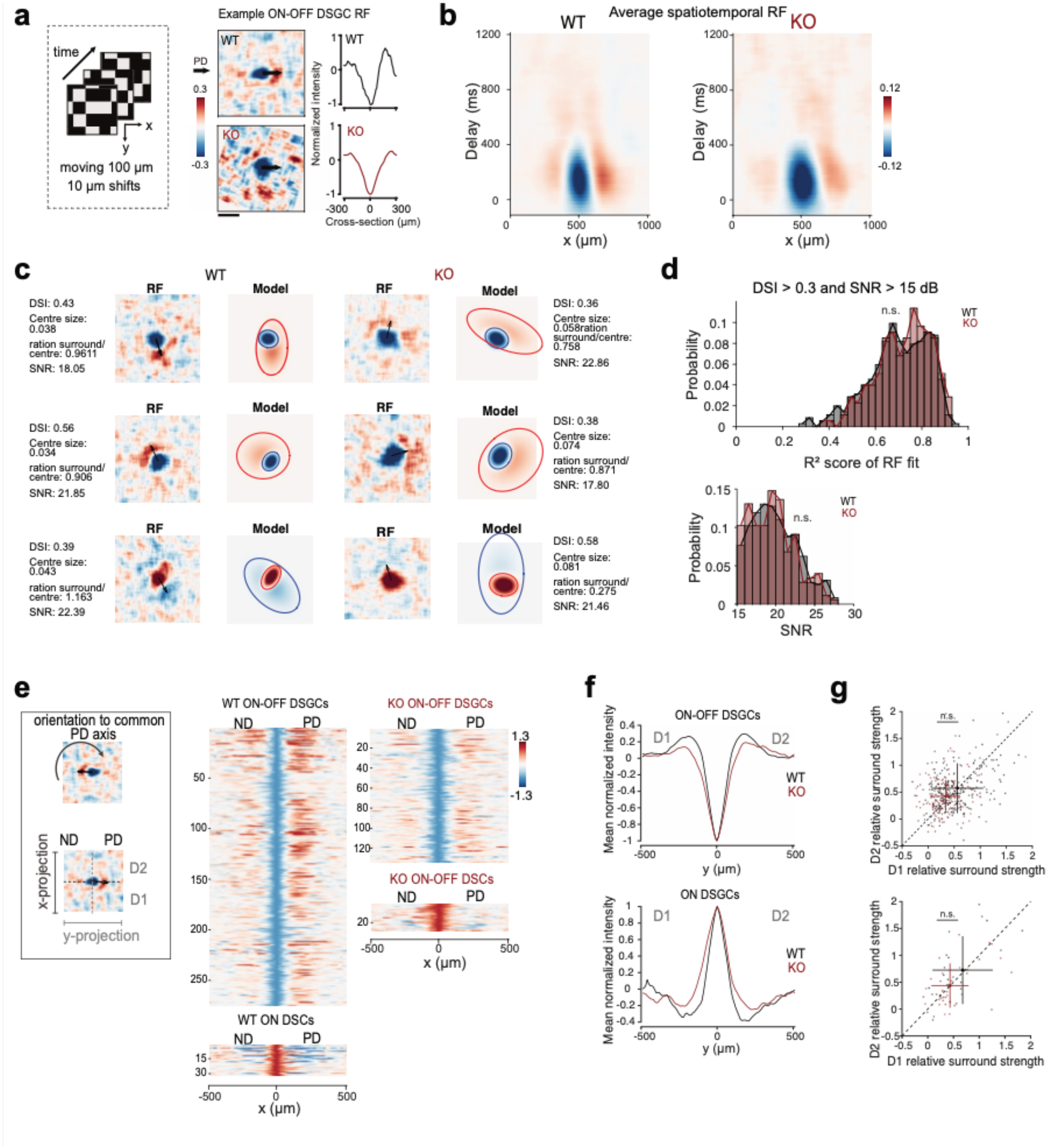
Spatiotemporal receptive field analysis and quantification of surround structure in DSGCs. **a,** Left, example spatial RFs, aligned to preferred direction (PD; arrow), for ON-OFF DSGC in WT (top) and KO (bottom) retinas. Right, corresponding RF spatial profiles along the x axis. **b,** Average spatiotemporal RFs for WT and KO DSGCs, illustrating center and surround components over time. **c,** Spatial RF snapshots at peak center response for ON-OFF DSGCs (top and middle) and ON DSGCs (bottom), with corresponding difference-of-Gaussians fits (Model). Ellipses indicate 2 SD of the center and surround components. **d,** Quality of RF fits, quantified by R² and signal-to-noise ratio (SNR), for DSGCs included in the analysis (DSI > 0.3, SNR > 15 dB; WT: N = 353; KO: N = 176; KS test; n.s., *P* > 0.05). **e,** Left, schematic of RF projection along the preferred-null (PD-ND) axis (x axis) and orthogonal axis (y axis). Right, projections of individual RFs along the PD-ND axis for ON-OFF and ON DSGCs (WT, left; KO, right). **f,** Mean RF projections along the axis orthogonal to PD-ND (y axis), highlighting relative surround strength in ON-OFF (top) and ON DSGCs (bottom). **g,** Quantification of surround strength along the orthogonal axis for ON-OFF (top) and ON (bottom) DSGCs.

**Extended Data Fig. 14:**
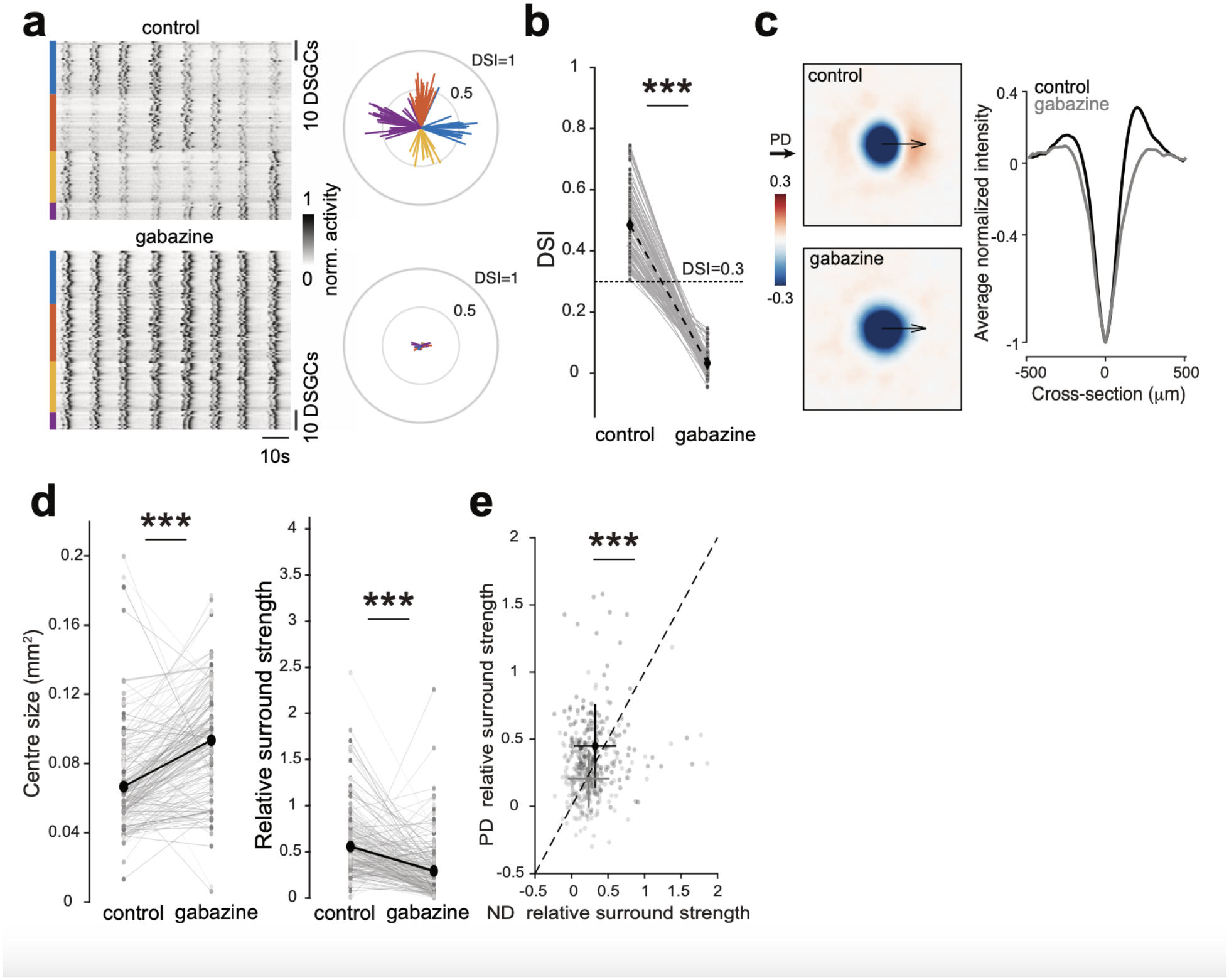
Gabazine disrupts direction-selective tuning, weakens inhibitory surround responses, and enlarges spatial receptive fields of DSGCs. **a,** Left, representative calcium responses of DSGCs before (top) and after (bottom) bath application of gabazine (15 μM). DSGCs were identified under control conditions (DSI > 0.3, *P* < 0.05; n = 94 cells). Right, corresponding polar plots showing preferred directions of DSGCs, color-coded by four cardinal direction clusters identified using k-means clustering. **b,** Direction selectivity index (DSI) of the same DSGCs before and after gabazine application. Dashed horizontal line indicates the threshold for direction selectivity (n = 94 cells; Wilcoxon signed-rank test, *** *P* < 0.001). **c,** Average spatial RFs (left) and normalized x-axis profiles (right), aligned to preferred direction (PD), for DSGCs before (black) and after (grey) gabazine application (n = 210 cells, 4 retinas). **d,** Quantification of RF center size (left) and relative surround strength (right) before and after gabazine application (n = 210 DSGCs; Wilcoxon signed-rank test, *** *P* < 0.001). **e,** Scatter plot of relative surround strength in the preferred direction (PD) versus the null direction (ND) for individual DSGCs before and after gabazine application (n = 210 cells). Circles and lines indicate mean ± SD. Wilcoxon signed-rank test, *** *P* < 0.001.

**Extended Data Fig. 15:**
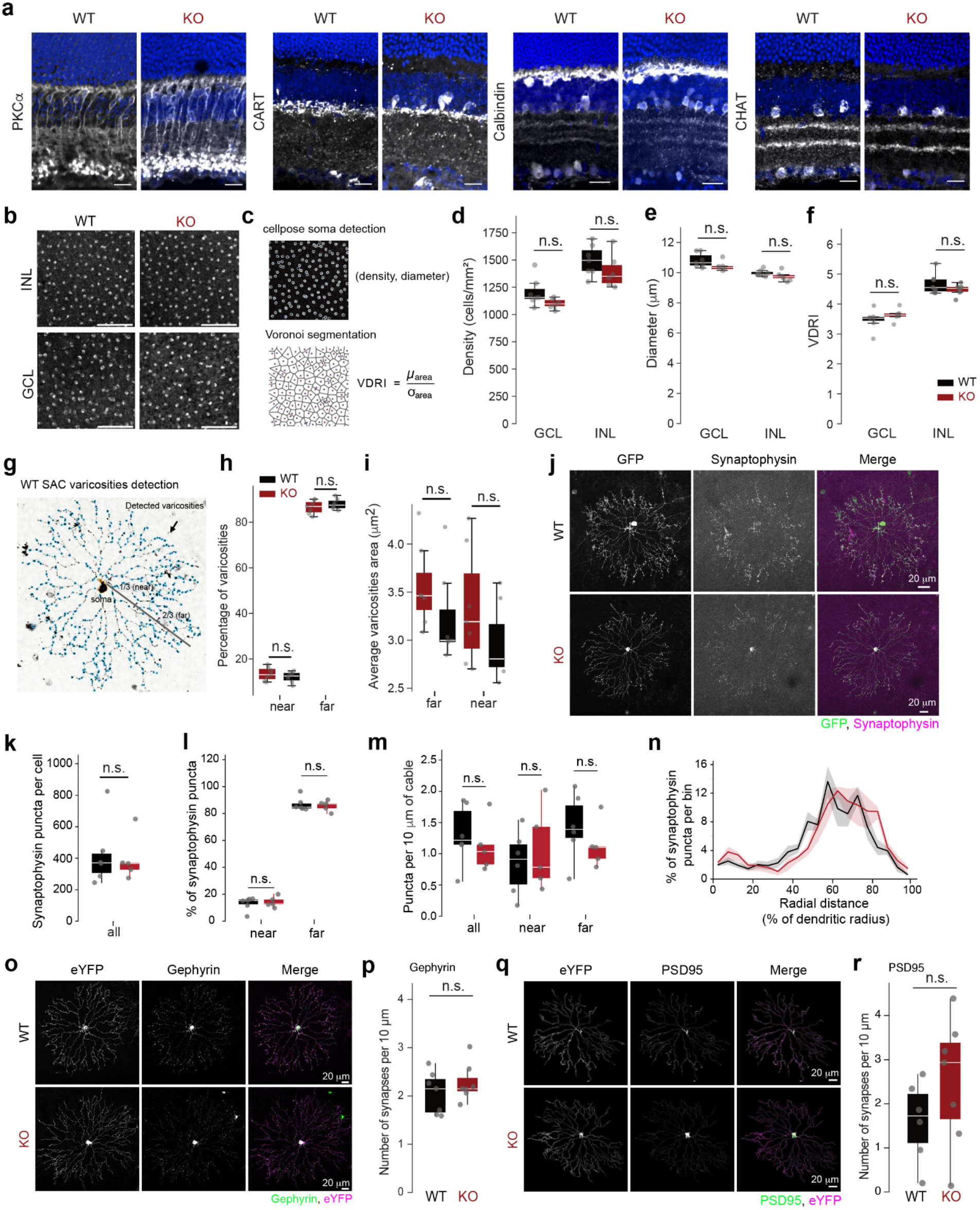
Morphological and synaptic comparisons between wild-type and *Iglon5^-/-^* retinas. **a,** Representative images of anti-PKCα, anti-Cartpt, anti-Calbindin, and anti-CHAT staining in wildtype (WT) and *Iglon5^-/-^* (KO) retinas. Scale bar, 20 μm. **b,** Whole-mount images of ChAT-positive SACs localized in the INL (top) or GCL (bottom) from WT (left) and KO (right) retinas. Scale bar, 100 μm. **c,** Example analysis of SAC mosaic organization using Voronoi tessellation. **d-f,** Quantification of SAC density (**d**), somatic diameter (**e**), and Voronoi regularity index (**f**) in WT (N = 7) and KO (N = 6) retinas. **g,** Detection of SAC varicosities (presynaptic release sites)^124^ along proximal (near, 1/3) and distal (far, outer 2/3) dendritic segments. Blue, indicates example detected varicosities, orange outlined soma. **h, i,** Quantification of varicosity fraction (**h**) and average varicosity area (**i**) in WT and KO retinas. **j,** Representative images of SACs labeled by AAV1-FLEx-mGFP-2A-Synaptophysin-mRuby, showing membrane-bound GFP (green) and synaptophysin-mRuby (magenta) in WT (top) and KO (bottom). Scale bar, 20 μm. **k,** Comparison of synaptophysin puncta density between WT and KO SACs (N=11 cells across 9 retinas) **l, m,** Quantification of synaptophysin puncta fraction (**l**) and density (**m**) in the near and far zones of SAC dendrites in WT and KO retinas (N=11 cells across 9 retinas) **n,** Radial distribution of synaptophysin puncta. Radial distance from the soma was normalized to each cell’s dendritic radius and divided into 5% bins. The puncta in each bin are shown as a percentage of that cell’s total puncta. Lines and shading, mean ± SEM across cells (N=11 cells across 9 retinas) **o,** Representative images of WT (top) and KO (bottom) SACs biolistically labeled with eYFP (magenta) and Gephyrin-mCherry (green). Scale bar, 20 μm. **p,** Comparison of Gephyrin puncta density between WT and KO SACs (N=7 cells across 3 retinas). **q,** Representative images of WT (top) and KO (bottom) SACs biolistically labeled with eYFP (magenta) and PSD95-mCherry (green). Scale bar, 20 μm. **r,** Comparison of PSD95 puncta density between WT and KO SACs (n=13 cells across 3 retinas). Mann-Whitney *U* test; n.s., *P* > 0.05.

**Extended Data Table 1:** Dendrite-to-Soma Surface Ratios of Selected Cell Types.

| **Cre Line** | **Cell Type Labeled** | **Soma Diameter** | **Dendritic Arbor Size** | **Surface Area Ratio (Dendrite to Soma)** | **Reference** |
|---|---|---|---|---|---|
| ChAT-Cre | SAC | 9 - 12 mm | 150 - 300 mm | ~30:1 | *Bloomfield (1992),*<br>*Soto et al. (2019)* |
| vGlut3-Cre | vGlut3-AC | 8 - 10 mm | 50 - 80 mm | ~20:1 | *Haverkamp & Wässle (2004)* |
| JamB-Cre | JamB RGC | 12 - 15 mm | 150 X 50 mm | ~12:1 | *Kim et al. (2008)* |

**Extended Data Table 2:** Published scRNA-seq Datasets Analyzed.

| **Cell Type** | **Age** | **Analysis** | **Reference** |
|---|---|---|---|
| Bipolar cell | P16 | Clustering performance with IPL-CSPs, module genes, hdWGCNA | *Shekhar et al. (2016)* |
| Retinal ganglion cell | P5 | Clustering performance with IPL-CSPs, module genes, hdWGCNA | *Shekhar et al. (2022)* |
| Retinal ganglion cell | P45 | Transcriptomic mapping to P5 (RGC atlas used as cell type reference) | *Tran et al. (2019)* |
| Amacrine cell | P60 | Clustering performance with IPL-CSPs, module genes | *Yan et al. (2020)* |

## Supplementary Information

Supplementary Table 1: Cell Types Targeted with Each Cre Line

Supplementary Table 2: 1,172 IPL-CSPs

Supplementary Table 3: 248 CBC Module Genes

Supplementary Table 4: 351 RGC Module Genes

Supplementary Table 5: Top 100 CBC and Top 150 RGC Module Genes

Supplementary Table 6: DS Circuit Interaction Network

Supplementary Table 7: Imputed Quant Data

Supplementary Table 8: Fold-Change Comparison

